# Inferring multi-target neuronal projection patterns from spatial transcriptomics with CoProjNet

**DOI:** 10.64898/2026.12.20.775671

**Authors:** Shuqi Chen, Yi He, Jianxin Wang

## Abstract

Individual neurons often innervate multiple distant brain regions, yet their joint projection patterns remain difficult to resolve from spatial molecular profiles. Existing prediction approaches primarily focus on individual targets without explicitly exploiting shared relationships among them. Here, we introduce CoProjNet, which integrates population-level co-projection relationships with the molecular and anatomical identity of individual neurons. Across 124,829 cells from 36 prefrontal cortex sections of one mouse, CoProjNet improved prediction for all 15 targets and 103 of 105 target pairs over a matched SPIDER-Seq baseline, with greater gains for complex projection patterns. CoProjNet distinguished neurons with shared projection targets but distinct additional connections within the same anatomical subregions. Integrating complementary single-cell and spatial projection measurements further prioritized infralimbic neurons for unmeasured lateral entorhinal projections, a regional connection supported by independent anatomical evidence. CoProjNet extends spatially resolved neuronal connectivity inference beyond directly measured cells and projection targets.

**Teaser:** CoProjNet infers multi-target neuronal projection patterns beyond the coverage of spatial tracing.

## Introduction

Long-range axonal projections connect distant brain regions and underpin neural circuit organization (*1*, *2*). In the prefrontal cortex (PFC), individual neurons can innervate multiple downstream regions through axonal collaterals, forming diverse multi-target projection patterns (*3*). PFC projections to the basolateral amygdala and nucleus accumbens can exert dissociable effects on anxiety- and depression-related behaviors in mice (*4*). Although neuronal tracing and barcode-based mapping enable single-neuron projection profiling, obtaining such measurements across large neuronal populations remains experimentally demanding (*5–8*). In contrast, gene expression and anatomical position can be measured without directly tracing individual axons. Technologies including BARseq and BARseq2 linked spatially resolved projection mapping with gene expression profiling, and SPIDER-Seq combined transcriptomic, anatomical and projection measurements in the mouse PFC (*9–11*). SPIDER-Seq applied XGBoost to these paired data to predict projection classes, individual targets and selected motifs, and extended these predictions to MERFISH datasets (*11*). These advances provide a foundation for computationally inferring neuronal projections from molecular and spatial information.

Beyond enabling computational prediction, these measurements have revealed structured relationships among neuronal projection targets. In the mouse PFC, certain combinations of downstream targets occur more or less frequently than expected by chance, indicating nonrandom co-projection patterns (*3*, *11*). Moreover, neurons with distinct projection motifs differ in their gene expression and anatomical distributions (*3*, *12*, *13*). These observations suggest that neuronal projection patterns reflect two complementary levels of information: population-level relationships among projection targets and cell-specific molecular and spatial characteristics.

Despite these biological insights, existing prediction approaches have primarily focused on learning mappings from neuronal features to individual targets, projection classes or predefined motifs (*8*, *11*, *14*). For example, the XGBoost models used in SPIDER-Seq capture nonlinear associations between cellular features and projection outcomes but do not explicitly incorporate co-projection relationships into shared target representations. Predicting predefined motifs as separate outcomes also does not directly establish a relational representation that can be reused across individual target predictions. A key remaining challenge is to exploit shared relationships among projection targets while accounting for the molecular and anatomical context of individual neurons.

To address this challenge, we present CoProjNet, a co-projection-aware framework for predicting neuronal projection patterns from gene expression and anatomical position. CoProjNet constructs a graph from training-derived co-projection relationships to learn shared target representations, which are adapted to individual neurons through cell-conditioned queries incorporating spatial context and expression-guided modulation. These queries guide cross-attention over molecular and spatial features to generate target-specific predictions. To extend inference beyond the measured target panel, a reference-guided module combines projection labels from dissociated single-cell references with auxiliary supervision from spatially measured targets, enabling spatial prioritization of candidate projection neurons.

In five-fold section-held-out cross-validation across 36 PFC sections from a single mouse brain, CoProjNet achieved a macro-AUPRC of 46.81% and a macro-AUROC of 86.15%, compared with 44.76% and 84.82% for the matched-input SPIDER-Seq baseline. These improvements were consistent across all 15 projection targets and 35 of 36 held-out sections. Ablation analyses highlighted complementary gains from molecular – spatial integration and cell-conditioned target queries. CoProjNet further distinguished neurons with different projection identities within matched anatomical subregions and supported cross-platform regional mapping in independent MERFISH data. Beyond individual target prediction, CoProjNet recovered spatially organized multi-target projection patterns, including complex projection combinations and differences among neurons within the same anatomical regions. Extending beyond the measured panel, we combined dissociated single-cell references with spatial auxiliary supervision. At a fixed budget of 100 candidates per section, this approach recovered 34 and 40 additional experimentally detected neurons for two withheld targets, the ipsilateral basolateral amygdala (BLA-I) and nucleus accumbens (ACB-I), respectively, relative to a reference-only neural model. Applied to the spatially unmeasured ipsilateral lateral entorhinal area (ENTl-I), this framework prioritized candidate populations in the infralimbic area (ILA), where independent single-neuron reconstructions and tracing supported ILA-to-ENTl connectivity. Together, these findings establish CoProjNet as a unified framework for spatially resolved neuronal projection inference and candidate source prioritization.

## Results

### Overview of CoProjNet

Spatial transcriptomics captures the molecular profiles and anatomical positions of individual neurons, but not the distant brain regions reached by their axons. Because neurons within the same anatomical region can still project to different targets, accurate inference requires both population-level co-projection structure and cell-specific molecular and spatial cues. We developed CoProjNet to integrate these two levels of information into target-specific predictions (Fig. 1).

**Figure 1.**
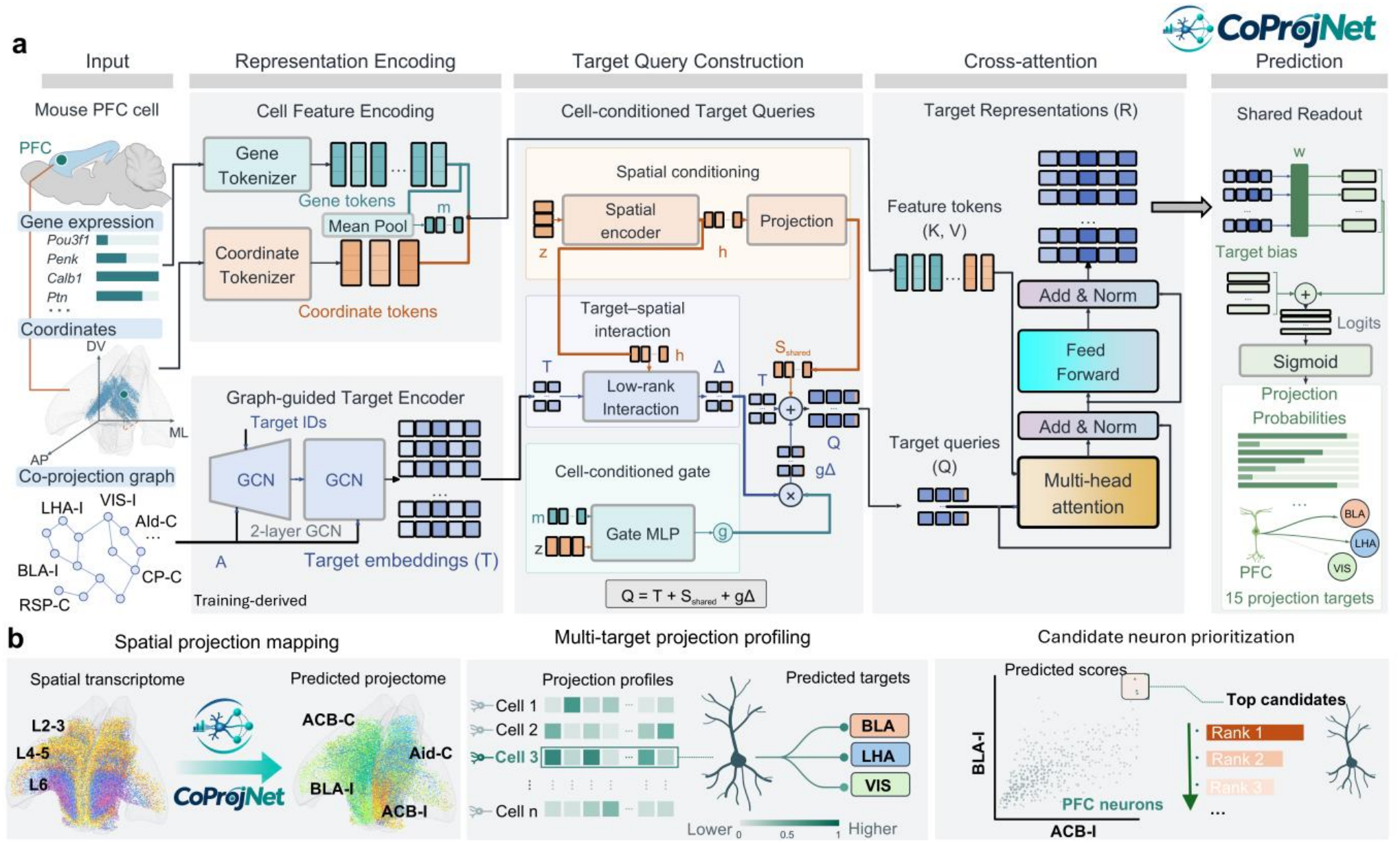
Overview of the CoProjNet framework. **a,** CoProjNet encodes neuronal gene expression and spatial coordinates into feature tokens, while a graph convolutional network learns shared target representations from training-derived co-projection relationships. Spatial conditioning and expression-guided interactions generate cell-conditioned target queries, which integrate molecular and spatial information through cross-attention to predict projections to 15 downstream targets. **b,** CoProjNet predictions support three downstream applications: spatial projection mapping within the three-dimensional prefrontal cortex (PFC), multi-target projection profiling of individual neurons and candidate neuron prioritization for selected target combinations. Illustrated neuron-to-target connections indicate predicted projection preferences rather than reconstructed axonal trajectories. AP, anteroposterior; DV, dorsoventral; ML, mediolateral.

CoProjNet uses gene expression and anatomical coordinates to predict the projection targets of individual neurons (Fig. 1a). Gene expression and spatial coordinates are encoded into feature-specific tokens, and co-projection relationships derived from training labels are used to learn shared target representations. Rather than using identical target queries for every neuron, CoProjNet adjusts these representations through spatial conditioning and expression-guided target–spatial interactions. The resulting cell-conditioned queries attend to molecular and spatial features to produce target-specific projection scores. In the primary prediction setting, the model uses 32 genes and three anatomical coordinates to predict projections to 15 downstream targets.

The predicted projection scores can be mapped back to tissue coordinates to visualize projection populations, examine multi-target preferences and prioritize neurons for further investigation (Fig. 1b). Some projection targets are profiled in dissociated single-cell datasets but absent from the spatial assay. For these targets, CoProjNet couples an RNA-only prediction pathway, supervised by dissociated projection references, with auxiliary supervision from measured spatial targets. Both pathways share a molecular representation, allowing projection information from complementary datasets to guide the spatial prioritization of candidate neurons beyond the measured panel.

### CoProjNet improves multi-target neuronal projection prediction

To evaluate the predictive performance of CoProjNet, we analyzed 124,829 cells from 36 mouse PFC sections, with projection labels covering 15 target regions (Supplementary Table 1) (*11*). We benchmarked CoProjNet against a SPIDER-Seq-based XGBoost baseline using matched gene expression and spatial coordinates under five-fold section-held-out cross-validation with three training seeds (Fig. 2a). CoProjNet achieved a higher macro-AUPRC than SPIDER-Seq (46.81% versus 44.76%), an improvement of 2.05 percentage points (pp), alongside gains in macro-AUROC (86.15% versus 84.82%) and micro-AUPRC (58.97% versus 56.75%; Fig. 2b; Supplementary Table 2). The macro-AUPRC improvement was consistent across all five held-out folds, ranging from 1.49 to 2.52 pp, and remained positive in all 15 fold–seed combinations (Fig. 2g; Supplementary Table 3).

**Figure 2.**
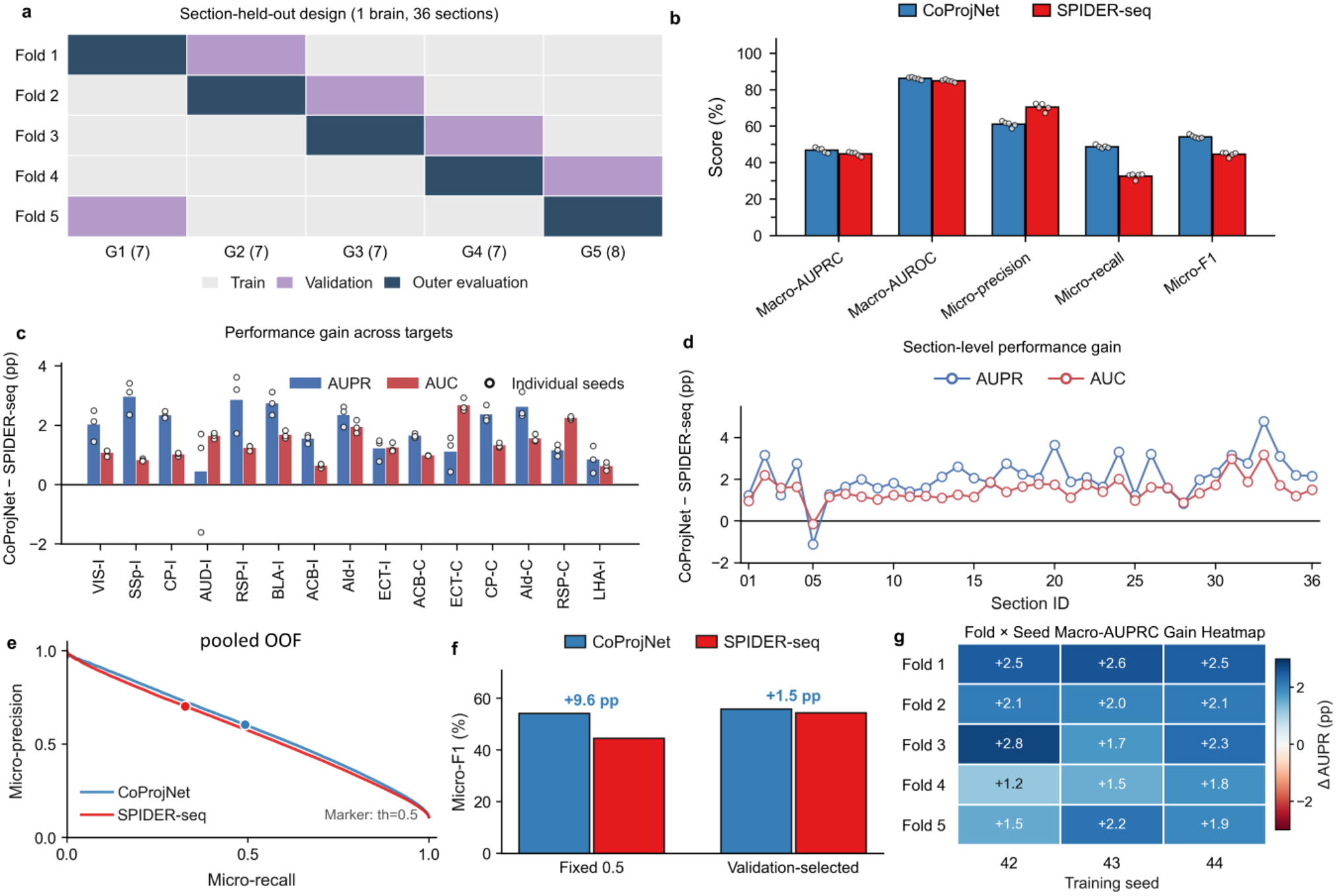
CoProjNet improves multi-target neuronal projection prediction across held-out PFC sections. **a,** Section-held-out five-fold cross-validation design using 36 sections from a single mouse brain. Colors indicate training, validation and held-out evaluation sections in each fold. **b,** Overall prediction performance of CoProjNet and the SPIDER-Seq-based XGBoost baseline, evaluated using macro-AUPRC, macro-AUROC, micro-precision, micro-recall and micro-F1. Bars show five-fold mean performance, with overlaid points representing individual folds. **c,** Target-wise performance gains across 15 projection targets, measured by differences in AUPRC and AUROC (CoProjNet minus SPIDER-Seq). Bars indicate mean gains across three training seeds, and circles represent individual seeds. **d,** Section-wise differences in AUPRC and AUROC across all 36 sections, averaged over three seeds and ordered along the anteroposterior axis. **e,** Pooled out-of-fold (OOF) micro-precision–recall curves for CoProjNet and SPIDER-Seq. Markers indicate predictions at a fixed threshold of 0.5. **f,** Comparison of Micro-F1 under a fixed threshold of 0.5 and model-specific thresholds selected on validation data. **g,** Heat map of paired macro-AUPRC gains across five folds and three training seeds. Positive values indicate higher performance of CoProjNet. All reported results are based on section-level cross-validation within a single mouse brain.

The improvement extended across projection targets with markedly different positive-label prevalences (1.94–23.31%). CoProjNet achieved higher pooled out-of-fold AUPRC and AUROC for all 15 targets when averaged across training seeds (Fig. 2c; Supplementary Table 4). AUPRC gains were particularly pronounced for SSp-I (+2.96 pp), RSP-I (+2.85) and BLA-I (+2.74), while the less prevalent AUD-I target showed a smaller improvement (+0.45). Target-specific precision–recall curves further illustrate the variation in predictive performance across projection regions (Supplementary Fig. 1). These broadly distributed gains highlight the advantage of joint multi-target modeling combined with cell-specific molecular and spatial representations, enabling shared structure across targets while preserving target-specific discrimination.

A similar pattern emerged across individual PFC sections. CoProjNet achieved higher macro-AUPRC and macro-AUROC in 35 of the 36 held-out sections after averaging across training seeds (Fig. 2d; Supplementary Table 5). The largest macro-AUPRC gains were observed in IT_slice_33 (+4.79 pp), IT_slice_20 (+3.65) and IT_slice_24 (+3.31), with improvements distributed across the sampled anteroposterior extent. Together, the target-wise and section-wise analyses show that predictive gains generalized across projection labels and along the sampled anteroposterior axis.

Beyond ranking performance, we assessed how these improvements translated into binary projection-target detection. At a fixed probability threshold of 0.5, CoProjNet achieved higher micro-recall (48.76% versus 32.64%) and micro-F1 (54.16% versus 44.57%), corresponding to gains of 16.12 and 9.59 pp, respectively (Fig. 2b,e,f; Supplementary Table 2). This increase in sensitivity was accompanied by lower micro-precision (61.06% versus 70.39%), a trade-off also observed across individual projection targets (Supplementary Fig. 2c; Supplementary Table 4). Because asymmetric loss shifts predicted score scales relative to standard log-loss classifiers, we additionally compared models using thresholds independently selected to maximize validation micro-F1. Selected thresholds ranged from 0.41 to 0.46 for CoProjNet and from 0.24 to 0.28 for SPIDER-Seq. CoProjNet maintained higher micro-F1 (55.88% versus 54.39%, a paired gain of 1.50 pp; Fig. 2f; Supplementary Fig. 2a,b; Supplementary Table 6). These results support improved ranking and binary detection under a common validation-based threshold-selection procedure.

### Multimodal integration and cell-conditioned queries improve projection prediction

Neuronal projection patterns in the PFC exhibit a pronounced spatial organization, suggesting that anatomical location carries information about long-range connectivity (*3*, *14*). Consistent with this organization, spatial coordinates alone achieved a macro-AUPRC comparable to that of gene expression alone (32.80% versus 32.53%). Combining both modalities further increased macro-AUPRC to 46.81%, representing improvements of 14.01 and 14.28 pp over the spatial-only and gene-only variants, respectively (Fig. 3a). Both gains were positive across all five folds and extended to all 15 projection targets (Supplementary Table 7 and Supplementary Table 8). The substantial improvement from their integration highlights how molecular identity and anatomical position provide complementary clues to neuronal projection patterns.

**Figure 3.**
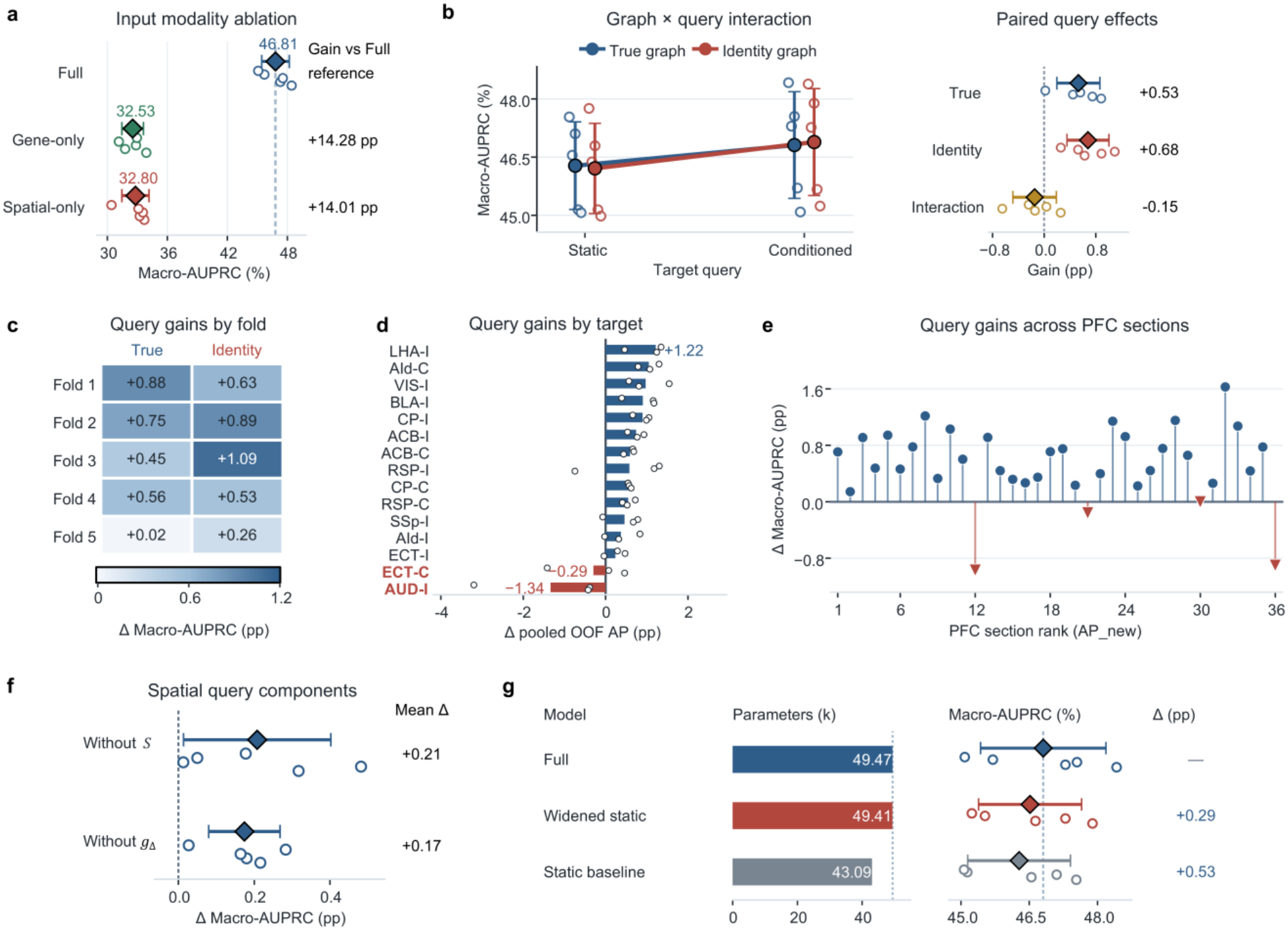
Molecular–spatial integration and cell-conditioned queries improve projection prediction. **a,** Prediction performance of the full model and its gene-only and spatial-only variants. **b,** Effects of cell-conditioned queries under true and identity graphs, including paired gains and their interaction. **c,** Heat map of fold-wise query-conditioning gains under both graph configurations. **d,** Target-wise differences in pooled out-of-fold (OOF) average precision across 15 projection targets. Bars show mean differences across three seeds, with individual seeds overlaid. **e,** Section-wise macro-AUPRC gains across 36 PFC sections ordered along the anteroposterior axis. **f,** Performance changes after removing the shared spatial shift or gated low-rank branch from the target query. **g,** Comparison of the full model with original and capacity-matched static-query variants, showing parameter counts and prediction performance. Points represent individual folds and summary markers indicate mean ± s.d., where applicable. Performance differences are expressed in percentage points. All evaluations use section-held-out cross-validation within a single mouse brain.

Beyond integrating these complementary inputs, we sought to capture how their relationship to projection targets varies across individual neurons. Neurons projecting to the same target can differ in both their molecular profiles and anatomical locations, motivating target representations that adapt to each neuron’s context rather than remaining fixed across cells. This design improved macro-AUPRC by 0.53 pp relative to static target queries, with positive gains across all five folds (Fig. 3b,c). The improvement persisted under an identity graph (+0.68 pp), indicating that the benefit of query conditioning did not depend on explicit cross-target graph propagation. Moreover, gains were observed for 13 of 15 projection targets and 32 of 36 PFC sections (Fig. 3d,e). These findings are consistent with the intended role of cell-conditioned queries: relating each potential projection target to the molecular and spatial characteristics of the neuron being evaluated.

To examine which aspects of this adaptation contributed to prediction, we separately removed the shared spatial shift and the gated low-rank branch, which provide common spatial context and target-dependent adjustments, respectively. Their removal reduced macro-AUPRC by 0.21 and 0.17 pp, with both effects consistently observed across five folds (Fig. 3f). Increasing the capacity of the static-query model narrowed but did not eliminate the performance gap, leaving the full model ahead by 0.29 pp (Fig. 3g). Meanwhile, an identity-graph control without inter-target edges (46.89%) and a parameter-matched pooled multilayer perceptron (MLP) retaining cell-conditioned queries without cross-attention (46.97%) achieved comparable performance to the full model (46.81%; Supplementary Fig. 3, Supplementary Fig. 4 and Supplementary Table 8). Rather than depending on a single graph-propagation or attention operator, these controlled comparisons clarify that CoProjNet’s reproducible predictive gain is driven primarily by joint multimodal integration and adaptive cell-conditioned target representations.

### CoProjNet resolves spatial projection patterns and local neuronal heterogeneity

We evaluated whether CoProjNet could recover the spatial distribution of neuronal projections in unseen tissue by holding out entire sections from the SPIDER-Seq dataset published by Sun et al. (*11*). The dataset comprised 124,829 cells from 36 coronal PFC sections from a single mouse brain (Fig. 4a). For projections to the ipsilateral caudoputamen (CP-I), high-scoring cells broadly followed the measured distribution in three dimensions and in individual sections along the anteroposterior axis, with a mean within-section AUROC of 0.888 (Fig. 4b,c and Supplementary Fig. 5). In one held-out section (IT_slice_11, labeled S11 in Fig. 4a), CoProjNet achieved an AUROC of 0.909, compared with 0.839 for the gene-only model and 0.838 for the coordinates-only model (Fig. 4d). Maps for all 15 targets in S11 and performance across sections are shown in Supplementary Fig. 6, Supplementary Fig. 7 and Supplementary Table 9. The maps also retained a known anatomical distinction. Sun et al. reported that PFC neurons projecting to CP-I tended to lie more dorsally than those projecting to ACB-I (*11*). This ordering is consistent with the broader topographic organization of prefrontal corticostriatal projections established by anatomical tracing in rats (*15*). CoProjNet recovered this ordering among its top-scoring cells in all 36 evaluable held-out sections (Supplementary Fig. 8 and Supplementary Table 10).

**Figure 4.**
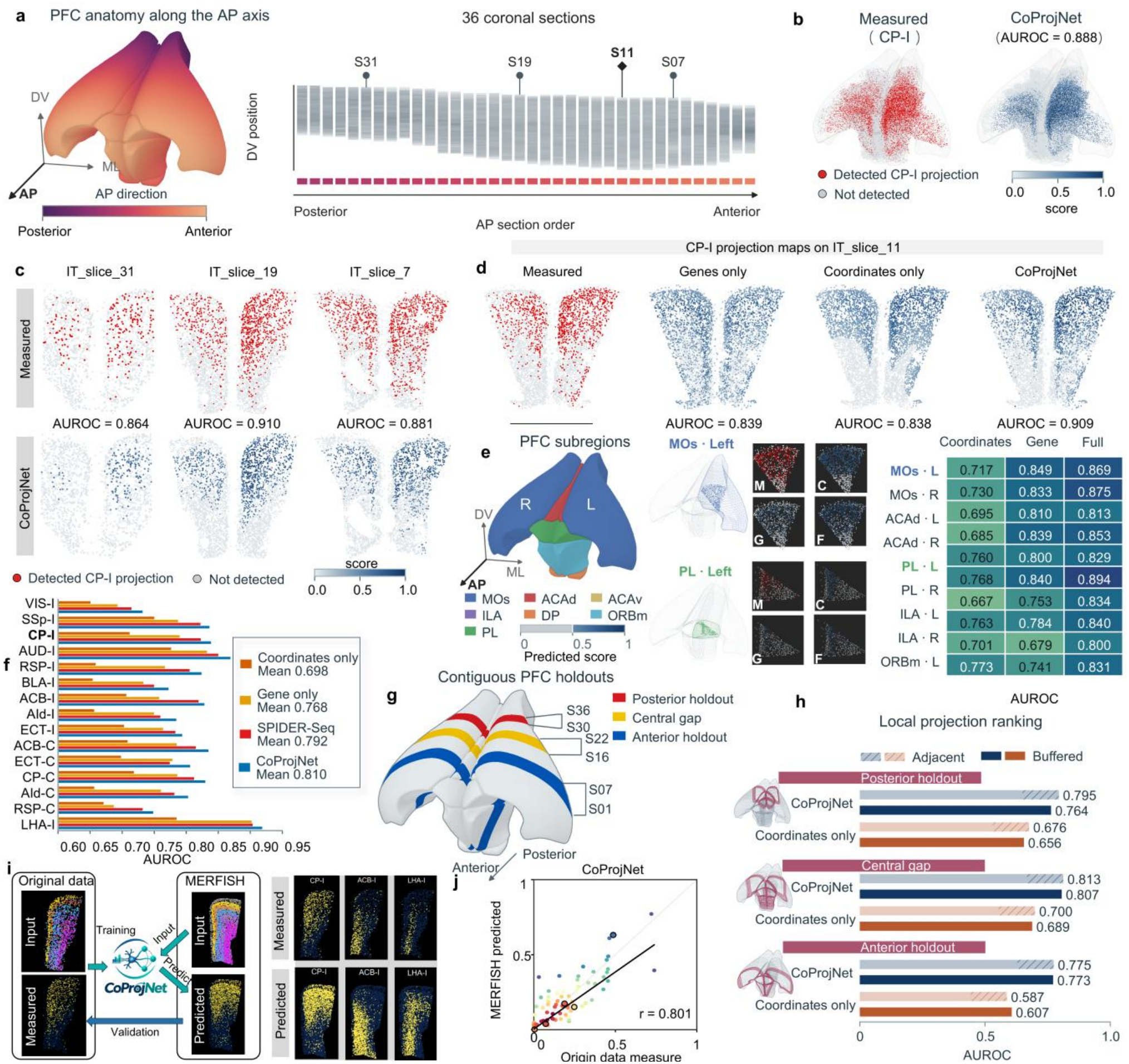
CoProjNet recovers spatial projection patterns and distinguishes neurons within anatomical regions. **a,** Prefrontal cortex (PFC) anatomy and anteroposterior order of 36 coronal sections. **b–d,** Measured ipsilateral caudoputamen (CP-I) projections and predicted scores in three dimensions (**b**), in three example sections (**c**) and across model configurations in section S11 (**d**). Red and gray mark detected and non-detected projections, respectively. Blue intensity indicates predicted scores. **e,** CP-I maps and area under the receiver operating characteristic curve (AUROC) for eligible subregion–hemisphere groups in S11. Insets show measured labels (M) and predictions from the coordinates-only (C), gene-only (G) and full (F) models. **f,** Within-stratum AUROC across 15 targets for CoProjNet, SPIDER-Seq and the two single-input models. Strata are defined by section, subregion and hemisphere. **g,h,** Locations of three contiguous seven-section test blocks (**g**) and mean within-stratum AUROC with or without adjacent training sections (**h**). **i,** Application of SPIDER-Seq-trained CoProjNet to MERFISH section 44, with measured projections from held-out SPIDER-Seq section IT_slice_18 shown alongside thresholded predictions (*11*, *14*). **j,** Measured and predicted source shares across 75 subregion–target pairs (Pearson’s *r* = 0.801). For each target, source shares are calculated among all positive cells across the five shared subregions. Outlined points indicate CP-I.

We then asked whether CoProjNet could distinguish candidate projection neurons within an anatomically defined region. Using Allen Brain Atlas annotations, we compared cells from the same section, PFC subregion and hemisphere (*16*). For CP-I in S11, CoProjNet achieved higher AUROC than both single-input models in all ten evaluable groups (Fig. 4e). Across all 15 targets, mean within-stratum AUROC was 0.810 for CoProjNet, 0.792 for SPIDER-Seq, 0.768 for the gene-only model and 0.698 for the coordinates-only model, with CoProjNet outperforming all three comparators for every target (Fig. 4f and Supplementary Table 11). At 100 candidates per section and target, CoProjNet recovered 1,380 additional detected cell–target pairs compared with SPIDER-Seq (Supplementary Table 11). Within-stratum average precision showed the same pattern (Supplementary Fig. 10 and Supplementary Table 11), and the anatomical coverage of these comparisons is shown in Supplementary Fig. 11 and Supplementary Table 12. CP-C illustrates the complementary value of fine-scale evaluation. Although the coordinates-only model tracked cross-section positive fractions more closely (Spearman’s ρ = 0.589 versus 0.514 for CoProjNet), CoProjNet substantially improved cellular discrimination within matched anatomical strata (within-stratum AUROC 0.825 versus 0.715; Supplementary Fig. 9, Supplementary Table 11 and Supplementary Note 1).

We next tested whether CoProjNet could predict across contiguous gaps in projection coverage by holding out seven consecutive sections in the posterior, central or anterior PFC. For each block, we compared models trained with immediately adjacent sections against models in which those bordering sections were replaced by more distant ones (Fig. 4g and Supplementary Table 13). Even after buffering, CoProjNet achieved higher within-stratum AUROC than the coordinates-only model for every target in all three blocks (Fig. 4h and Supplementary Table 14). The posterior block was most sensitive to buffering, with mean AUROC decreasing from 0.795 to 0.764 and declines extending beyond the CP-I example (Supplementary Fig. 12 and Supplementary Fig. 13). Changes were smaller in the central and anterior blocks, and the central gap came closest to the anteroposterior-stratified cross-validation reference (Supplementary Fig. 14). The different responses at the two ends to the same buffer in section order suggest that the value of a reference section may depend on how well it represents the anatomy and cellular composition of the tissue being mapped, as well as on its proximity.

We next tested whether projection patterns learned from SPIDER-Seq could transfer to the independently acquired mouse PFC MERFISH dataset published by Bhattacherjee et al. (*14*). Using an exploratory two-dimensional similarity alignment between the 5,507-cell analysis cohort of MERFISH section 44 and the 2,173 left-side cells of held-out SPIDER-Seq section IT_slice_18, we applied SPIDER-Seq-trained models to MERFISH and compared predicted maps for CP-I, ACB-I and LHA-I with measured projections (Fig. 4i and Supplementary Fig. 15). Across 15 targets and five shared PFC subregions, predicted source shares correlated with measured SPIDER-Seq shares (Pearson’s r = 0.801 for CoProjNet, 0.846 for coordinates-only and 0.697 for gene-only; Fig. 4j and Supplementary Fig. 16a). CoProjNet achieved the lowest equal-weight mean absolute source-share error across targets (7.63 pp), outperforming both the coordinates-only model (10.27 pp; lower error for 13 of 15 targets, excluding AUD-I and BLA-I) and the gene-only model (9.11 pp; lower error for 10 of 15 targets; Supplementary Fig. 16b,c; Supplementary Table 15 and Supplementary Table 16). Spatial maps for the remaining targets and model-comparison maps are shown in Supplementary Fig. 17. Although absolute predicted positive rates vary across platforms under reference-derived thresholds, these regional source-share results complement the within-stratum findings by showing that integrating gene expression with anatomical position improves cross-platform estimation of regional projection contributions (Supplementary Note 1).

### CoProjNet recovers spatially organized multi-target projection patterns

The projection of a neuron to one brain region tells only part of its connectivity, as individual prefrontal cortex (PFC) neurons often innervate multiple downstream targets through axonal collaterals. Although target-wise prediction measures how accurately individual projections are identified, it does not establish whether their combinations can be recovered within the same neurons. We therefore examined CoProjNet’s ability to predict these shared projection patterns across all 105 pairs of the 15 measured targets. CoProjNet improved dual-projection AUPRC for 103 pairs relative to the SPIDER-Seq baseline (mean gain, 2.03 percentage points), with larger gains among targets exhibiting greater observed co-projection overlap (Fig. 5a; Supplementary Table 17). These improvements were also reflected in tissue, where predicted projection motifs recapitulated the spatial organization of experimentally detected dual-projecting populations (Fig. 5a; Supplementary Fig. 18a).

**Figure 5.**
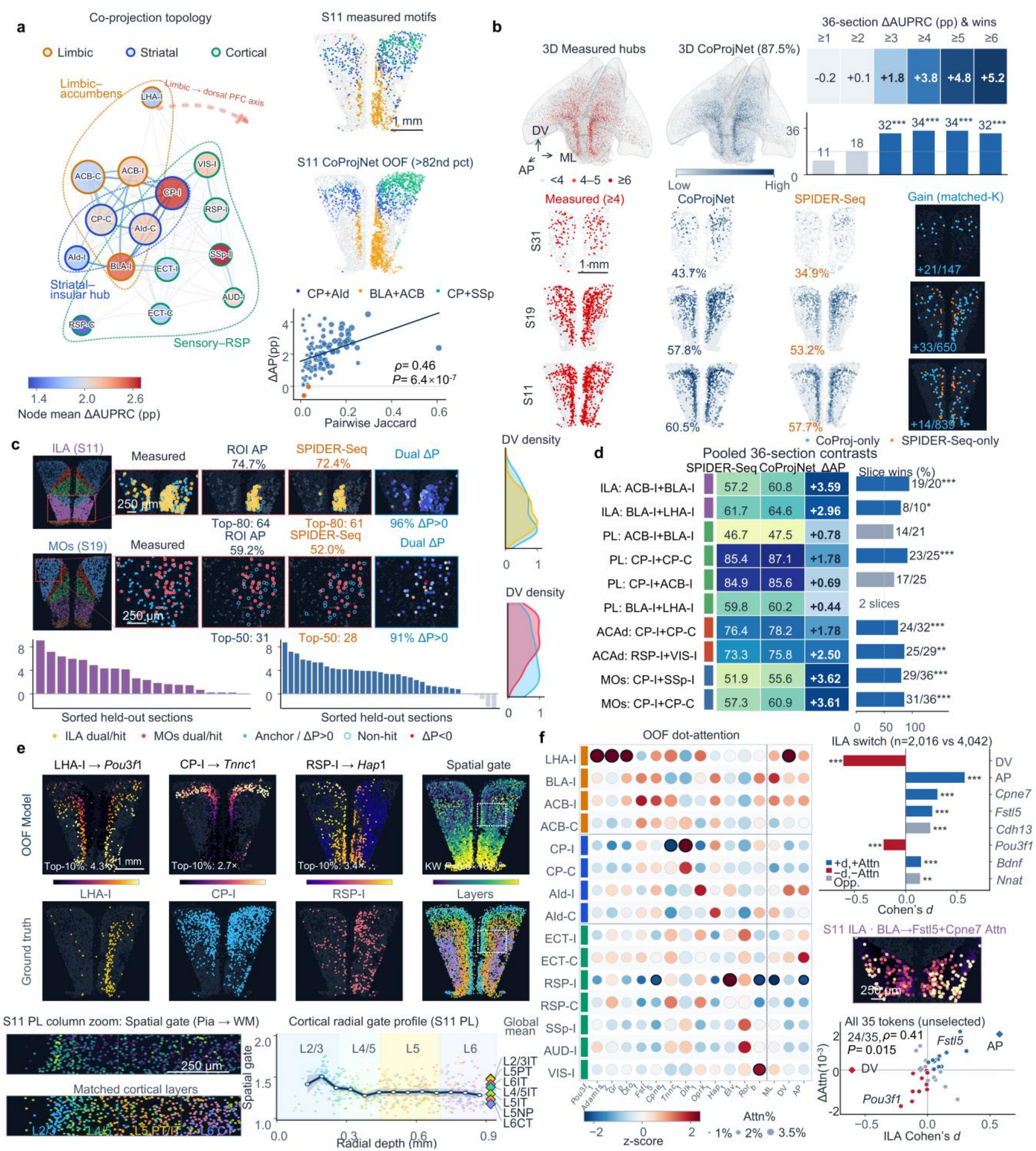
CoProjNet recovers spatial co-projection patterns and target-associated molecular–spatial features. **a,** Co-projection network (node size, cell count; color, node mean ΔAUPRC; edges, Jaccard overlap), observed and predicted motifs, and the relationship between target overlap and prediction gains. **b,** Three-dimensional and section-level recovery of multi-target projection hubs, with ΔAUPRC across target-count thresholds (≥1–6). **c,** Spatial predictions of dual-projecting neurons in ILA and MOs, with local and section-wise performance comparisons. **d,** AUPRC and section-wise wins across ten within-subregion projection contrasts. **e,** Spatial distributions of target-associated gene attention and expression-guided spatial gating, including cortical-layer profiles. **f,** Target-specific attention patterns and their concordance with molecular differences between dual- and single-projecting ILA neurons. All analyses use out-of-fold predictions from 36 PFC sections of a single mouse brain. ΔAUPRC denotes CoProjNet minus the SPIDER-Seq baseline, in percentage points. Asterisks indicate paired Wilcoxon significance (\**P* < 0.05, \*\**P* < 0.01, \*\*\**P* < 0.001); scale bars are indicated.

The distinction became more striking among neurons with increasingly complex projection patterns. CoProjNet performed comparably to the baseline when identifying neurons projecting to at least one or at least two targets, but its advantage grew as the number of measured targets increased, reaching a mean AUPRC gain of 5.15 percentage points for neurons projecting to at least six regions (Fig. 5b). This trend extended across the anteroposterior PFC, and spatial mapping revealed additional experimentally detected multi-target neurons recovered by CoProjNet under identical candidate screening budgets (Supplementary Fig. 18b; Supplementary Table 18). Thus, the predictive gains were particularly evident in neurons with extensive long-range projection repertoires.

A more demanding distinction arises within individual anatomical subregions, where neurons may share a projection target yet differ in their additional connections. In ILA, for example, neurons projecting to ACB-I can be distinguished by whether they also project to BLA-I. CoProjNet resolved this difference more accurately than the baseline (AUPRC, 60.8% versus 57.2%), with corresponding improvements visible in the spatial distribution of individual neurons (Fig. 5c). Similar results emerged for caudoputamen-associated projection combinations in the secondary motor area (MOs), and CoProjNet improved discrimination across all ten examined subregion–target contrasts (Fig. 5d; Supplementary Fig. 19c; Supplementary Table 19). These results extend projection prediction beyond regional organization to differences in the target combinations of neurons occupying similar anatomical environments.

We next explored the molecular and spatial information associated with these distinctions. Cross-attention patterns varied across projection targets and genes, including Pou3f1, Tnnc1 and Hap1, while expression-guided spatial gating exhibited distinct cortical-layer distributions (Fig. 5e; Supplementary Fig. 18c,d). Attention profiles were moderately reproducible across training checkpoints, and differences in attention between dual- and single-projecting ILA neurons were associated with corresponding molecular and spatial feature differences (Fig. 5f; Supplementary Fig. 19a,b; Supplementary Table 20; Supplementary Note 2). These patterns provide a tissue-level view of how CoProjNet draws on target-associated molecular information and anatomical context to distinguish neuronal projection populations.

### Reference-guided learning extends spatial projection inference beyond measured targets

Spatial projection assays localize projecting neurons within their anatomical context, whereas dissociated single-cell profiling can provide complementary measurements of projection targets. We reasoned that shared molecular features could bridge these complementary datasets, extending spatial projection prediction beyond the measured panel (Fig. 6a). Using the SPIDER-Seq datasets from Sun et al., we trained a logistic regression model on 32 shared genes from 15,791 dissociated neurons, withholding all spatial BLA-I labels (*11*). At the same screening budget, the model recovered 864 experimentally detected BLA-I cells, compared with an average of approximately 510 using shuffled reference labels (Fig. 6b, Supplementary Fig. 20 and Supplementary Table 21). This result establishes the predictive value of projection-associated molecular information across dissociated and spatial datasets, providing a basis for spatial target expansion.

**Figure 6.**
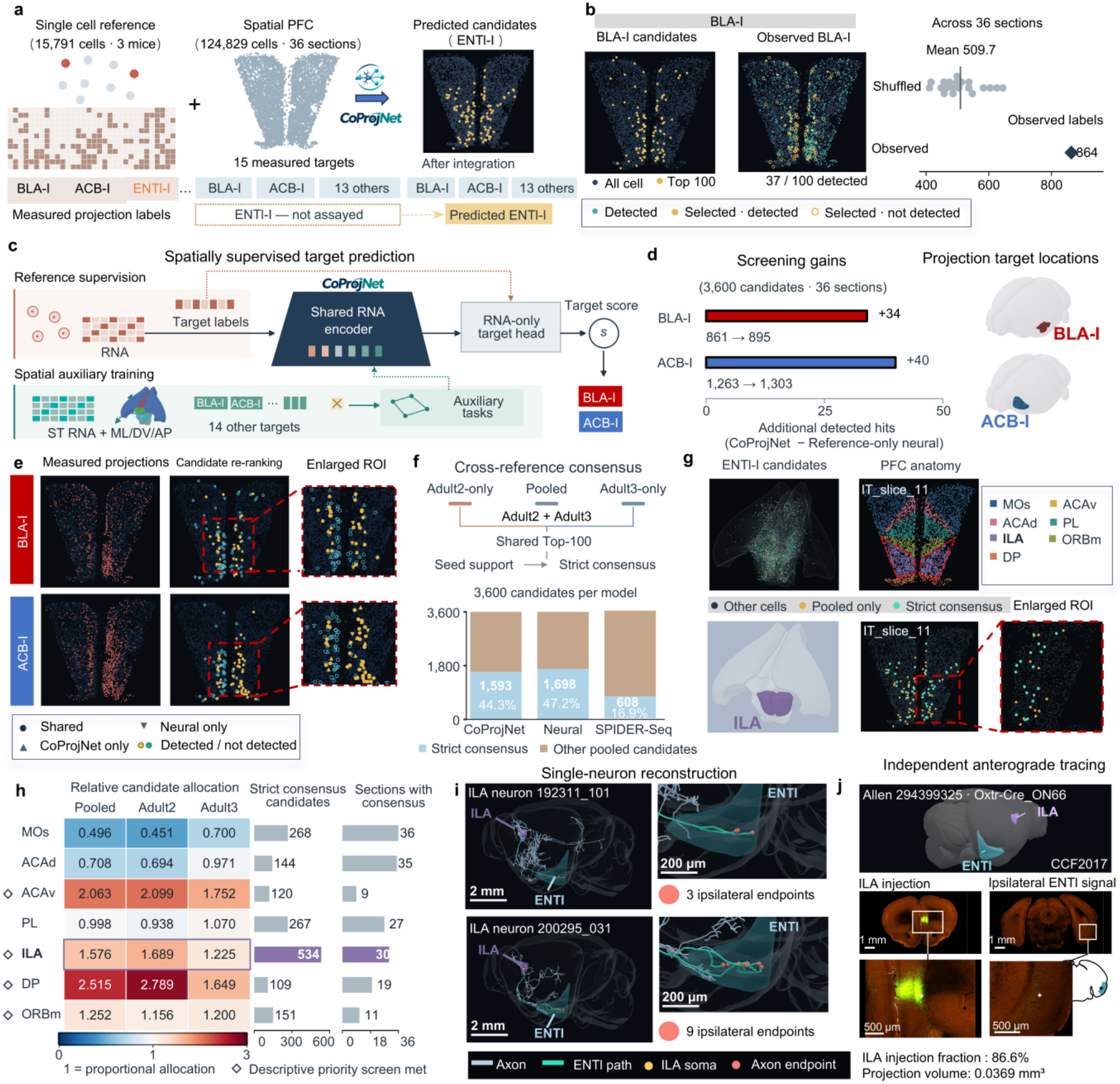
Reference-guided learning extends spatial projection inference beyond measured targets. **a,** Overview of projection-target expansion using single-cell reference and spatial transcriptomic data. **b,** Reference-only BLA-I candidate predictions and detected hits compared with within-animal label-shuffling controls. **c,** Shared RNA encoding with reference and 14-target spatial auxiliary supervision. **d,** Additional detected BLA-I and ACB-I cells recovered by CoProjNet over the reference-only neural model (100 candidates per section). **e,** Measured projections and candidate re-ranking for BLA-I and ACB-I in section IT_slice_11. **f,** Cross-reference and seed-wise consensus of ENTl-I candidates from Joint CoProjNet, reference-only neural and SPIDER-Seq. **g,** Spatial distribution and PFC localization of ENTl-I candidates. **h,** Relative candidate allocation and strict-consensus support for Joint CoProjNet across seven PFC subregions; diamonds mark prioritized regions. **i,** Independent single-neuron reconstructions showing ILA axonal trajectories and endpoints within ipsilateral ENTl (*3*). **j,** Independent anterograde tracing showing the ILA injection site, enlarged ipsilateral ENTl fluorescence and the Allen Common Coordinate Framework (CCF2017) reference (*2*, *16*, *18*). Spatial BLA-I and ACB-I labels were withheld during training. External anatomical data support ILA-to-ENTl connectivity rather than individual candidate predictions.

Direct reference-to-spatial transfer, however, leaves existing spatial projection measurements underutilized. CoProjNet repurposes these measurements as auxiliary supervision to learn a shared RNA representation, using the other 14 measured spatial targets to inform the prediction of a withheld target (Fig. 6c). In separate experiments withholding BLA-I and ACB-I, CoProjNet recovered 34 and 40 additional experimentally detected cells, respectively, relative to the architecture-matched reference-only neural model, using three-seed ensemble scores and a fixed budget of 100 candidates per section (Fig. 6d). SPIDER-Seq (Reference-only XGBoost) recovered 982 and 1,402 detected cells for BLA-I and ACB-I, respectively (Supplementary Table 22). Spatial auxiliary supervision reshaped the selection and spatial distribution of prioritized cells (Fig. 6e), with screening effects varying across candidate budgets and anatomical subregions (Supplementary Fig. 21–Supplementary Fig. 24 and Supplementary Table 22–Supplementary Table 25). These results highlight the potential of measured spatial projections to inform candidate selection for targets beyond the original panel.

We next explored the anatomical distribution of neurons potentially projecting to the ipsilateral lateral entorhinal area (ENTl-I), a target measured in two reference mice but absent from the spatial panel. Integrating reference supervision with all 15 measured spatial targets, CoProjNet retained 1,593 strict-consensus candidates, compared with 608 for reference-only XGBoost and 1,698 for reference-only neural (Fig. 6f). Mapping the candidates back onto PFC anatomy revealed four priority subregions shared by the two neural models (Fig. 6g; Supplementary Fig. 25 and Supplementary Fig. 26). Among these regions, ILA showed consistent enrichment across reference settings (1.23–1.69-fold relative to cellular abundance) and harbored the largest number of strict-consensus candidates from CoProjNet (534), spanning all 30 sections containing this region (Fig. 6h and Supplementary Table 26).

To assess whether this recurrent localization in ILA was supported by independent anatomical data, we examined external single-neuron reconstructions and viral tracing resources. Examination of the ION single-neuron reconstruction dataset identified 11 of 149 evaluable ILA neurons with axonal arborization in ipsilateral ENTl (*3*, *17*). Tracing individual axonal trajectories, we identified two ILA neurons from distinct brains with three and nine reconstructed axonal endpoints within ENTl, respectively (Fig. 6i, Supplementary Fig. 27, Supplementary Table 27 and Supplementary Table 28). Independent Allen anterograde tracing further revealed projection signals in ipsilateral ENTl following an injection centered in ILA, consistent with published anterograde and retrograde tracing evidence (Fig. 6j, Supplementary Fig. 28 and Supplementary Fig. 29) (*2*, *18*, *19*). Together, these findings illustrate how CoProjNet can turn complementary projection measurements into spatially defined, anatomically grounded hypotheses, providing a computational means of prioritizing where to investigate neuronal connectivity beyond the measured panel (Supplementary Note 3).

## Discussion

Paired molecular and tracing measurements provide a foundation for inferring neuronal projections beyond directly profiled cells (*10*, *11*). CoProjNet builds on these measurements by integrating gene expression, anatomical position and shared target representations for multi-target prediction. Our findings demonstrate how complementary experimental measurements can support two related applications: mapping projection populations across spatial tissue and prioritizing candidate sources for targets beyond the measured panel. Together, these applications extend spatial projectomic inference along both anatomical and projection-target dimensions.

Molecular and anatomical information contribute complementary insights into neuronal projection organization (*13*, *20*, *21*). Anatomical position captures the broad spatial distribution of projection populations, whereas gene expression distinguishes neurons with different projection identities within similar anatomical contexts. Consistent with this division, local evaluations showed improved cellular discrimination within matched anatomical strata, and cross-platform MERFISH analysis aligned predicted regional source shares with measured spatial patterns. These findings highlight the value of integrating molecular and spatial information to characterize projection organization at both cellular and regional scales.

A central design principle of CoProjNet is to connect shared projection-target representations with the molecular and anatomical characteristics of individual neurons. Training-derived co-projection relationships inform target representations, while cell-conditioned queries adapt them to neuron-specific contexts. Ablation analyses demonstrated the complementary predictive contributions of molecular and spatial information and the benefits of adaptive target queries. By integrating target-level relationships with cell-specific heterogeneity, CoProjNet provides a flexible approach to modeling diverse neuronal projection patterns.

Beyond spatial mapping, existing projection measurements can provide valuable supervision for inferring additional targets. In withheld-target experiments, combining dissociated projection references with spatial auxiliary supervision improved the recovery of projection-positive neurons compared with the architecture-matched reference-only neural model under matched screening budgets. Applied to the spatially unmeasured ENTl-I target, this strategy prioritized candidate neuronal populations in ILA. Independent single-neuron reconstructions, Allen anterograde tracing and published directional tracing provided complementary anatomical support for ILA-to-ENTl connectivity. In this way, auxiliary supervision from measured spatial targets turns dissociated single-cell references into spatially resolved hypotheses that extend beyond the original tracing panel.

The growing availability of complementary molecular and projection datasets offers opportunities to extend CoProjNet across brain regions, animals and experimental platforms (*22–24*). We evaluated this potential using an independent three-dimensional EASI-FISH dataset from the central amygdala (CeA), with projection predictions tested across held-out animals (*25*). CoProjNet improved macro-AUROC over the SPIDER-Seq baseline across all five measured targets and recovered variation in projection prevalence among molecularly defined neuronal populations (Supplementary Fig. 30; Supplementary Table 29 and Supplementary Table 30; Supplementary Note 4). Performance nevertheless varied with the prediction task: although molecular–spatial integration improved discrimination for spatially segregated targets, simpler models achieved higher macro-AUPRC in this dataset. The sparse projection co-labeling and lack of cross-animal anatomical registration may influence the relative benefits of spatial conditioning and shared target representations. Broader paired datasets, anatomically aligned coordinates and prospective tracing of predicted neurons will help establish the generality of these predictions and extend their utility for studying neuronal connectivity.

## Materials and Methods

### Dataset and problem formulation

We used a SPIDER-Seq dataset comprising 124,829 cells from 36 mouse PFC sections sampled from a single mouse brain (*11*). For each cell, the dataset provides expression measurements for 32 genes, three-dimensional anatomical coordinates along the mediolateral (ML), dorsoventral (DV) and anteroposterior axes, and binary projection labels for 15 downstream brain regions. Because individual neurons can project to multiple downstream regions, projection inference constitutes a multi-label rather than a single-label classification problem.

Let *X* ∈ ℝ*^N^*^×32^ and *Z* ∈ ℝ*^N^*^×3^ denote the gene expression and spatial coordinate matrices, respectively, and *Y* ∈ {0,1}*^N^*^×15^ denote the observed multi-label projection matrix. Here, *Y_ij_* = 1 indicates that cell *i* has an observed positive projection label for target region *j*. Given a cell’s molecular and spatial features, CoProjNet estimates the probability of projection to each target, producing *Ŷ* ∈ [0,1]*^N^*^×15^. Co-projection relationships are estimated from training labels and used as shared target-level information.

For measured-target benchmarking, gene expression and anatomical coordinates were standardized using statistics estimated exclusively from the corresponding training data. Application analyses additionally used mouse PFC MERFISH data from Bhattacherjee et al. and 15,791 dissociated excitatory reference neurons from three mice in the SPIDER-Seq study (*11*, *14*). Independent anatomical assessment used ION single-neuron reconstructions from Gao et al., the corresponding subset of the compiled axon-projection matrix from Liu et al., Allen anterograde tracing and published directional tracing matrices from Zingg et al. (*2*, *3*, *17–19*). Cross-animal evaluation additionally used three-dimensional central amygdala EASI-FISH data from Wang et al. (*25*). Dataset sources and analytical roles are summarized in Supplementary Table 1, with application-specific inputs described in Supplementary Methods 10–15. Further details on data preprocessing and feature specifications are provided in Supplementary Methods 1.

### Molecular, spatial and co-projection representations

To retain feature-level information for target-specific prediction, CoProjNet represents individual gene expression values and anatomical coordinates as separate tokens, rather than aggregating them into a single cell embedding. For each neuron *i*, the expression value of gene *k* is transformed into a 64-dimensional token using a gene-specific learnable weight and bias:

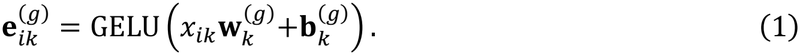

This formulation preserves gene identity through gene-specific parameters while retaining expression-dependent information. Similarly, the three standardized anatomical coordinates are independently encoded into spatial tokens. The resulting 32 gene tokens and three spatial tokens are concatenated to form a feature sequence *F_i_* ∈ ℝ^35×64^, providing molecular and spatial representations for subsequent target-specific cross-attention.

To capture relationships among projection targets, CoProjNet constructs a co-projection graph from the observed multi-label patterns in the training data. Specifically, the conditional co-projection probability between targets *j* and *k* is calculated as

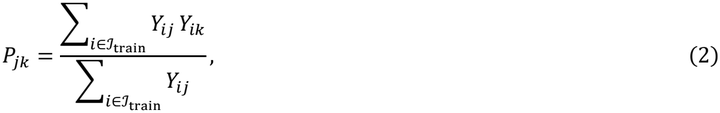

where ℐ_train_ denotes the training cells. These probabilities quantify how frequently target *k* is co-labeled among neurons with a positive projection label for target *j*. A weighted adjacency matrix is constructed by thresholding off-diagonal conditional co-projection probabilities at 0.2, followed by edge reweighting, self-loop addition and normalization (Supplementary Methods 2). Using one-hot target identities as initial node features, a two-layer graph convolutional network learns relational target embeddings *T* ∈ ℝ^15×64^ (*26*, *27*). Unlike independent target representations, these embeddings incorporate training-derived co-projection relationships, providing a shared target-level structure that can subsequently be adapted to individual neurons.

### Cell-conditioned target queries and cross-attention

The graph-derived target embeddings capture co-projection relationships shared across neurons, but do not account for differences in their molecular and anatomical context. To adapt these representations to individual cells, CoProjNet incorporates spatial conditioning into target query construction. Standardized anatomical coordinates **z***_i_* are encoded through a Fourier-enhanced residual spatial network to obtain a spatial representation **h***_i_*, which is subsequently projected into a shared spatial shift **S***_i_* (*28*). This shift introduces cell-specific anatomical information common to all projection targets.

Because a shared spatial shift cannot capture differences in how individual targets relate to anatomical position, we introduce a low-rank interaction between the target embedding **T***_j_* and spatial representation **h***_i_*:

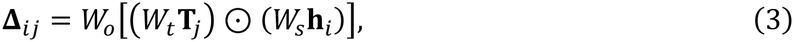

where *W_t_* and *W_s_* project target and spatial features into a shared low-dimensional space, *W_o_* maps their interaction back to the embedding dimension, and ⊙ denotes element-wise multiplication. Unlike the shared spatial shift, **Δ***_ij_* varies across both cells and projection targets, allowing target representations to respond differently to the same anatomical context.

Because neurons with similar anatomical locations may differ in molecular identity and projection patterns, CoProjNet additionally uses an expression-guided gate to modulate the target-specific interaction. Gene tokens are mean-pooled to obtain a molecular representation **m***_i_*, which is combined with the standardized coordinates to calculate a cell-specific gating coefficient:

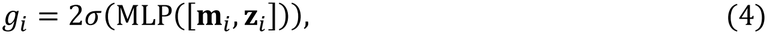

where *σ* denotes the sigmoid function. The resulting scalar is shared across all targets of the same neuron and modulates only the low-rank interaction term. The conditioned target query is then defined as

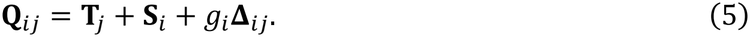

This formulation retains the shared co-projection structure while incorporating cell-specific anatomical context and molecularly informed modulation of target–spatial interactions.

For each neuron, the 15 conditioned target queries attend to the 35 molecular and spatial feature tokens, which serve as keys and values in a multi-head cross-attention block with residual connections and feed-forward transformations (*29*):

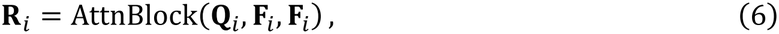

where **R***_i_* ∈ ℝ^15×64^ contains target-specific neuronal representations after cross-attention, residual normalization and feed-forward transformation. Each representation is mapped to a projection score using a shared linear readout and a target-specific bias. The probability of neuron *i* projecting to target *j* is given by

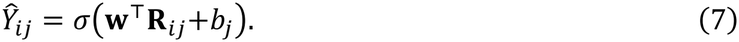

Target-wise sigmoid outputs allow a neuron to receive positive predictions for multiple projection targets without imposing a mutually exclusive classification constraint. Further architectural and implementation details are provided in Supplementary Methods 3.

### Model training and optimization

Neuronal projection prediction involves imbalanced target labels and requires distinguishing positive from negative projection targets within individual neurons. To address these challenges, CoProjNet combines asymmetric loss (ASL) with a cell-wise ranking objective (*30*, *31*):

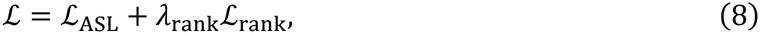

where ASL reduces the contribution of easily classified negative labels, mitigating their dominance during multi-label training. The cell-wise ranking loss further encourages positive projection targets to receive higher scores than negative targets within each neuron, complementing target-wise classification with an explicit ranking constraint. We used a negative focusing parameter of *γ*_neg_ = 2 and a ranking weight of *λ*_rank_ = 0.05. Complete loss definitions and implementation details are provided in Supplementary Methods 4.

For the primary measured-target benchmark, CoProjNet was optimized using Adam with a learning rate of 5 × 10^−4^ and a batch size of 256 for up to 200 epochs (*32*). Model selection was based on validation macro-AUPRC. Checkpoints were updated when the metric improved by more than 10^−4^, and training was stopped after 20 consecutive epochs without such improvement. The selected checkpoint was used for subsequent evaluation. All training and model selection procedures were performed independently of the held-out evaluation sections.

### Experimental design and evaluation

We evaluated CoProjNet using five-fold anteroposterior-stratified, section-held-out cross-validation across 36 PFC sections from a single mouse brain (*33*, *34*). Sections were ordered by their anteroposterior positions and distributed across five folds to balance anatomical coverage. In each iteration, one fold was reserved for testing, the next for validation and the remaining three for training. The main benchmark and its matched ablation comparisons used the same section partitions and were repeated with three training seeds (42, 43 and 44). Gene expression and spatial coordinates were standardized using training-derived statistics, and co-projection graphs were constructed exclusively from training labels (*35*). Model selection was performed on validation data, with all held-out sections excluded from training and optimization.

We compared CoProjNet with the SPIDER-Seq baseline, implemented as 15 independently trained XGBoost binary classifiers (*11*, *36*). Both methods were trained from scratch using identical gene expression and spatial features, preprocessing parameters and data partitions. CoProjNet checkpoints were selected using validation macro-average precision (macro-AP), whereas XGBoost boosting rounds were selected separately for each target using its validation AP. Macro-AUPRC, computed as the mean AP across the 15 projection targets, served as the primary evaluation metric, complemented by macro-AUROC, micro-AUPRC and threshold-dependent classification metrics (*37*). Micro-AUPRC was computed by pooling all cell–target predictions and labels. Overall performance was averaged across three seeds within each fold and then across the five folds, with standard deviations computed across the five fold means. Target-wise metrics were computed from pooled out-of-fold predictions within each seed and subsequently averaged across seeds, whereas section-wise metrics were computed separately for individual held-out sections. Binary classification was evaluated using a fixed threshold of 0.5 and, in a supplementary analysis, a single target-shared threshold optimized for micro-F1 on the corresponding validation set for each method, fold and seed (Supplementary Methods 5).

We conducted a series of ablation experiments to assess the contributions of molecular and spatial features, co-projection graph structure and cell-conditioned target queries. Graph representations were examined using empirical co-projection graphs, identity graphs and permuted graphs, while query conditioning was evaluated against static target queries. A 2 × 2 factorial design further quantified the separate contributions and interaction of graph-guided target encoding and cell-conditioned queries using paired difference-in-differences. Additional ablations examined shared spatial conditioning, low-rank target–spatial interactions and expression-guided gating, alongside approximately parameter-matched architectural controls. We also stratified neurons by their observed number of positive projection targets to assess performance across projection cardinalities. All comparisons followed matched data partitions and evaluation procedures, with detailed configurations provided in Supplementary Methods 6 and Supplementary Methods 7.

### Spatial prediction and cross-platform application

Held-out predictions were mapped to anatomical coordinates for spatial evaluation. CoProjNet, SPIDER-Seq, gene-only and spatial-only models were compared within strata defined by section, PFC subregion and hemisphere using AUROC and AP. Contiguous seven-section holdouts compared adjacent and buffered training coverage using matched training section counts and identical evaluation cells (Supplementary Methods 8 and 9).

MERFISH application used dedicated SPIDER-Seq-trained models with 17 shared genes and two-dimensional ML/DV coordinates, with binary gene detection standardized using reference training statistics. An exploratory section-specific two-dimensional similarity transform mapped the 5,507-cell analysis cohort from MERFISH section 44 (five shared PFC subregions) to the coordinate frame of the 2,173 left-side cells in held-out SPIDER-Seq section IT_slice_18 (*14*). Frozen models and reference-validation thresholds yielded predicted-positive cells for comparing regional source shares across the five subregions using Pearson correlation and mean absolute error (Supplementary Methods 10).

### Multi-target co-projection and interpretability analyses

Multi-target co-projection patterns, hub recovery, within-subregion contrasts and model-level feature-weighting diagnostics were evaluated using out-of-fold predictions and attention or spatial-gate weights from all 15 PFC fold–seed checkpoints (Supplementary Methods 11). Pairwise co-projection was scored by the product of target probabilities across all 105 target pairs, multi-target hub scores were summed across targets, and within-subregion contrasts tested whether CoProjNet separated dual-projecting from anchor-only neurons using paired Wilcoxon tests across eligible sections.

### Target expansion and anatomical assessment

Target expansion used 32 shared binary RNA features from reference and spatial cells. Reference-only BLA-I logistic transfer was assessed against 20 within-mouse label shuffles. Reference-only neural and Joint CoProjNet used matched RNA-only prediction paths in separate BLA-I and ACB-I experiments. Joint additionally trained the shared RNA encoder and attention block using the other 14 spatial targets. Hidden-target spatial labels were excluded from fitting, preprocessing, graph construction and model selection. Neural models used 50 complete source epochs; three-seed mean scores selected 100 candidates per section (Supplementary Methods 12).

ENTl-I prediction used pooled and separate Adult2/Adult3 references, with all 15 measured spatial targets supplying Joint auxiliary supervision. Strict consensus combined cross-reference Top-100 intersection with prespecified seed-support and ranking-validity criteria, followed by regional allocation analysis (Supplementary Methods 13).

Anatomical assessment combined ION reconstructions from Gao et al., the compiled projection matrix from Liu et al., Allen anterograde tracing and published directional tracing. Registered single-neuron morphology (SWC) endpoints were localized using the 25-µm Allen Common Coordinate Framework (CCF2017), and Allen projections were assessed after injection-specificity and laterality quality control (QC) to support source-region assessment (Supplementary Methods 14) (*16*).

### Cross-animal evaluation on central amygdala EASI-FISH data

To assess cross-animal transfer in a distinct brain region, we further evaluated CoProjNet against gene-only, matched MLP and SPIDER-Seq baselines on 29,509 central amygdala neurons from the three-dimensional EASI-FISH dataset of Wang et al. (*25*) using bidirectional animal holdout (Supplementary Methods 15).

## Supplementary Materials

Supplementary Materials for this manuscript include the following: Supplementary Figs. 1 to 30, Supplementary Tables 1 to 30, Supplementary Methods 1 to 15, and Supplementary Notes 1 to 4.

## Acknowledgments

### Funding

This work was supported in part by the National Key Research and Development Program of China (No. 2021YFF1201200), the National Natural Science Foundation of China under Grants (Nos. 62350004, 62332020). This work was carried out in part using computing resources at the High-Performance Computing Center of Central South University.

### Author contributions

S.C. and Y.H. conceived and designed the study, developed the computational framework, performed the experiments, analyzed the results and drafted the manuscript. J.W. supervised the research, provided scientific guidance and revised the manuscript. All authors reviewed and approved the final manuscript.

### Data and materials availability

The raw SPIDER-Seq spatial-omics data are available from [Hugging Face](https://huggingface.co/TigerZheng/SPIDER-STdata), and the raw dissociated single-cell RNA-seq data are available from GEO (GSE273066). The processed spatial PFC and dissociated excitatory-neuron datasets are available through SPIDER-web. The external mouse PFC MERFISH dataset of Bhattacherjee et al., including section 44 used in this study, is available from Zenodo (https://doi.org/10.5281/zenodo.8247792) (*38*). Prepared tutorial datasets, frozen predictions and example model checkpoints are available on Figshare (https://doi.org/10.6084/m9.figshare.35214241.v1) (*39*).

Registered single-neuron reconstructions and metadata were obtained from the [mouse PFC projectome of Gao et al.](https://mouse.digital-brain.cn/projectome/pfc) (*3*). The corresponding neuronal subset was extracted from the [compiled projection-matrix archive](https://zenodo.org/records/14242861) (*17*, *40*). Anterograde tracing images and regional projections were obtained from the [Allen Mouse Brain Connectivity Atlas](https://connectivity.brain-map.org/), including experiment 294399325. Anatomical localization used the [25-µm Allen CCF2017 annotations](https://download.alleninstitute.org/informatics-archive/current-release/mouse_ccf/annotation/ccf_2017/) (*16*). The published anterograde and retrograde connectivity matrices of Zingg et al. are available from the [UCLA B.R.A.I.N. project](https://uclabrain.org/neural-networks-of-the-mouse-neocortex/) (*19*). The three-dimensional central amygdala EASI-FISH dataset of Wang et al. is publicly available on Figshare (https://doi.org/10.25378/janelia.21171373) (*25*).

The CoProjNet source code (Python/PyTorch, MIT license) is available on GitHub (https://github.com/yihe-csu/CoProjNet), and the archival release (v0.1.0) used in this study is deposited on Zenodo (https://doi.org/10.5281/zenodo.24896805) (*41*). Reproducible tutorials, plotting modules and workflows are available on GitHub (https://github.com/yihe-csu/CoProjNet_Tutorials), with documentation hosted on Read the Docs (https://coprojnet-tutorials.readthedocs.io/en/latest/).

