## Supplementary Materials for "Inferring multi-target neuronal projection patterns from spatial transcriptomics with CoProjNet"


Chen *et al.*

### Supplementary Figures 1–30

#### Supplementary Figure 1

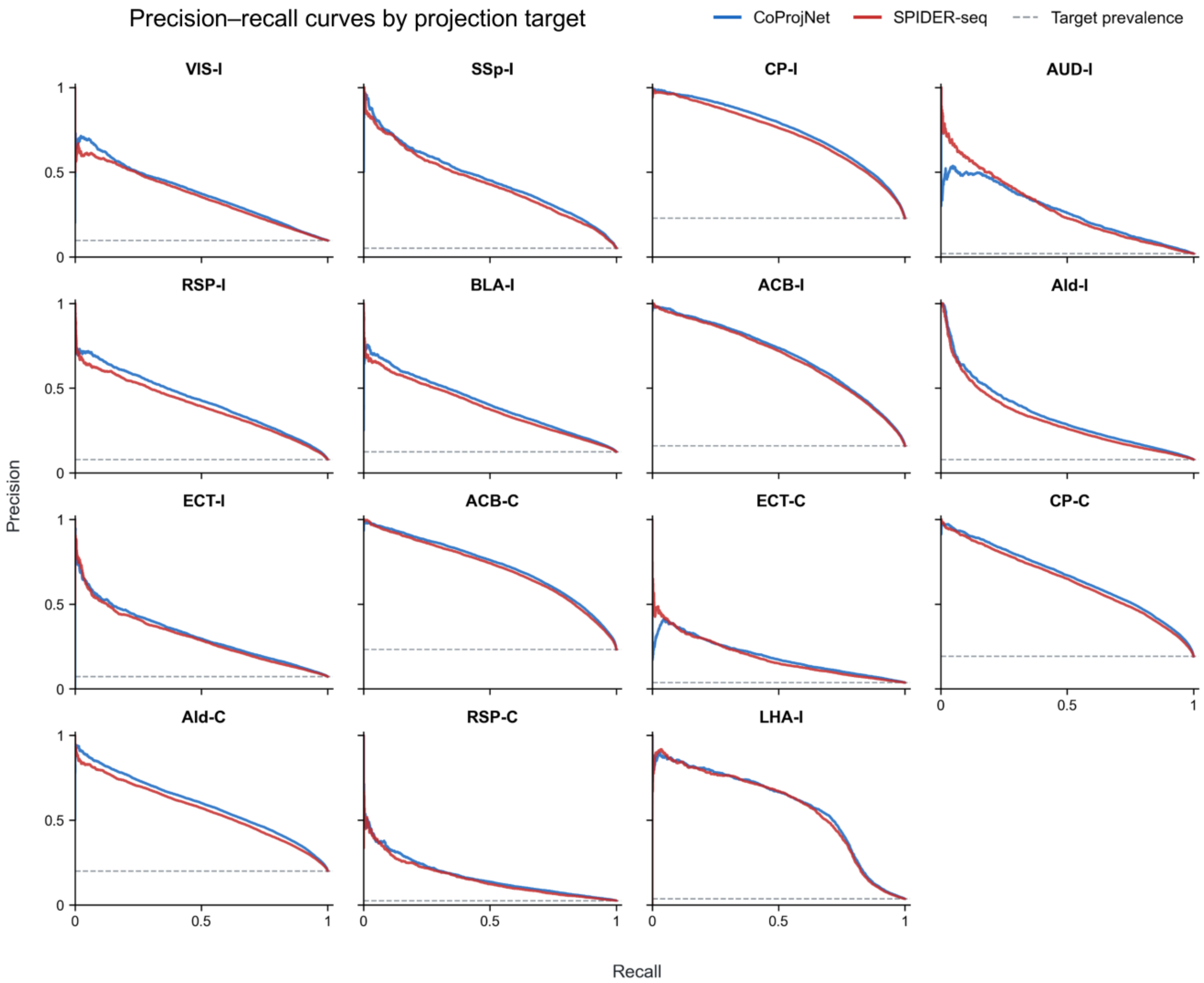


**Supplementary Fig. 1 Precision–recall curves for individual neuronal projection targets.** Precision–recall curves of CoProjNet and the SPIDER-Seq baseline across all 15 projection targets, evaluated using pooled out-of-fold predictions from section-level cross-validation. Blue and red lines represent CoProjNet and SPIDER-Seq, respectively. Dashed gray lines indicate the prevalence of positive cells for each target, corresponding to the expected precision of a random classifier.

### Supplementary Figure 2

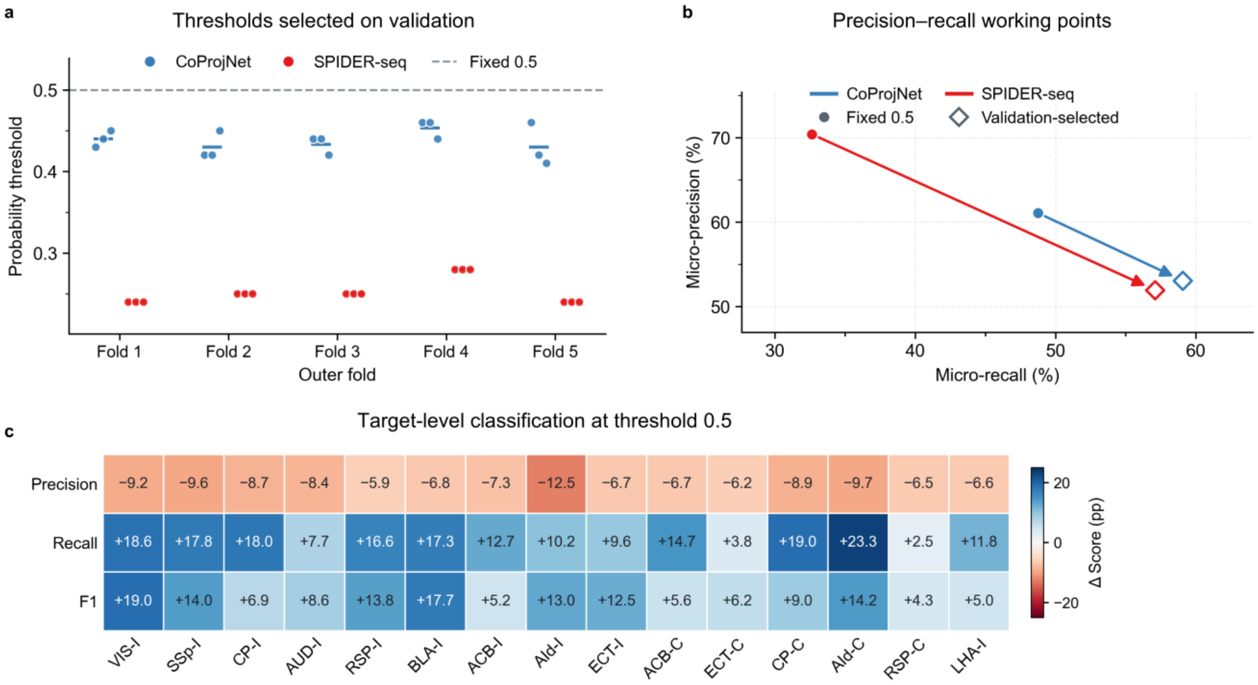


**Supplementary Fig. 2 Classification performance and precision–recall trade-offs under different decision thresholds.** **a,** Probability thresholds selected on validation data for CoProjNet and the SPIDER-Seq baseline across five cross-validation folds and three training seeds. Dashed line indicates the fixed threshold of 0.5. **b,** Micro-precision and micro-recall at the fixed threshold of 0.5 (circles) and validation-selected thresholds (diamonds). Arrows indicate changes in operating points under threshold selection. **c,** Target-wise differences in precision, recall and F1 score between CoProjNet and SPIDER-Seq at the fixed threshold of 0.5. Values represent percentage-point differences (CoProjNet minus SPIDER-Seq), averaged across three training seeds. Positive values indicate higher performance for CoProjNet.

### Supplementary Figure 3

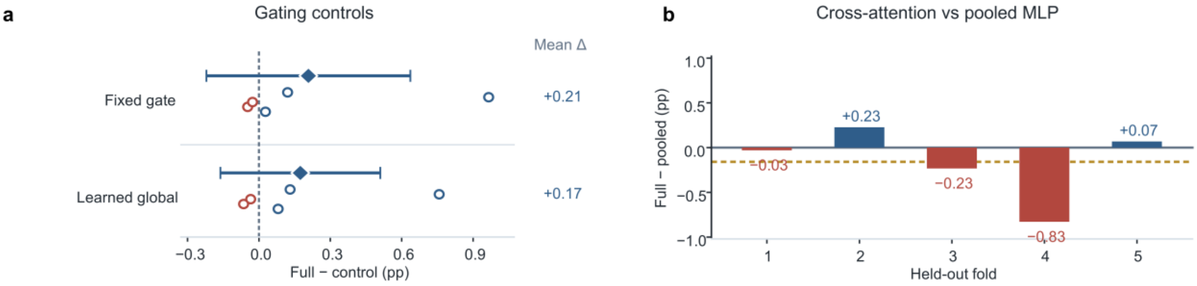


**Supplementary Fig. 3 Gating and cross-attention architecture controls. a,** Paired differences in macro-AUPRC between the full model and variants using fixed or learned global gating across five held-out cross-validation folds. Open circles represent individual fold-level differences, and diamonds with horizontal error bars indicate mean ± s.d. **b,** Fold-wise differences in macro-AUPRC between the full model and a parameter-matched pooled MLP without cross-attention. Blue and red indicate positive and negative differences (Full minus control), respectively. The dashed orange line indicates the mean difference across five folds. All results are averaged across three training seeds and expressed in percentage points.

### Supplementary Figure 4

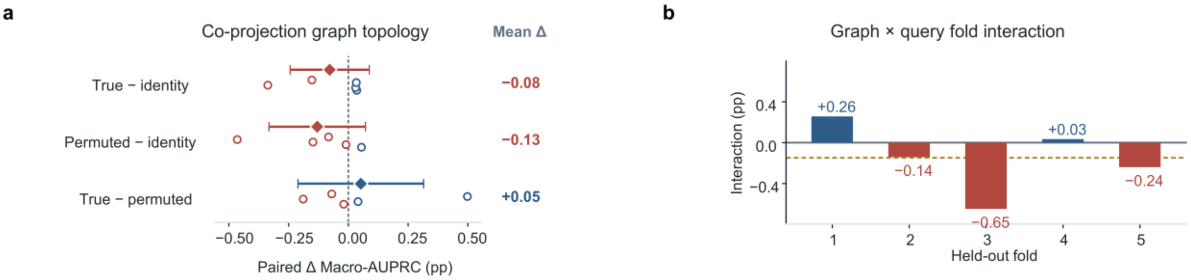


**Supplementary Fig. 4 Co-projection graph topology and graph–query interaction controls. a,** Paired differences in macro-AUPRC among true, identity and permuted co-projection graph configurations across five held-out cross-validation folds. Open circles represent individual fold-level differences, and diamonds with horizontal error bars indicate mean ± s.d. **b,** Fold-wise graph–query interaction effects, calculated as the difference between query-conditioning gains under true and identity graphs. Blue and red indicate positive and negative differences, respectively, and the dashed orange line indicates the mean interaction effect across five folds. Results are averaged across three training seeds, with permuted-graph results additionally averaged across three graph realizations per fold. All differences are expressed in percentage points.

### Supplementary Figure 5

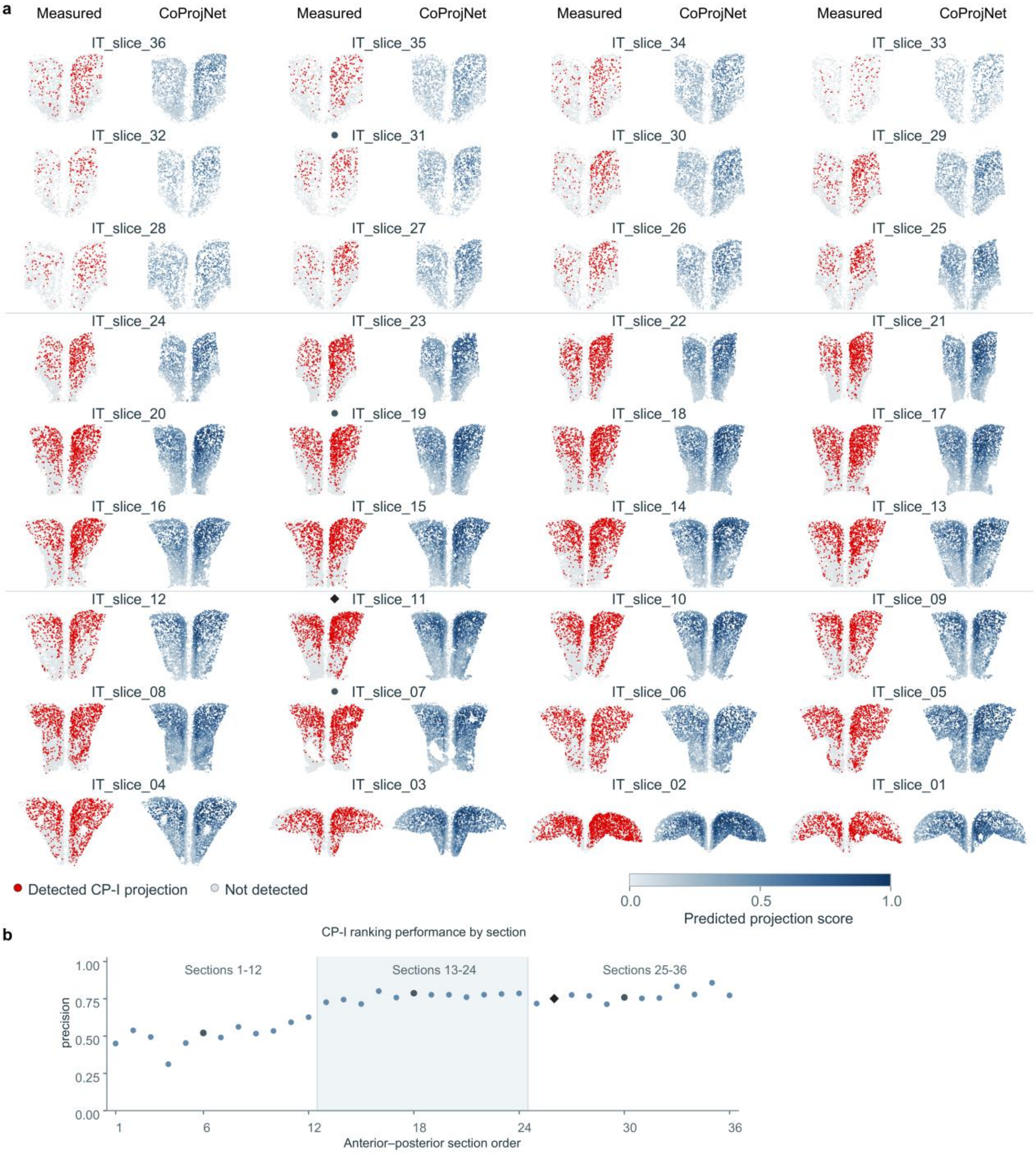


**Supplementary Fig. 5 CP-I projection maps and prediction performance across held-out prefrontal cortex (PFC) sections. a,** Detected CP-I projection labels and CoProjNet out-of-fold scores for all 36 coronal sections from a single mouse brain, arranged from posterior to anterior. Within each pair, the maps show the same cells in the same native section view. Red indicates a detected projection label, and light gray indicates no detected label. Blue intensity shows the mean of three seed-specific scores per cell on a common 0–1 scale. **b,** Within-section average precision (AP) in the same section order. AP was calculated separately for each training seed and then averaged across the three seeds. Dark circles mark the three sections shown in the main spatial comparison, and the diamond marks the matched example section, IT_slice_11.

### Supplementary Figure 6

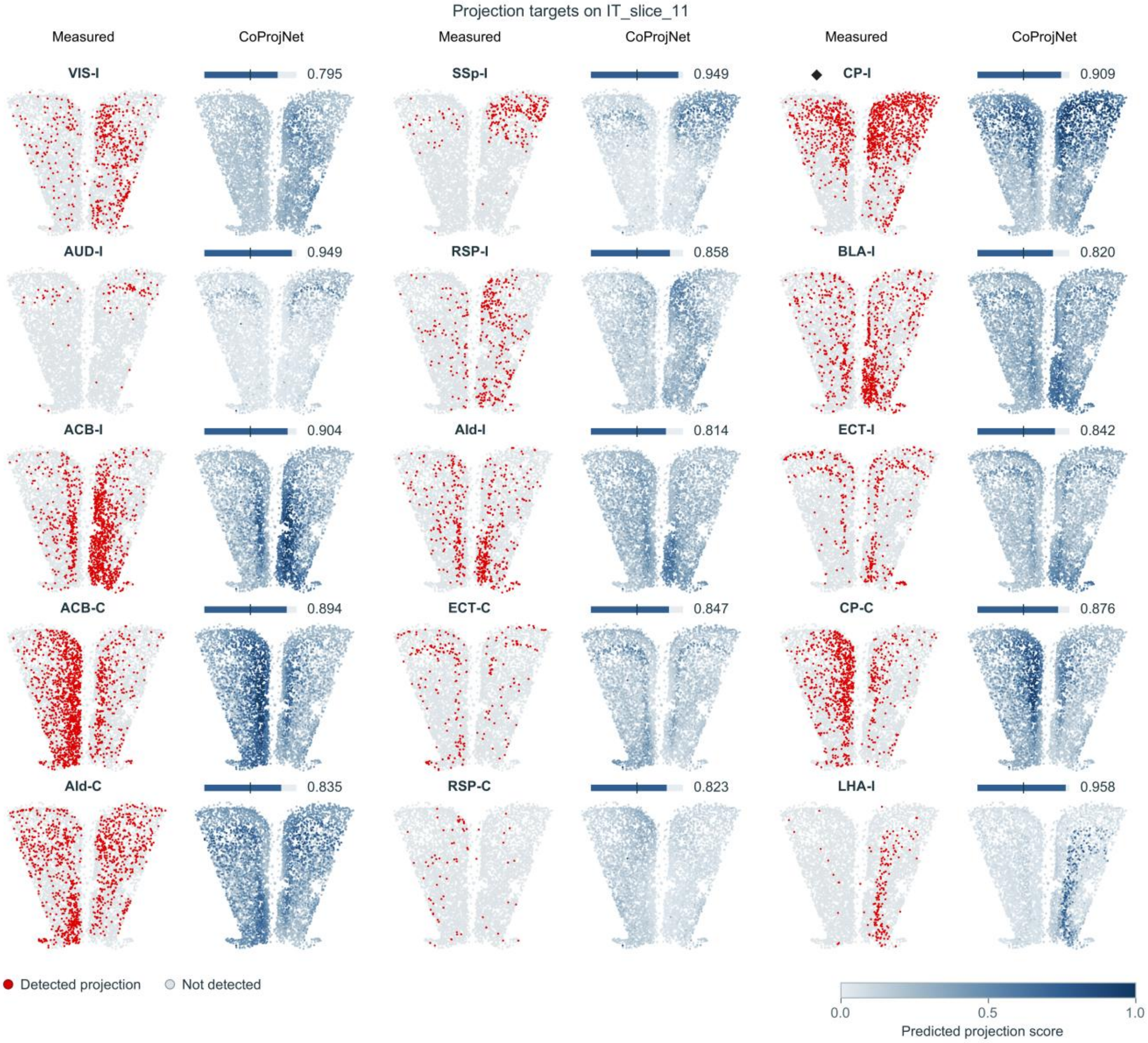



**Supplementary Fig. 6 Detected projection labels and CoProjNet scores for all 15 targets on IT_slice_11.** Each pair shows the same 5,659 held-out cells in the same native section view. Red indicates a detected projection label, and light gray indicates no detected label. The predicted maps show the mean of three seed-specific out-of-fold scores on a common 0–1 blue scale. Bars and numbers above the predicted maps indicate the area under the receiver operating characteristic curve (AUROC), calculated for each target against the detected labels using the scores shown. The tick on each bar marks AUROC = 0.5. The diamond identifies CP-I, the main-text example.

### Supplementary Figure 7

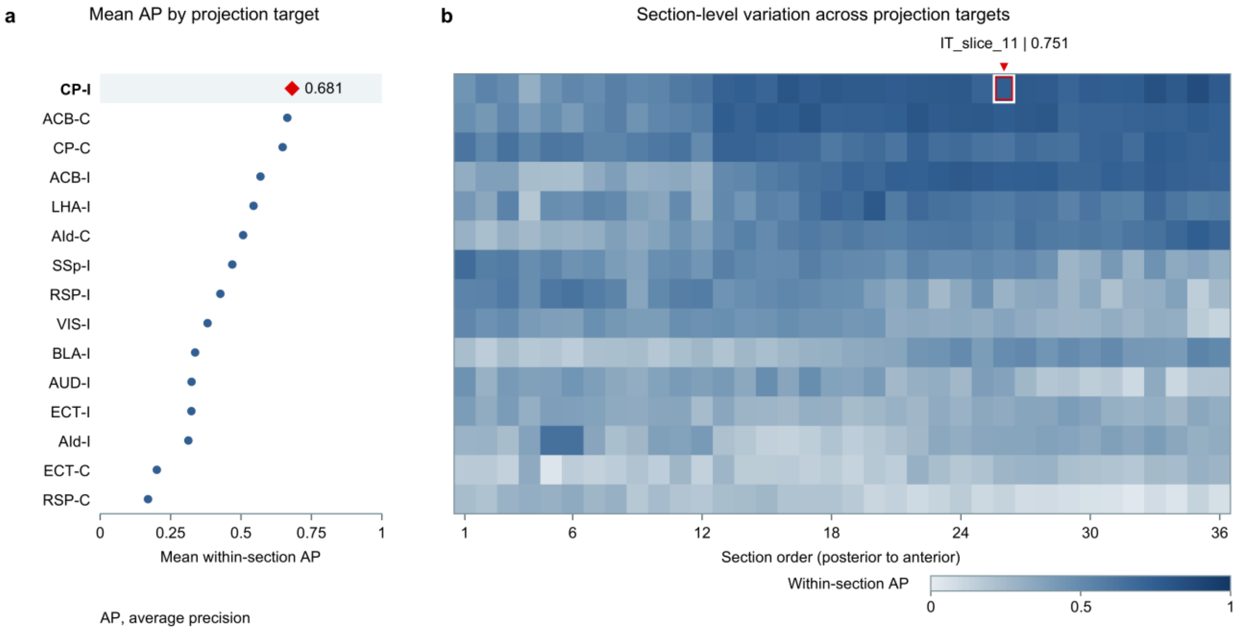


**Supplementary Fig. 7 Target ranking and section-level variation in projection prediction. a,** Mean within-section AP for the 15 projection targets. AP was calculated separately for each seed, averaged across the three seeds within each section and then averaged with equal weight across the 36 held-out sections. The red diamond marks CP-I, the target with the highest mean AP (0.681), selected for the main-text example. **b,** Within-section AP averaged across seeds for each target and section. Rows follow the ranking in **a**, and columns follow the posterior-to-anterior section order. The outlined cell marks IT_slice_11 for CP-I (AP = 0.751), the section closest to the median CP-I performance. Within-section AP is sensitive to the observed fraction of detected labels.

### Supplementary Figure 8

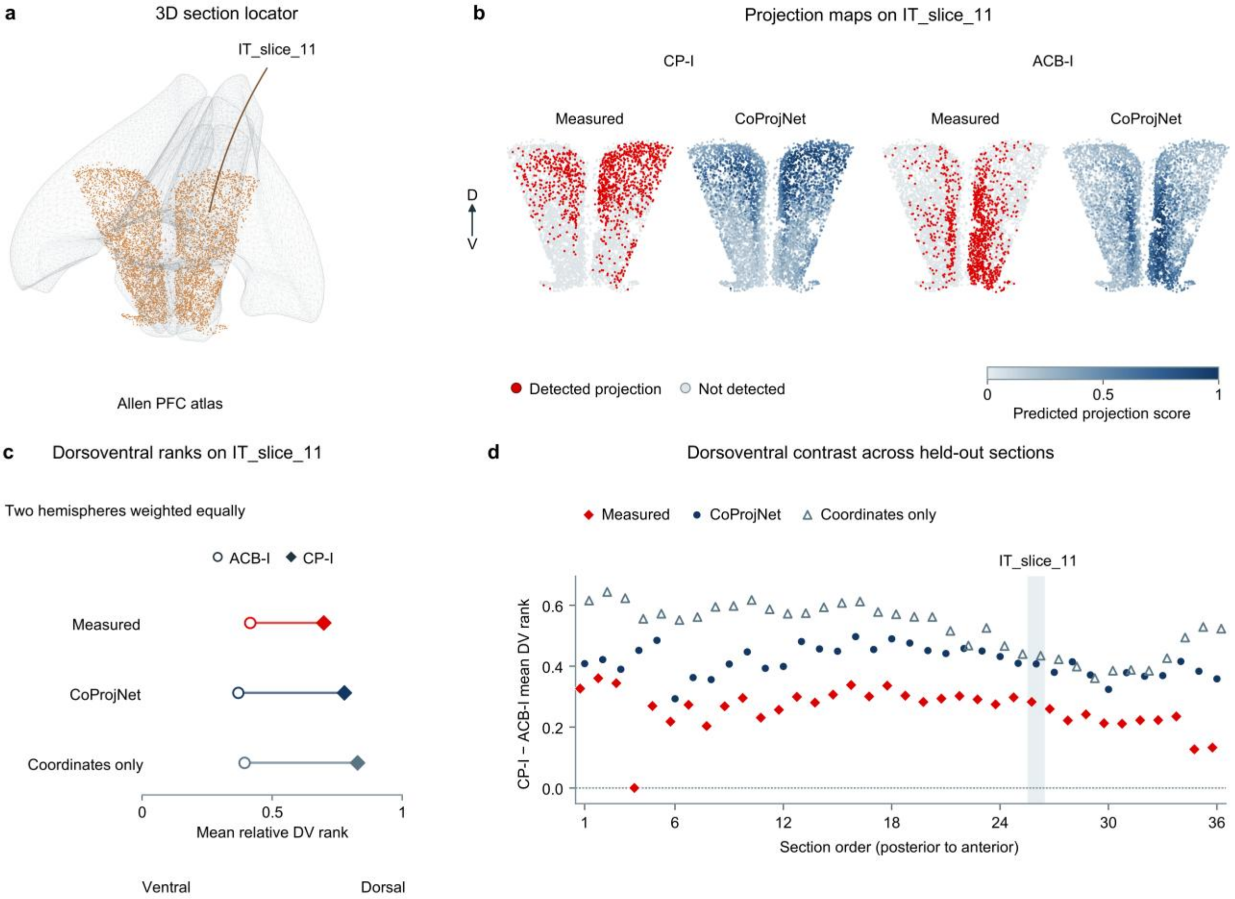



**Supplementary Fig. 8 Dorsoventral distributions of CP-I and ACB-I projection neurons. a,** Three-dimensional Allen PFC atlas view locating the cells in IT_slice_11 (orange). **b,** Detected projection labels and CoProjNet out-of-fold scores for CP-I and ACB-I in the same 5,659 cells on IT_slice_11. Red indicates a detected label, and light gray indicates no detected label. The blue scale shows the mean of three seed-specific scores per cell. D and V indicate dorsal and ventral, respectively. **c,** Mean relative dorsoventral (DV) ranks for ACB-I (open circles) and CP-I (filled diamonds) on IT_slice_11. Ranks run from ventral (0) to dorsal (1), and the two hemispheres were weighted equally. **d,** Difference in mean DV rank (CP-I minus ACB-I) across 36 held-out sections from a single mouse brain. Positive values indicate a more dorsal distribution for CP-I. The dashed line indicates zero, and the shaded band marks IT_slice_11. The analysis included 71 of 72 section–hemisphere strata, with eligible hemispheres weighted equally within each section. In **c** and **d**, the measured groups comprise cells with detected projection labels. The model groups comprise the top-scoring 10% of cells for each target within each section and hemisphere, ranked by their mean out-of-fold score.

### Supplementary Figure 9

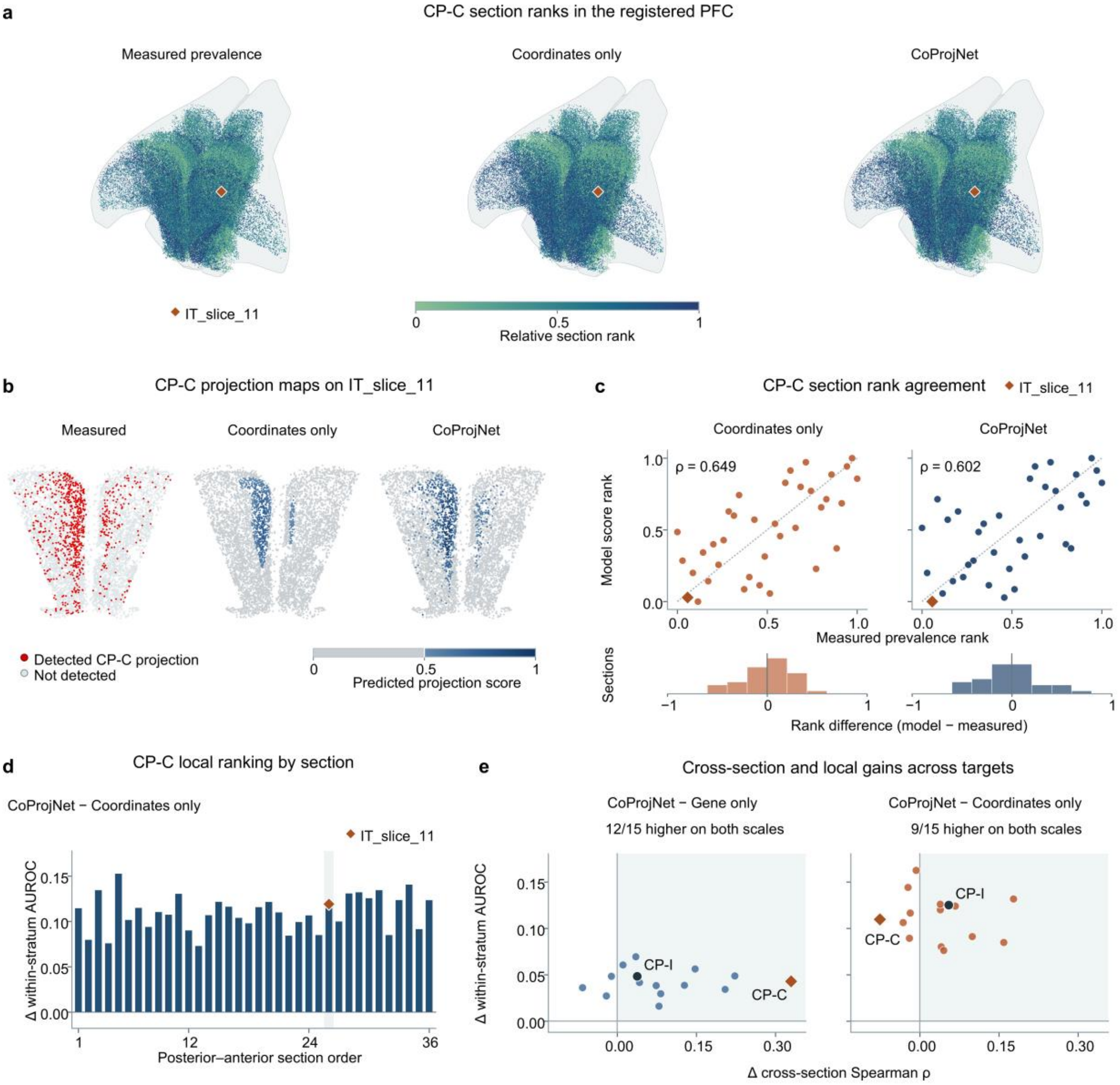


**Supplementary Fig. 9 Cross-section and within-stratum ranking of neuronal projections.** **a,** Relative ranks of the measured CP-C-positive fraction and mean model scores across 36 held-out prefrontal cortex (PFC) sections from a single mouse brain, shown in registered space. **b,** Detected CP-C labels and out-of-fold scores for the same 5,659 cells in IT_slice_11. Scores below 0.5 are shown in gray. **c,** Model score rank versus measured prevalence rank, with distributions of model-minus-measured rank differences below. Diamonds in **a** and **c** mark IT_slice_11. Ranks in **a** and **c** use scores averaged across three seeds. **d,** Section-wise differences in within-stratum area under the receiver operating characteristic curve (AUROC) between CoProjNet and the coordinates-only model. Strata were defined by section, PFC subregion and hemisphere. **e,** Differences in cross-section Spearman’s $\rho$ and within-stratum AUROC across 15 targets, calculated as CoProjNet minus each single-modality model using seed-wise summaries. Shading marks positive differences on both axes.

### Supplementary Figure 10

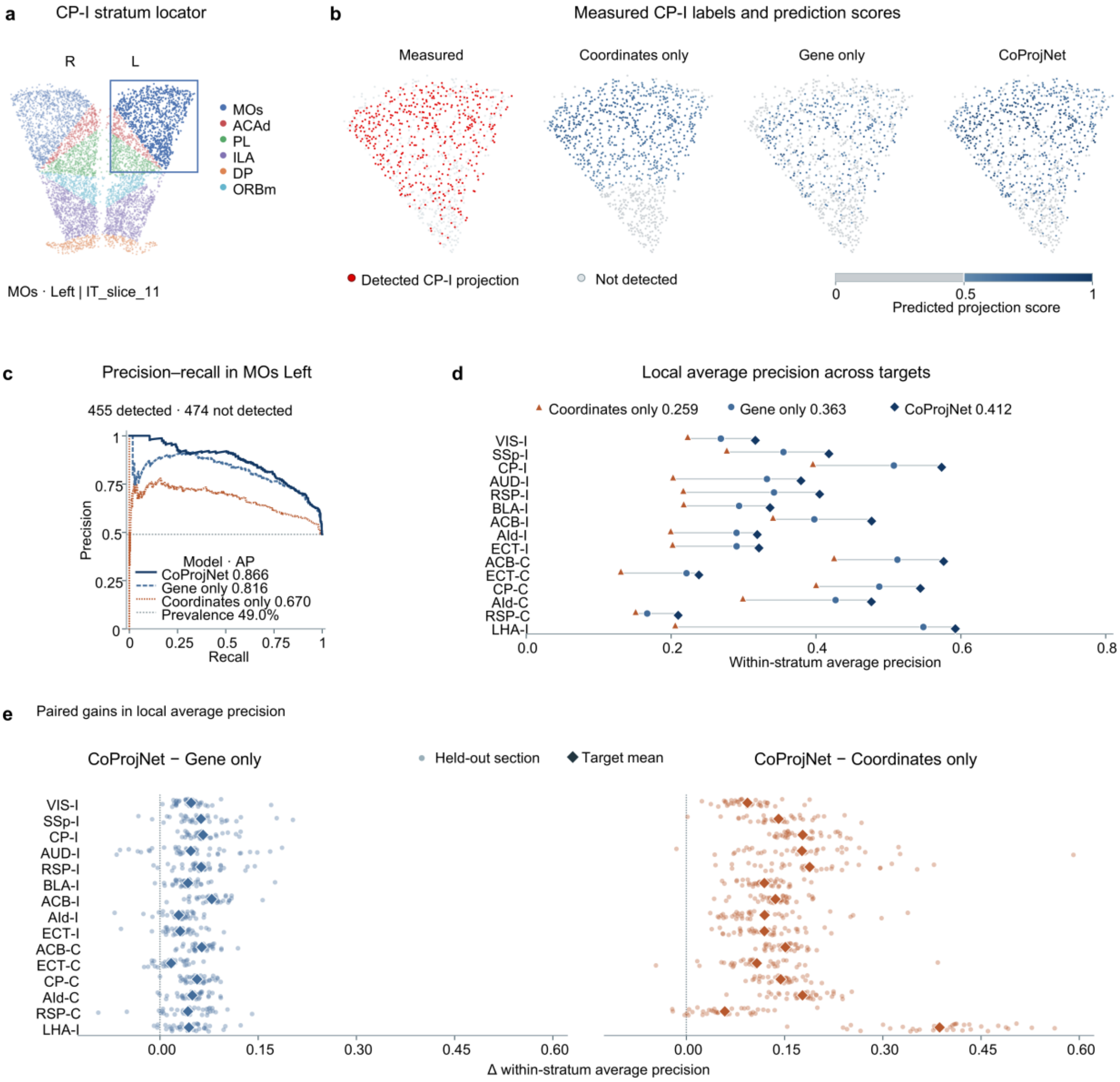


**Supplementary Fig. 10 Within-stratum average precision for projection prediction.** **a,** Location of the left MOs stratum in IT_slice_11. The box marks the field shown in **b**. **b,** Detected CP-I labels and out-of-fold scores from the three models for the same 929 cells. Scores below 0.5 are shown in gray. **c,** Precision–recall curves for the cells in **b**, using scores averaged across three seeds. The dotted line marks the observed positive fraction (455 of 929 cells, 49.0%). **d,** Within-stratum average precision (AP) across 15 targets. Seed-specific AP values were averaged within strata, then across eligible strata within each section and across sections within each target. **e,** Paired AP differences between CoProjNet and each single-modality model. Pale dots denote held-out sections from a single mouse brain, and diamonds denote target means.

### Supplementary Figure 11

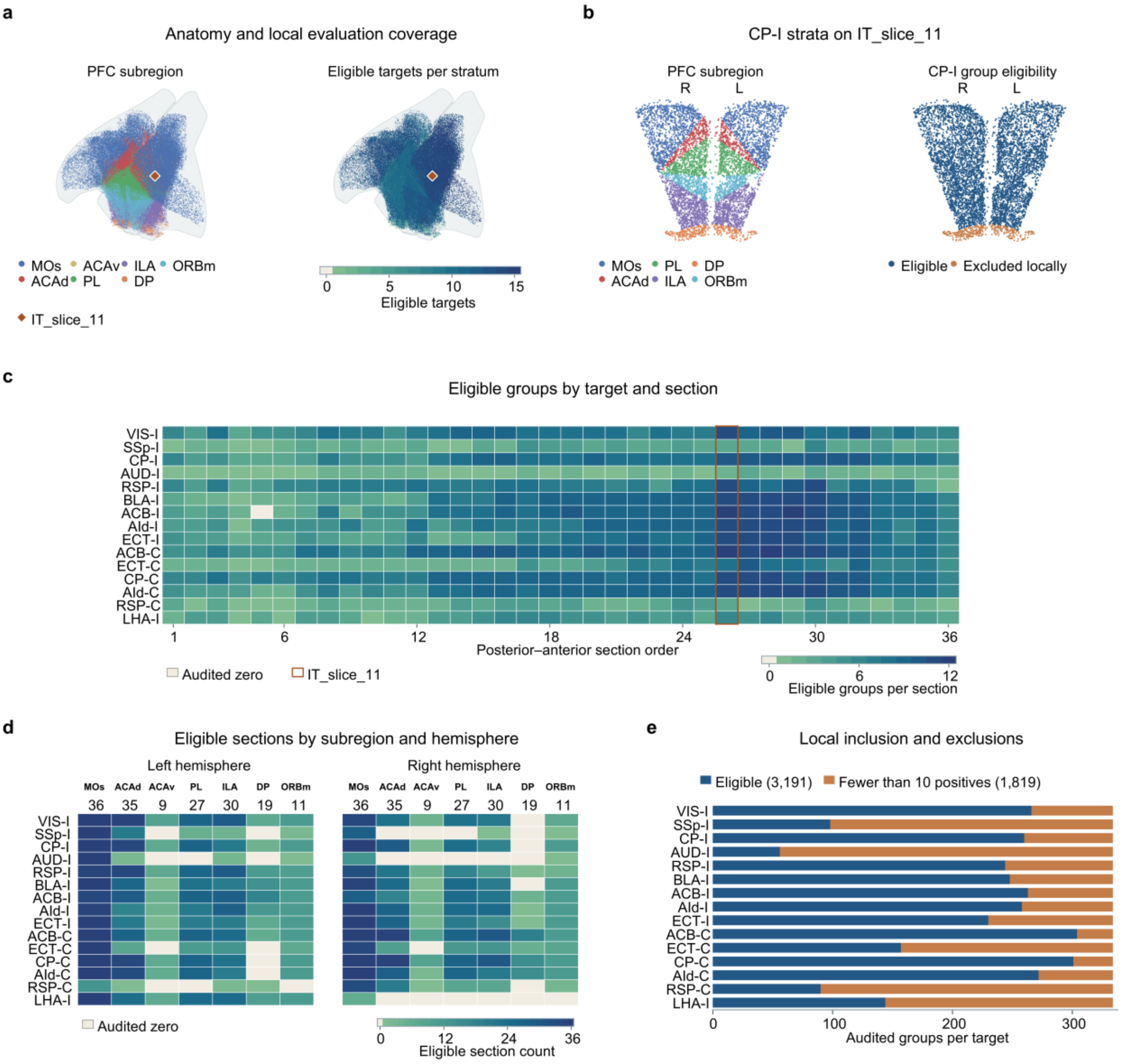



**Supplementary Fig. 11 Anatomical coverage of the matched within-stratum evaluation. a,** Registered PFC views colored by subregion or by the number of eligible projection targets per stratum, defined by section, subregion and hemisphere. The diamond marks IT_slice_11. **b,** Subregion and CP-I eligibility maps for IT_slice_11. Ten of 12 strata were eligible. **c,** Number of eligible strata per target and section, ordered from posterior to anterior. The outlined column marks IT_slice_11. **d,** Number of eligible sections per target, subregion and hemisphere. Numbers below the subregion labels indicate how many sections contained that subregion on the corresponding side. Pale cells in **c** and **d** denote audited zeros. **e,** Counts of eligible and excluded target–stratum combinations. Eligibility required at least 10 cells with detected labels and 10 without, with complete pairing across models and seeds. Of 5,010 combinations, 3,191 were eligible and 1,819 had fewer than 10 detected positives.

### Supplementary Figure 12

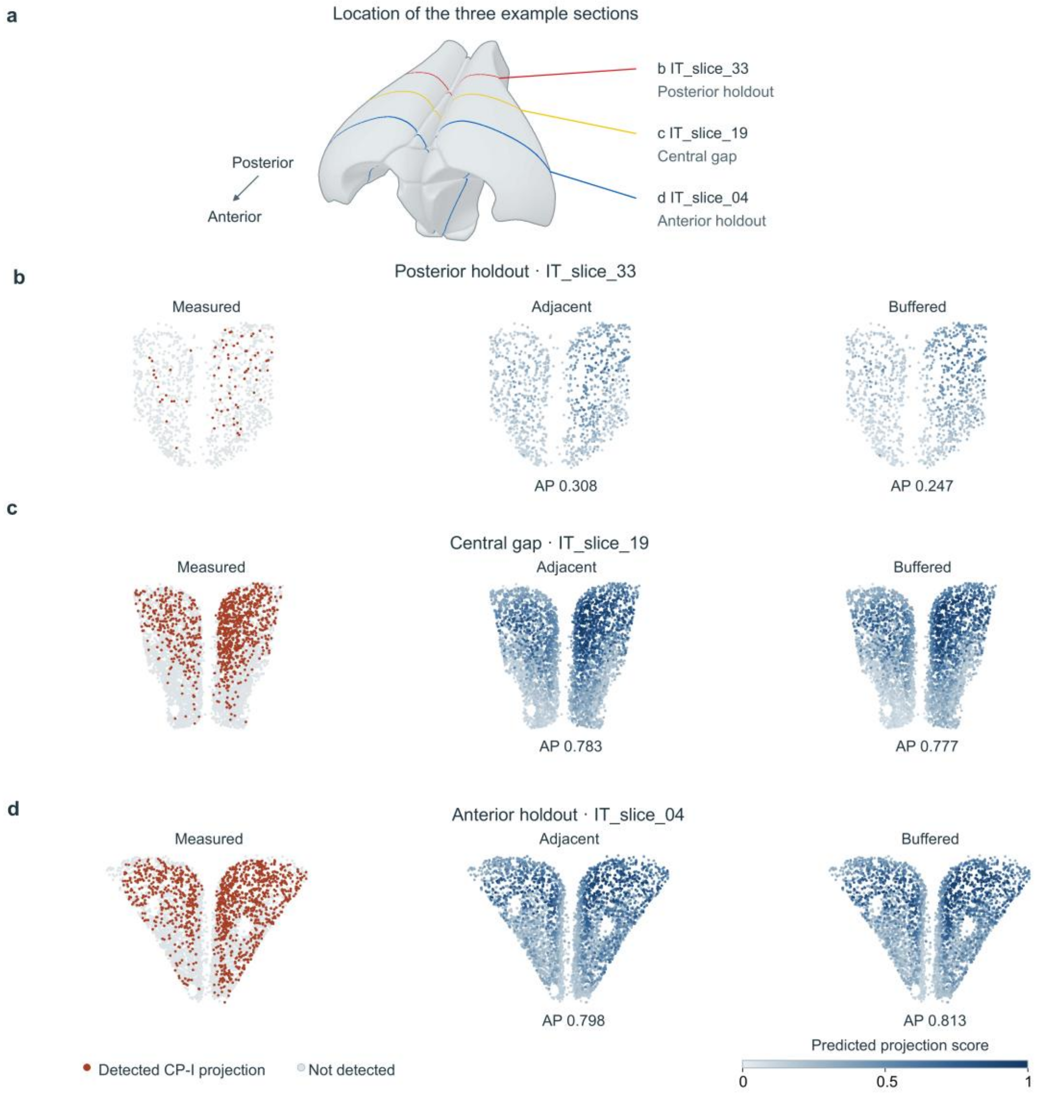


**Supplementary Fig. 12 CP-I projection maps under contiguous section holdout. a,** Locations of the example sections in the three-dimensional prefrontal cortex (PFC) atlas. The evaluable section nearest the center of each seven-section test block was selected. **b–d,** Measured CP-I projection labels and CoProjNet scores for the posterior (IT_slice_33), central (IT_slice_19) and anterior (IT_slice_04) sections, respectively. Maps within each row show the same cells. Red and gray indicate detected and undetected projections, respectively. Prediction scores were averaged across three training seeds and shown on a shared scale. Within-section average precision (AP) was calculated from the averaged scores. Adjacent and Buffered conditions used the same test and validation sections and 20 training sections each. Buffering replaced training sections immediately bordering the test block with more distant sections.

### Supplementary Figure 13

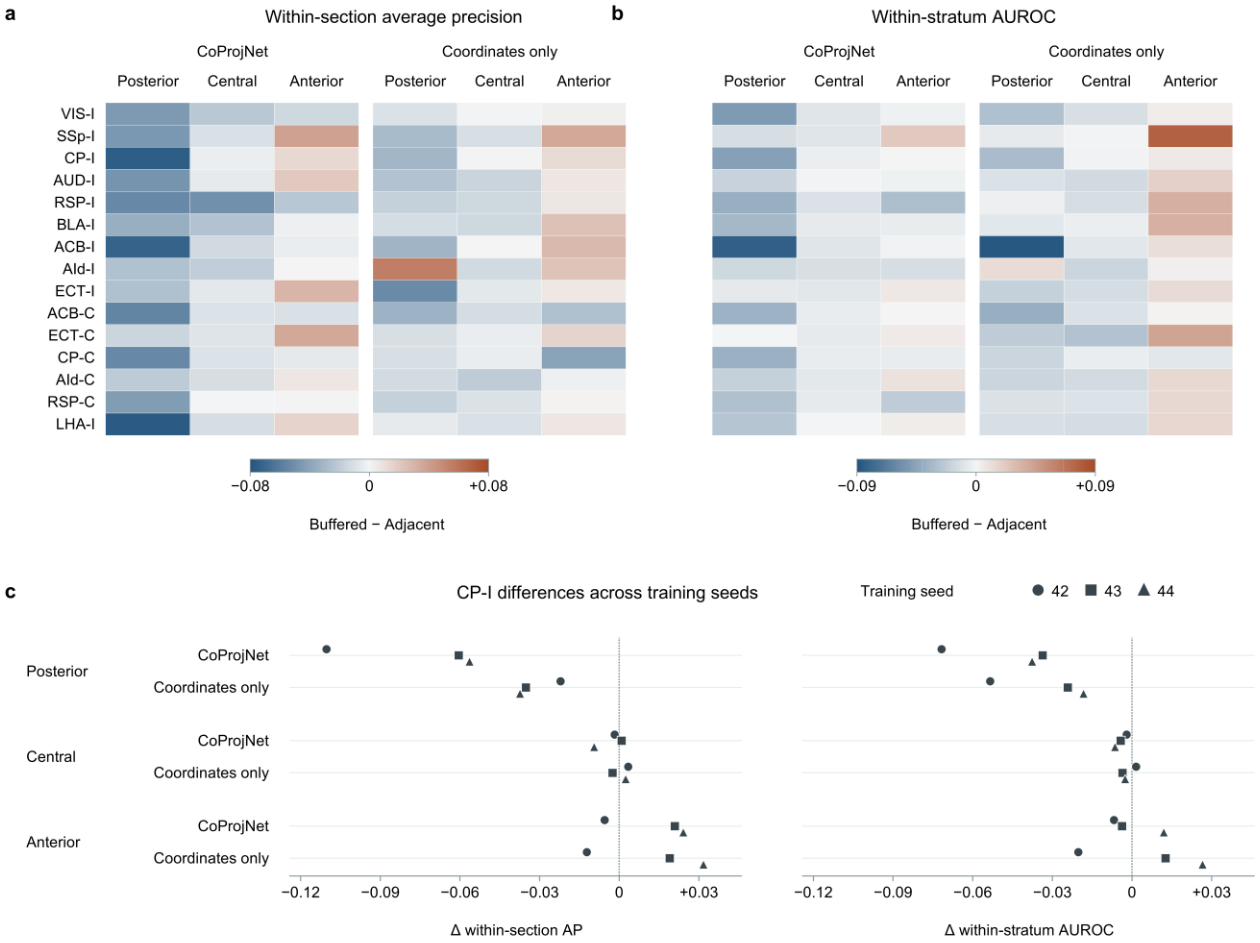


**Supplementary Fig. 13 Sensitivity to buffering across projection targets. a,b,** Changes in within-section average precision (AP) and within-stratum AUROC, respectively, for each of the 15 targets in the posterior, central and anterior test blocks. Changes are Buffered minus Adjacent for each model. Blue indicates a decrease and orange an increase. Each metric uses a zero-centered color scale shared by both models. AP was averaged across seeds and then sections. AUROC was averaged across seeds within each eligible stratum, across strata within sections and then across evaluable sections. Strata were defined by section, PFC subregion and hemisphere. Eligibility required at least 10 cells with a detected projection, at least 10 without a detected projection and complete matched predictions. **c,** Paired CP-I differences for training seeds 42, 43 and 44, shown as circles, squares and triangles, respectively. Dotted lines indicate no change.

### Supplementary Figure 14

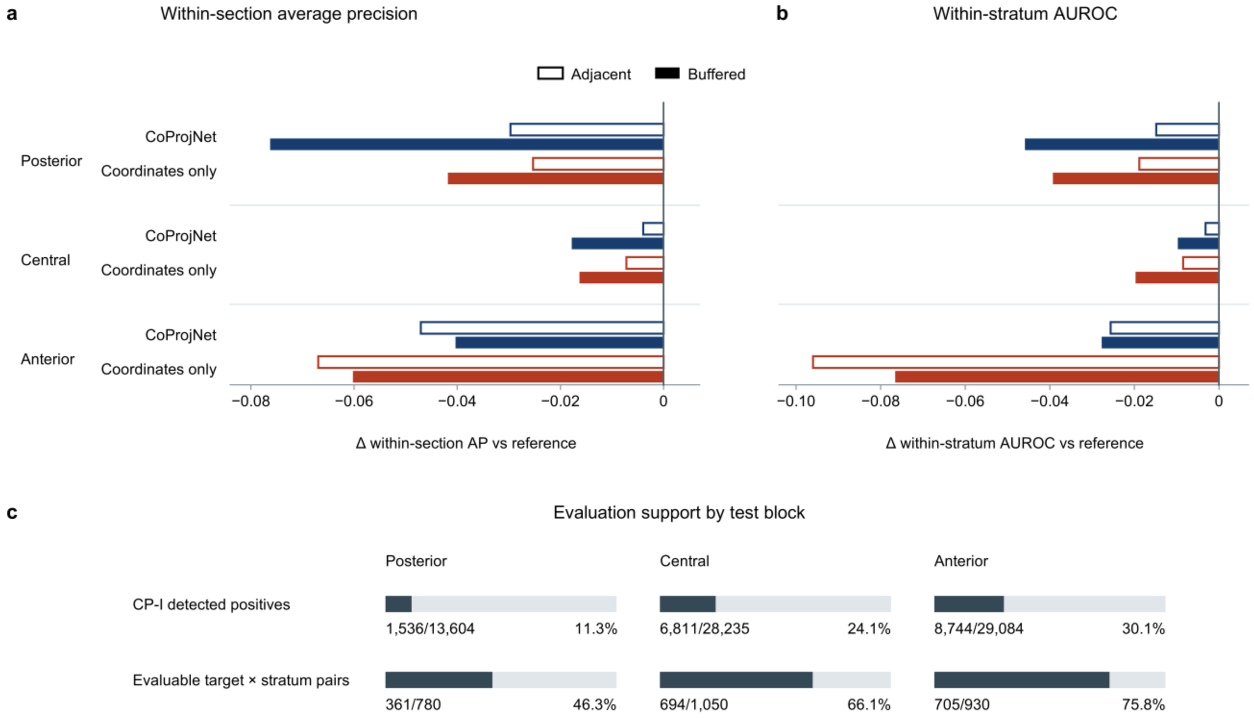



**Supplementary Fig. 14 Contiguous holdout relative to anteroposterior-stratified cross-validation.** **a,b,** Differences in within-section average precision (AP) and within-stratum AUROC, respectively, from each model’s own historical anteroposterior-stratified five-fold reference. Outlined and filled bars show Adjacent minus reference and Buffered minus reference, respectively. Each bar is the mean of 15 equally weighted target-level differences calculated on matched test cells. Training coverage and implementation differed between protocols, so these comparisons are descriptive. **c,** Fraction of all test cells with a detected CP-I projection (top) and fraction of audited target–stratum combinations eligible for local evaluation across all 15 targets (bottom). Strata were defined by section, PFC subregion and hemisphere. Counts and percentages are shown for each test block.

### Supplementary Figure 15

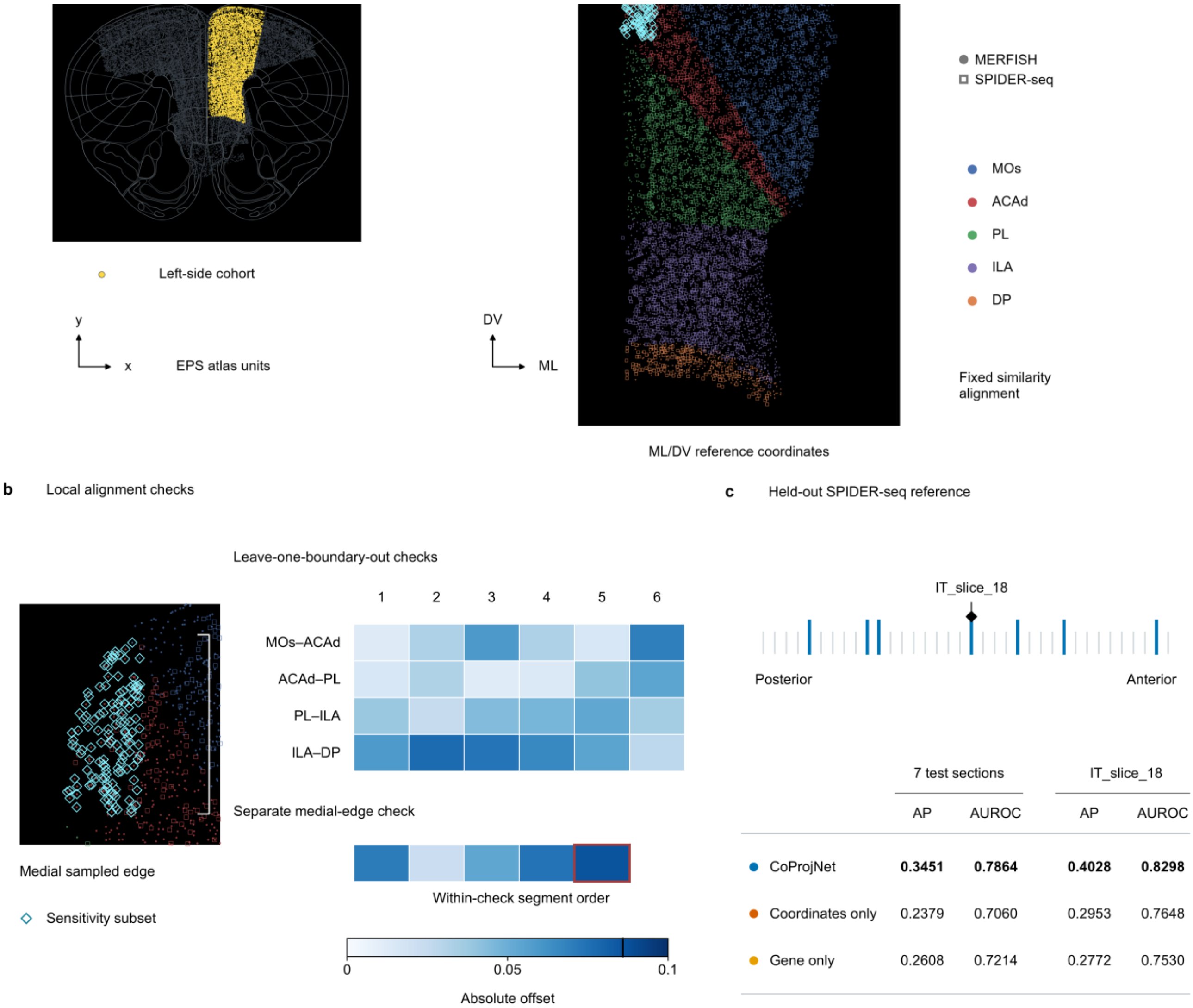



| | 7 test sections | | IT_slice_18 | |
| --- | --- | --- | --- | --- |
| | AP | AUROC | AP | AUROC |
| CoProjNet | **0.3451** | **0.7864** | **0.4028** | **0.8298** |
| Coordinates only | 0.2379 | 0.7060 | 0.2953 | 0.7648 |
| Gene only | 0.2608 | 0.7214 | 0.2772 | 0.7530 |

**Supplementary Fig. 15 Coordinate alignment and held-out reference evaluation. a,** MERFISH section 44 on Allen atlas plate 37 and its exploratory alignment to SPIDER-Seq section IT_slice_18. Dots and open squares denote MERFISH and SPIDER-Seq cells, respectively. Cyan diamonds mark the 135 MERFISH cells excluded in the edge-mask analysis. **b,** All 24 segments passed the leave-one-boundary-out checks. One segment exceeded the tolerance in the separate medial-edge check (outlined). **c,** Average precision (AP) and area under the receiver operating characteristic curve (AUROC), averaged across targets and seeds, for the seven held-out SPIDER-Seq sections and for IT_slice_18 alone.

### Supplementary Figure 16

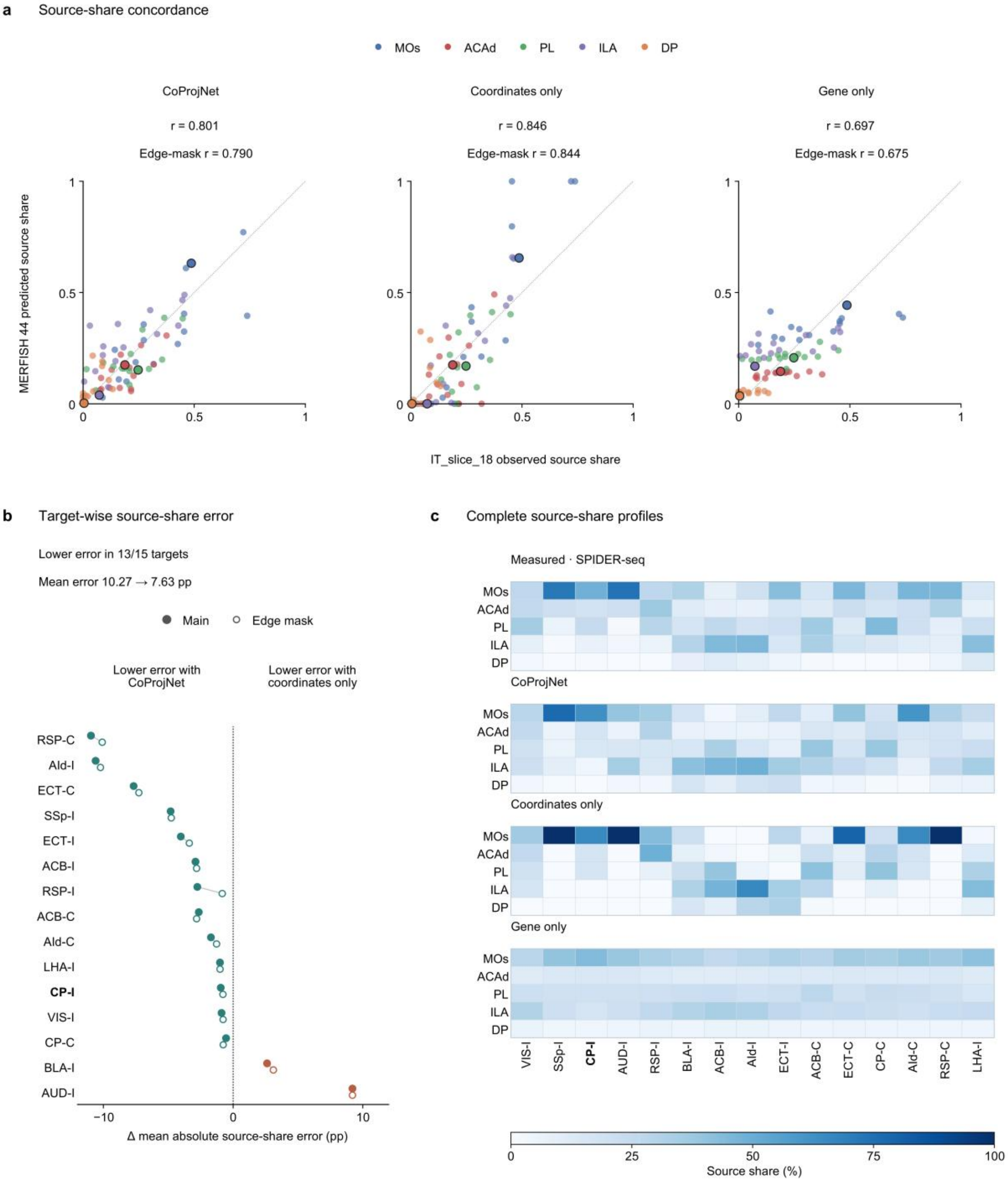



**Supplementary Fig. 16 Concordance and error in projection source shares.** **a,** Observed and predicted source shares across 75 subregion–target pairs. For each target, a source share is the fraction of positive cells contributed by a subregion among all positives across the five subregions. Outlined points mark CP-I. Edge-mask Pearson correlations exclude 135 MERFISH cells. **b,** Target-wise difference in mean absolute source-share error across the five subregions (CoProjNet minus coordinates only, in percentage points). Filled and open points denote the main and edge-mask analyses, respectively. **c,** Measured and predicted source-share profiles on a common 0–100% scale.

### Supplementary Figure 17

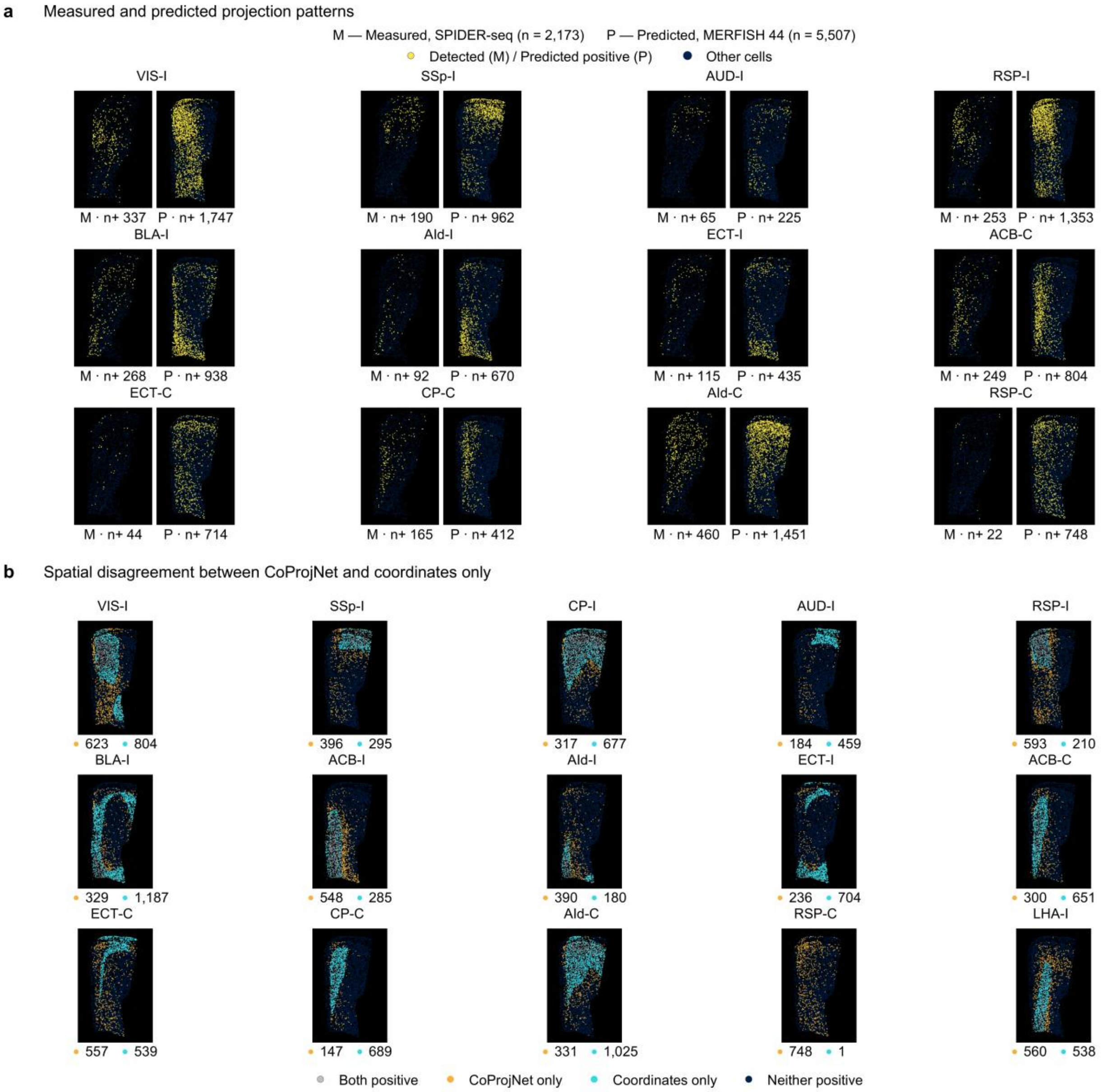


**Supplementary Fig. 17 Spatial projection patterns and model disagreement. a,** Measured projections in SPIDER-Seq IT_slice_18 (M, 2,173 cells) and CoProjNet predictions in MERFISH section 44 (P, 5,507 cells) for the 12 targets not shown in Fig. 4i. Yellow marks detected or predicted-positive cells, and (n+) gives their counts. **b,** Predictions from CoProjNet and the coordinates-only model for all 15 targets in the same MERFISH cells. Gray marks shared positives, orange and cyan mark model-exclusive positives, and dark blue marks cells called positive by neither model. Counts below the maps report model-exclusive positives. These maps show disagreement between models, not prediction errors.

### Supplementary Figure 18

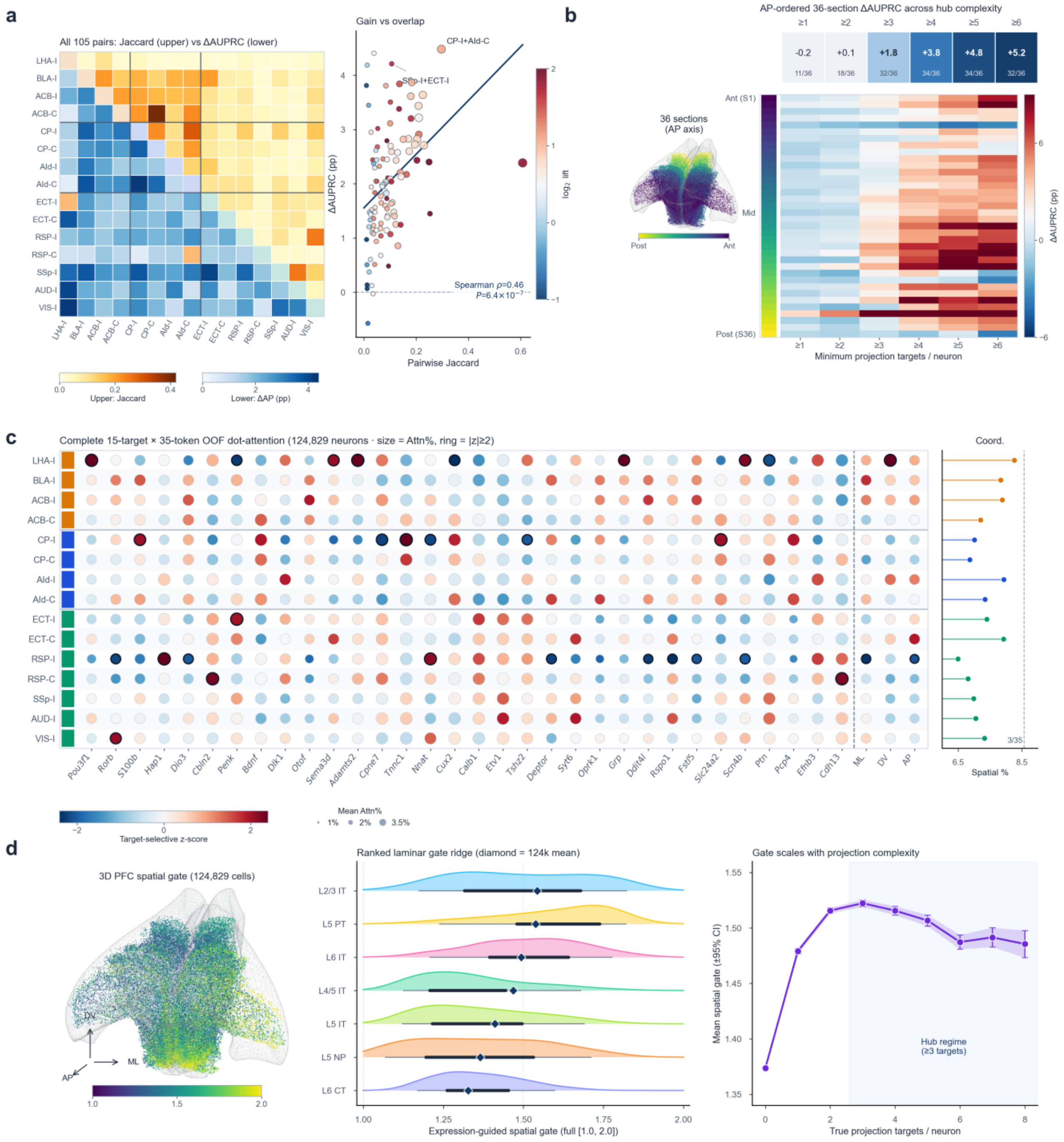


**Supplementary Fig. 18 Pairwise co-projection performance, spatial hub recovery and model attention diagnostics. a,** Jaccard overlap (upper triangle) and ΔAUPRC (lower triangle) for all 105 projection-target pairs, with pairwise ΔAUPRC plotted against overlap and colored by co-projection lift. **b,** Anteroposterior map of the 36 PFC sections and section-wise ΔAUPRC for neurons projecting to at least 1–6 targets. **c,** Complete OOF attention matrix for 15 targets and 35 tokens (32 genes and three coordinates); dot size indicates mean attention, color indicates target-selective z-score, and outlined dots mark $|z| \geq 2$. The right panel summarizes attention assigned to spatial coordinates; the uniform reference is 3/35 (8.57%). **d,** Three-dimensional spatial gate map, distributions across cortical layers and mean gate values by observed projection-target count.

### Supplementary Figure 19

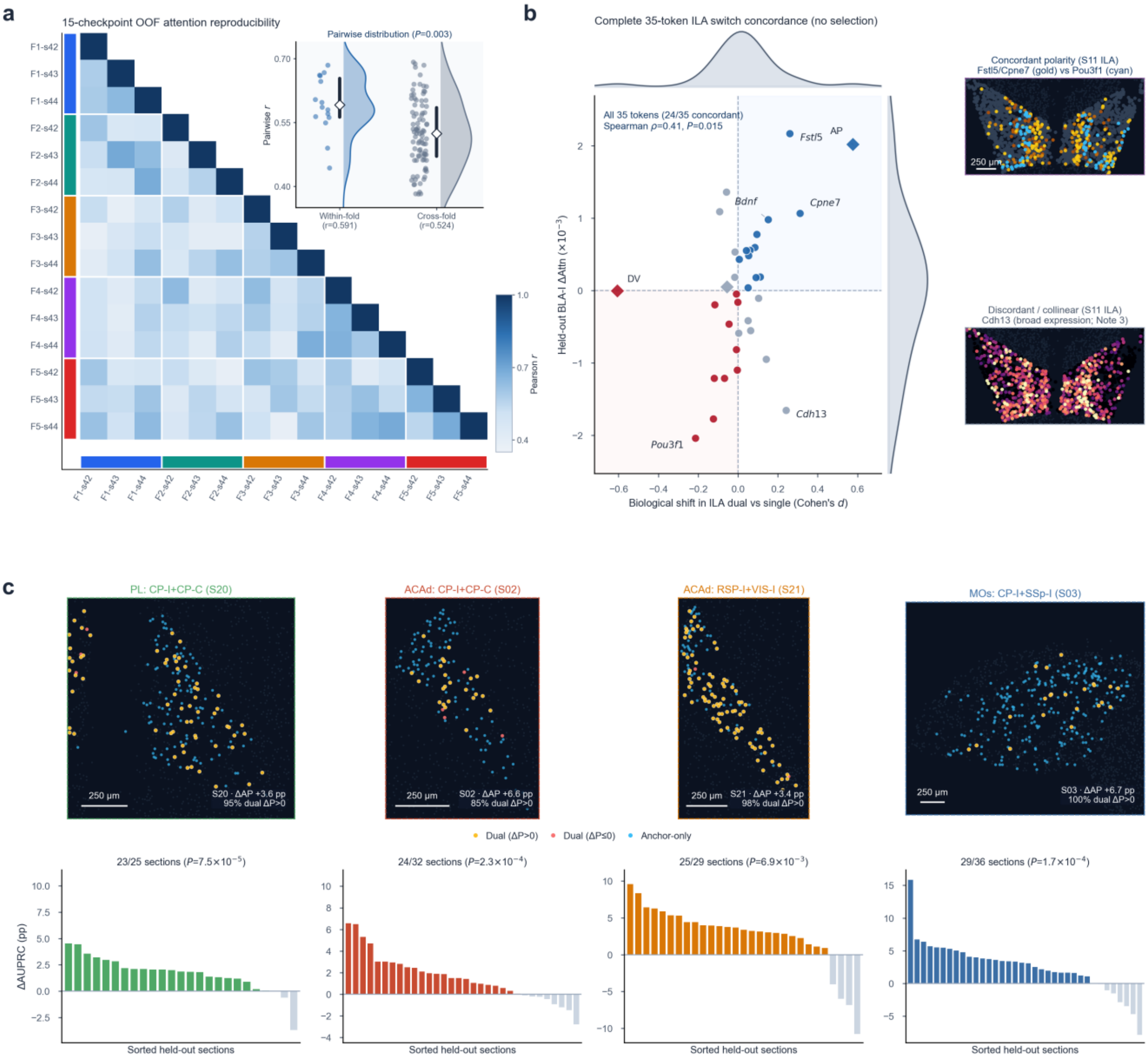


**Supplementary Fig. 19 Attention reproducibility and replication of within-subregion projection contrasts.** **a,** Pairwise correlations of target-selective attention profiles across 15 fold–seed checkpoints (five folds × three seeds), with within-fold and between-fold distributions (two-sided Mann–Whitney $P = 0.003$). **b,** Association between gene-expression differences (Cohen's d) and BLA-I attention shifts for ILA BLA-I+ACB-I versus ACB-I-only neurons, evaluated across all 35 tokens without feature selection (24/35 concordant; Spearman $\rho = 0.41$, $P = 0.015$). Insets show representative spatial expression patterns of Fstl5, Cpne7, Pou3f1 and Cdh13. **c,** Spatial maps and section-wise ΔAUPRC for four additional contrasts: PL CP-I+CP-C, ACAd CP-I+CP-C, ACAd RSP-I+VIS-I and MOs CP-I+SSp-I. Colors distinguish anchor-only neurons from dual projectors with positive or nonpositive prediction gains.

### Supplementary Figure 20

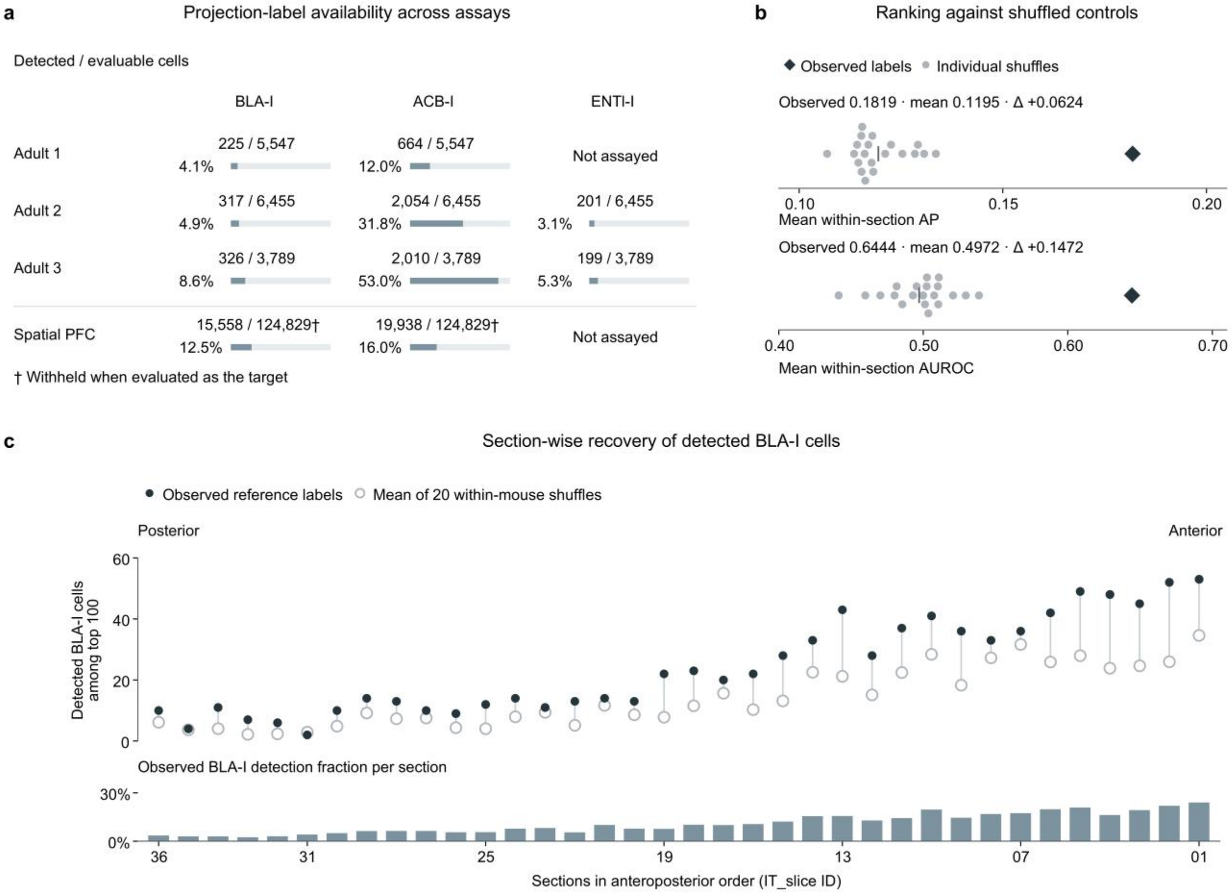


**Supplementary Fig. 20 Projection-label coverage and reference-to-spatial transfer. a,** Availability of BLA-I, ACB-I and ENTl-I projection labels across three dissociated reference mice and spatial PFC data. Values indicate detected/evaluable cells, with bars sharing a 0–60% scale. “Not assayed” denotes unavailable measurements rather than negative labels. **b,** Mean within-section AP and AUROC of a reference-only logistic model trained on 32 shared RNA features, compared with 20 within-mouse label-shuffled controls. Diamonds indicate observed-label performance and gray dots represent individual shuffles. Metrics are averaged equally across 36 sections. **c,** BLA-I detections among the top 100 candidates per section for the observed-label model (filled circles) and shuffle mean (open circles), ordered from posterior to anterior. Lower bars show section-specific BLA-I detection fractions. Spatial target labels were withheld until predictions were frozen.

### Supplementary Figure 21

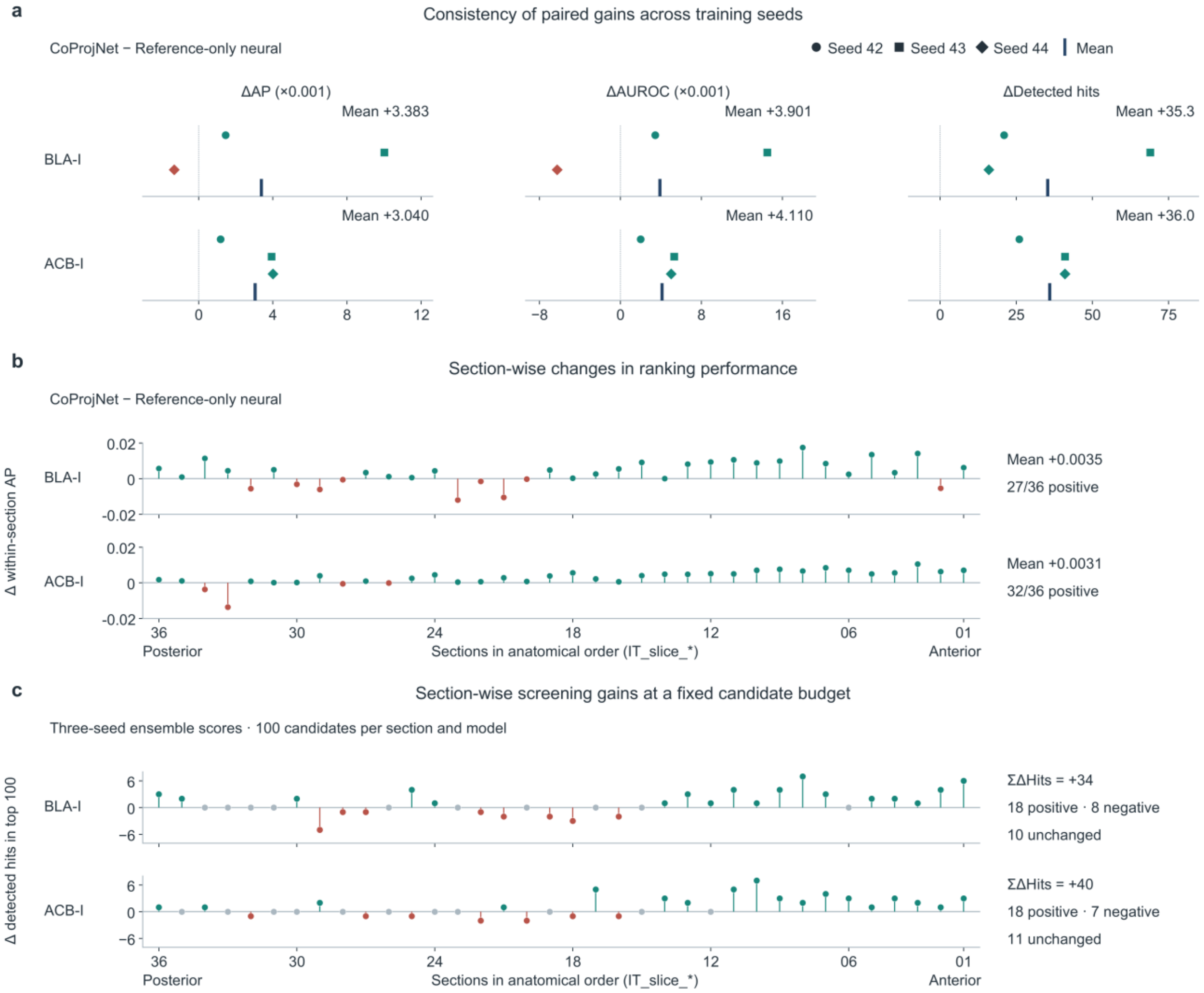



**Supplementary Fig. 21 Seed-wise and section-wise variability in hidden-target prediction. a,** Joint CoProjNet minus Reference-only neural differences in average precision (AP), AUROC and detected hits across three paired training seeds (42–44). Symbols identify seeds and vertical ticks indicate means; ΔAP and ΔAUROC are scaled by 1,000. **b,** Section-wise AP differences from three-seed score ensembles across 36 anatomically ordered sections. Improvements occurred in 27/36 BLA-I and 32/36 ACB-I sections. **c,** Section-wise changes in detected hits among the top 100 candidates, yielding net gains of 34 and 40, respectively. Colors indicate positive, negative and unchanged differences. Panel a averages seed-level metrics, whereas b–c evaluate ensemble scores. Hidden spatial target labels were used only for evaluation.

### Supplementary Figure 22

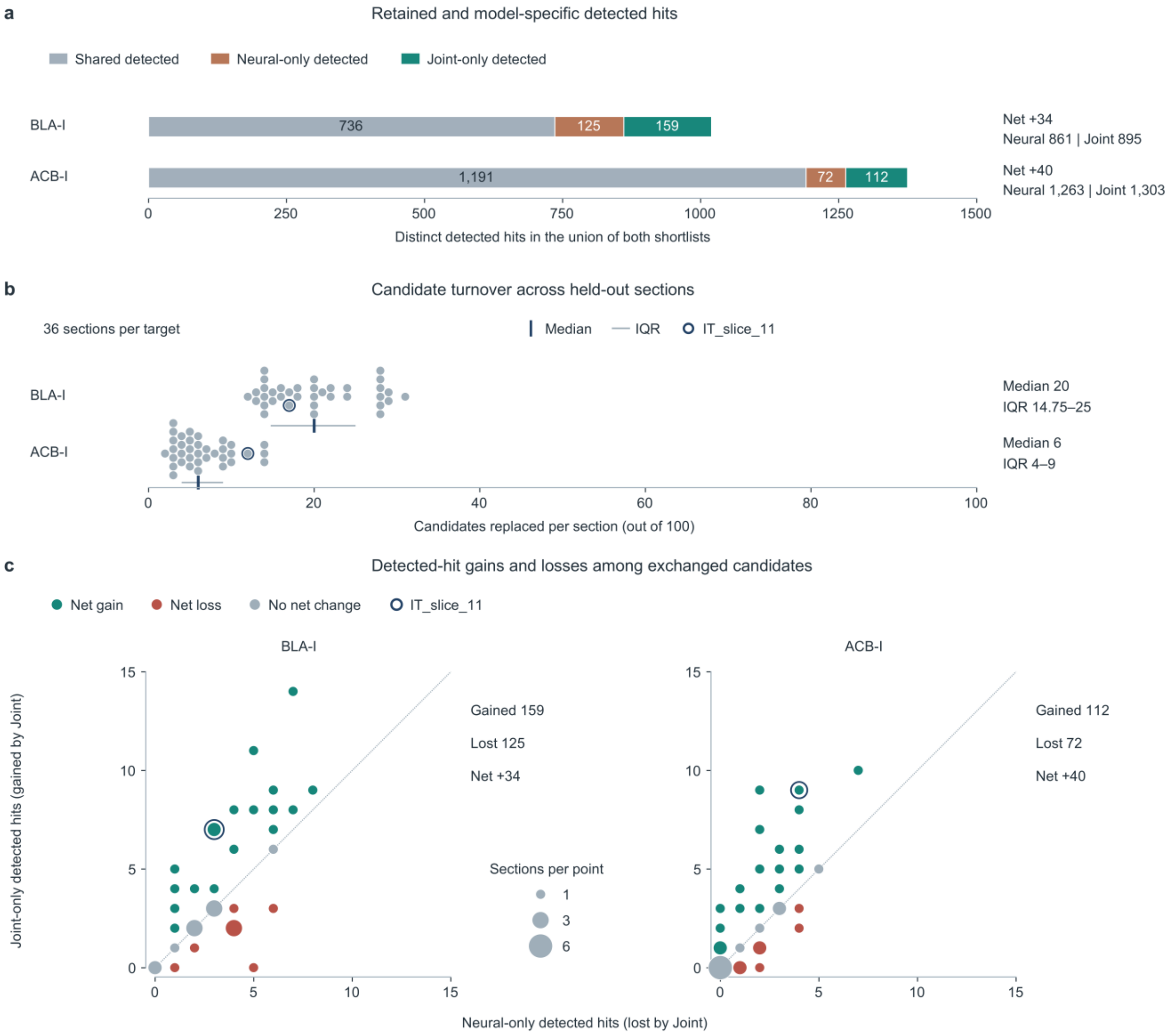



**Supplementary Fig. 22 Candidate retention, turnover and detected-hit exchange. a,** Experimentally detected cells shared by Reference-only neural and Joint CoProjNet or unique to either shortlist. BLA-I gained 159 Joint-only detections while losing 125 neural-only detections; ACB-I gained 112 while losing 72. Shared detections are counted once. **b,** Numbers of candidates replaced per section (100 candidates per model; 36 sections per target), with median and interquartile range indicated. Outlined points highlight IT_slice_11. **c,** Joint-only gained versus neural-only lost detections across sections. The diagonal indicates equal gains and losses; colors denote net gain, loss or no change, and point size represents coincident sections. All panels use frozen three-seed ensemble scores.

### Supplementary Figure 23

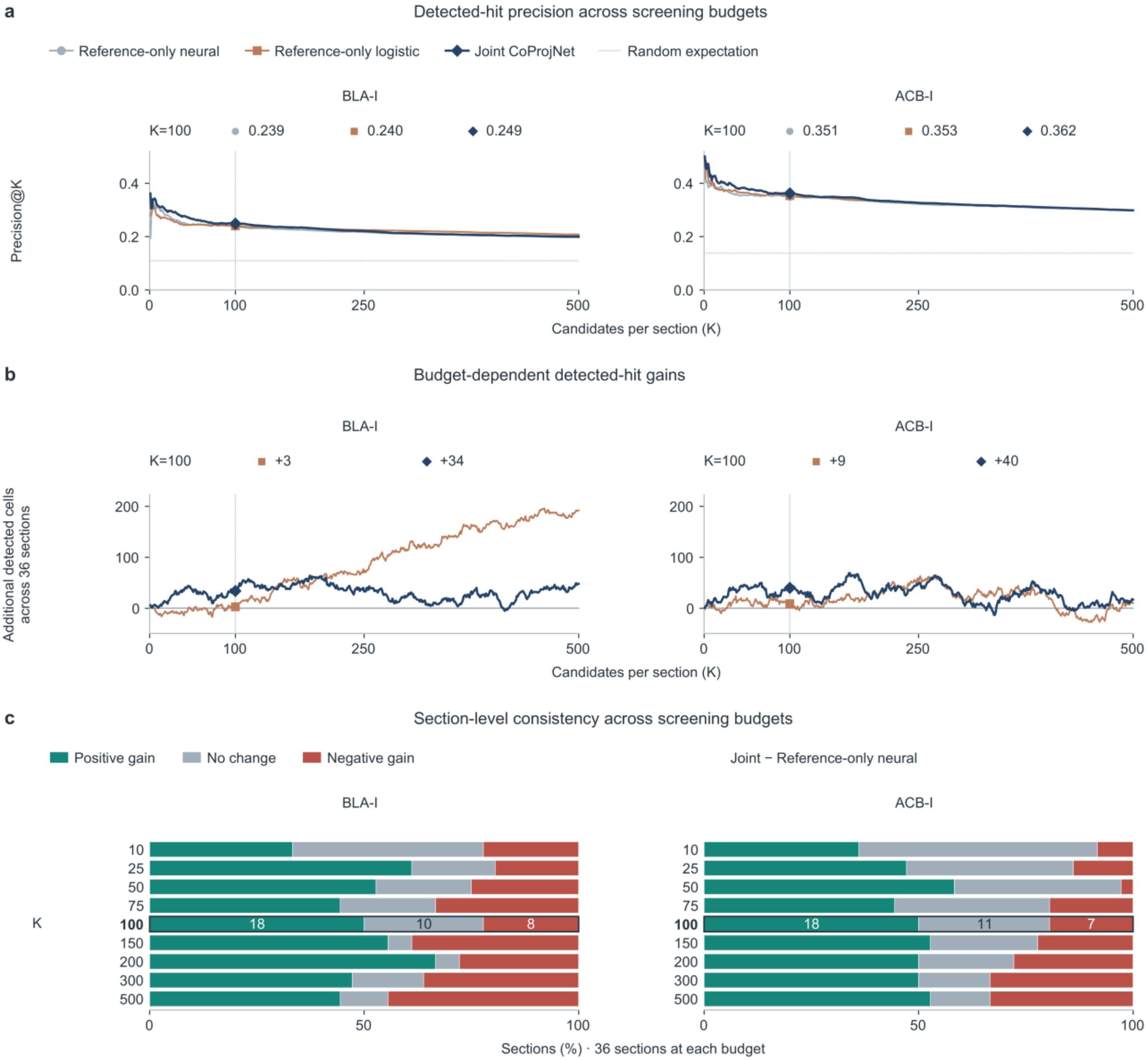


**Supplementary Fig. 23 Screening-budget sensitivity of hidden-target prediction.** **a,** Mean section-wise Precision@K for Reference-only neural, Reference-only logistic and Joint CoProjNet across 36 sections, evaluated over $K = 1–500$. Horizontal references indicate section-averaged observed detection fractions, representing random-selection expectations. **b,** Additional detected hits relative to Reference-only neural across screening budgets. At the prespecified $K = 100$, Joint CoProjNet gained 34 BLA-I and 40 ACB-I detections, compared with 3 and 9 for logistic regression. **c,** Percentages of sections showing positive, unchanged or negative Joint-minus-neural detected-hit differences across nine screening budgets. Outlined bars mark $K = 100$. All evaluations use frozen predictions without model refitting.

### Supplementary Figure 24

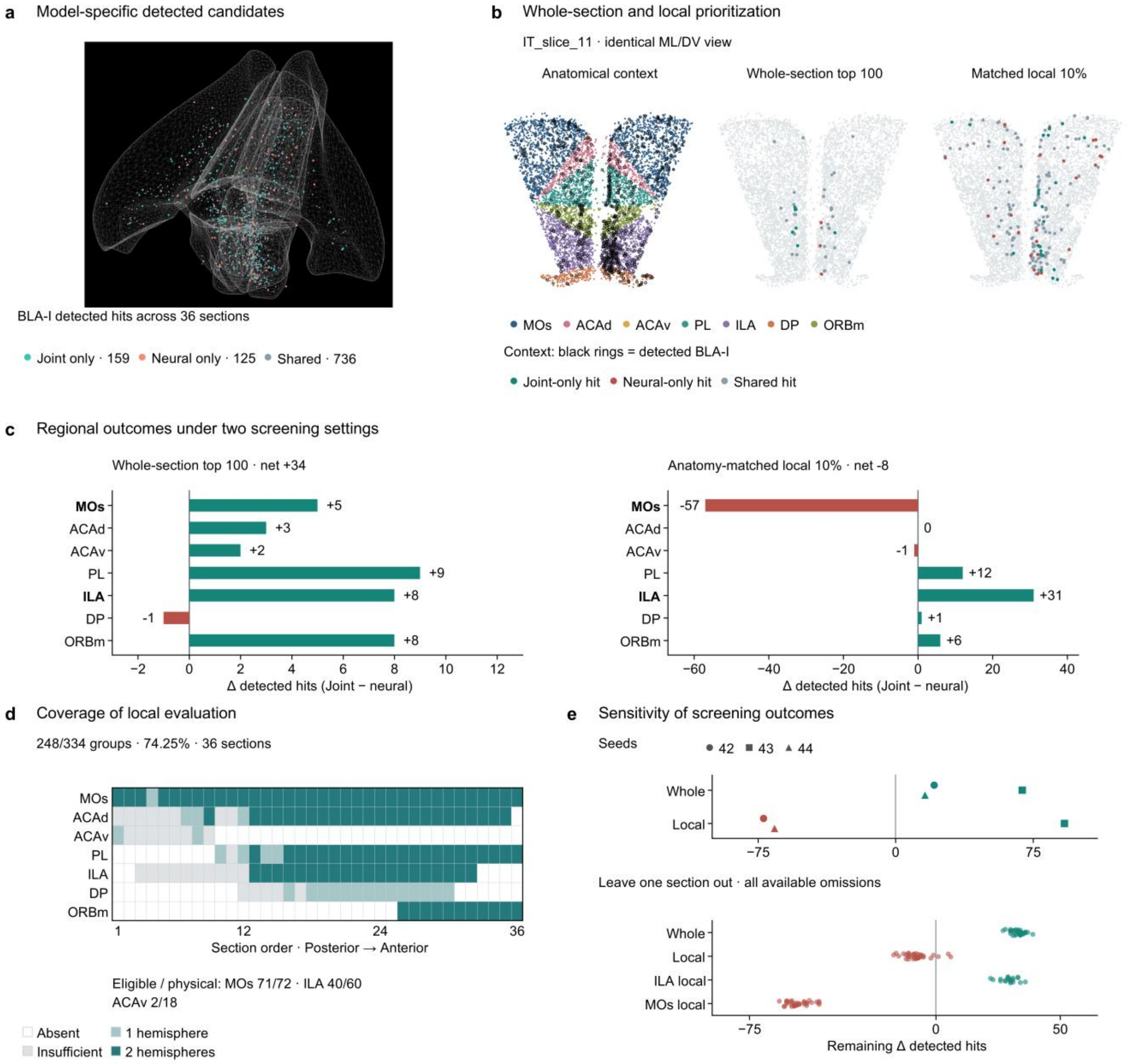



**Supplementary Fig. 24 Anatomical dependence of hidden-target prioritization.** **a,** Three-dimensional distribution of shared and model-specific BLA-I detections across 36 PFC sections. **b,** Anatomical context and detected-hit distributions under whole-section top-100 and anatomy-matched local top-10% screening in IT_slice_11. Black rings indicate observed BLA-I detections. **c,** Regional differences in detected hits between Joint CoProjNet and Reference-only neural under the two screening settings. **d,** Anatomical coverage of local evaluation, with strata defined by section, PFC subregion and hemisphere. Colors indicate regional presence and the number of eligible hemispheres. **e,** Sensitivity of detected-hit differences to training seeds and individual section omission, including local outcomes for ILA and MOs. Positive values favor Joint CoProjNet.

### Supplementary Figure 25

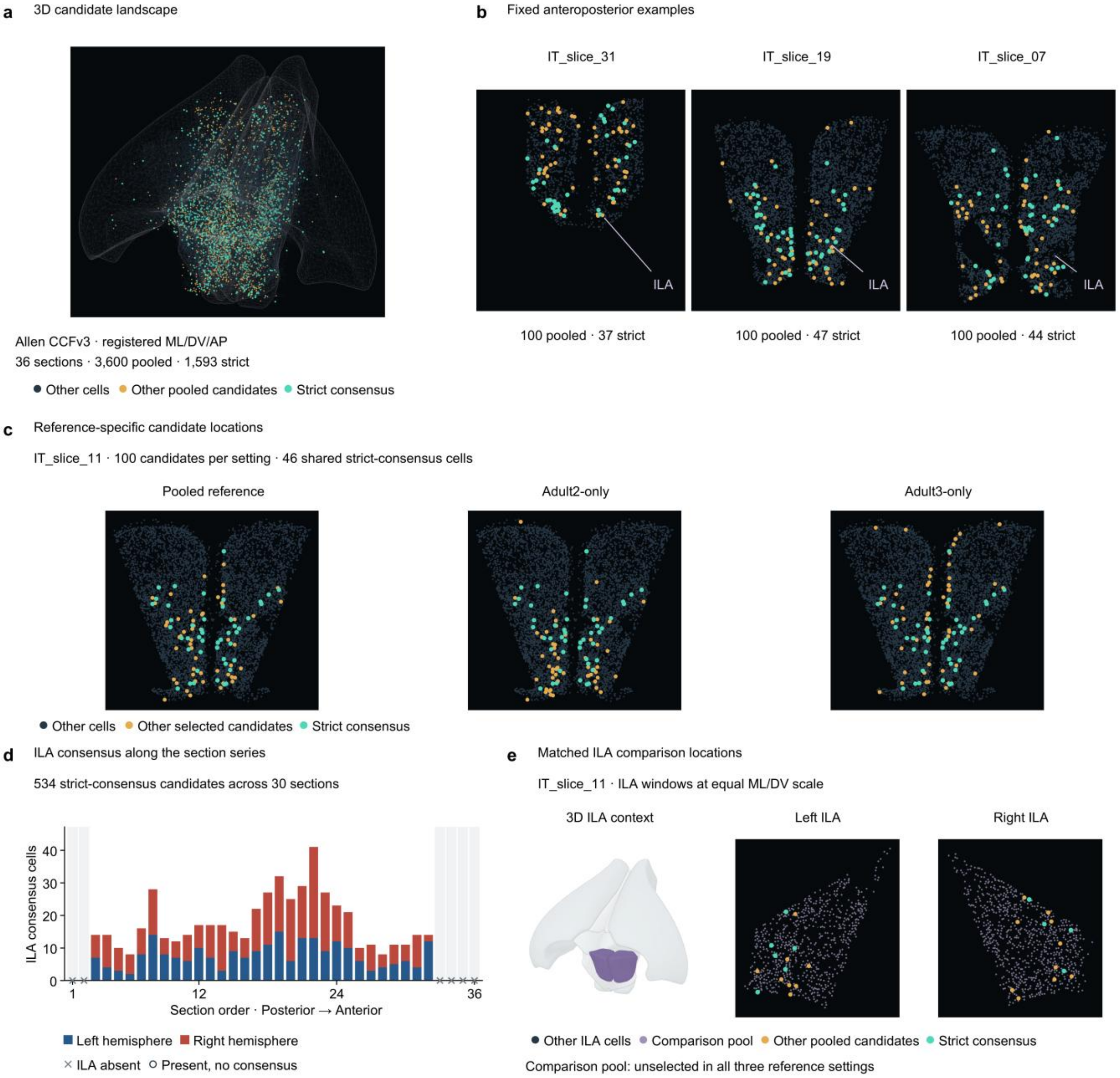


**Supplementary Fig. 25 Spatial landscape and anatomical localization of ENTl-I candidates. a,** Three-dimensional distribution of Joint CoProjNet candidates across 36 prefrontal cortex (PFC) sections in Allen CCFv3 space. **b,** Candidate distributions in three prespecified anteroposterior sections, with ILA locations indicated. **c,** Top-100 candidates from pooled, Adult2-only and Adult3-only references on IT_slice_11, highlighting the same 46 strict-consensus cells. **d,** Hemisphere-specific strict-consensus counts across sections, with 534 candidates spanning all 30 sections containing annotated ILA cells. Crosses indicate ILA absence. **e,** Three-dimensional ILA localization and bilateral ILA windows showing candidates and anatomically matched comparison cells unselected by all three reference settings. Strict consensus requires shared top-100 membership, seed-level support and nonconstant rankings. ENTl-I was not measured in the spatial assay; all maps represent predicted candidate locations.

### Supplementary Figure 26

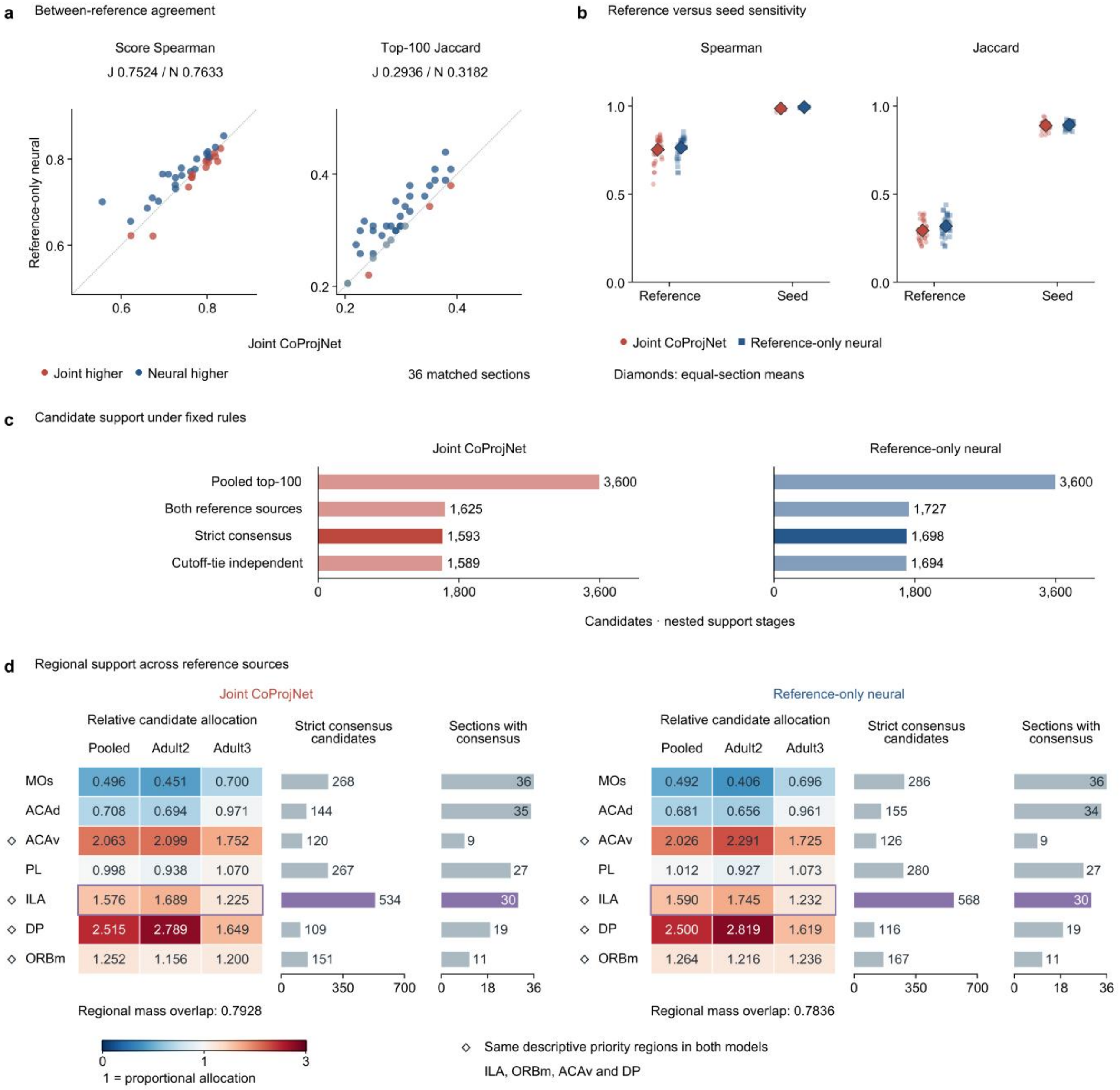



**Supplementary Fig. 26 Reference-source sensitivity and consensus support for ENTl-I candidates.** **a,** Section-wise agreement between Adult2-only and Adult3-only predictions, measured by score Spearman correlation and top-100 Jaccard similarity. Each point pairs Joint CoProjNet and Reference-only neural on the same section. **b,** Agreement across reference sources and training seeds. Diamonds indicate equal-section means. **c,** Nested candidate sets under progressively stricter support criteria, from pooled top-100 shortlists to cutoff-tie-independent consensus. **d,** Relative candidate allocation across seven PFC subregions, normalized by regional cell representation, alongside strict-consensus counts and section coverage. Violet highlights ILA, and diamonds indicate regions meeting the prespecified descriptive priority criteria. Regional mass overlap measures agreement in regional candidate composition between single-animal references. All comparisons assess candidate stability rather than spatial prediction accuracy, as ENTl-I was unmeasured in the spatial assay.

### Supplementary Figure 27

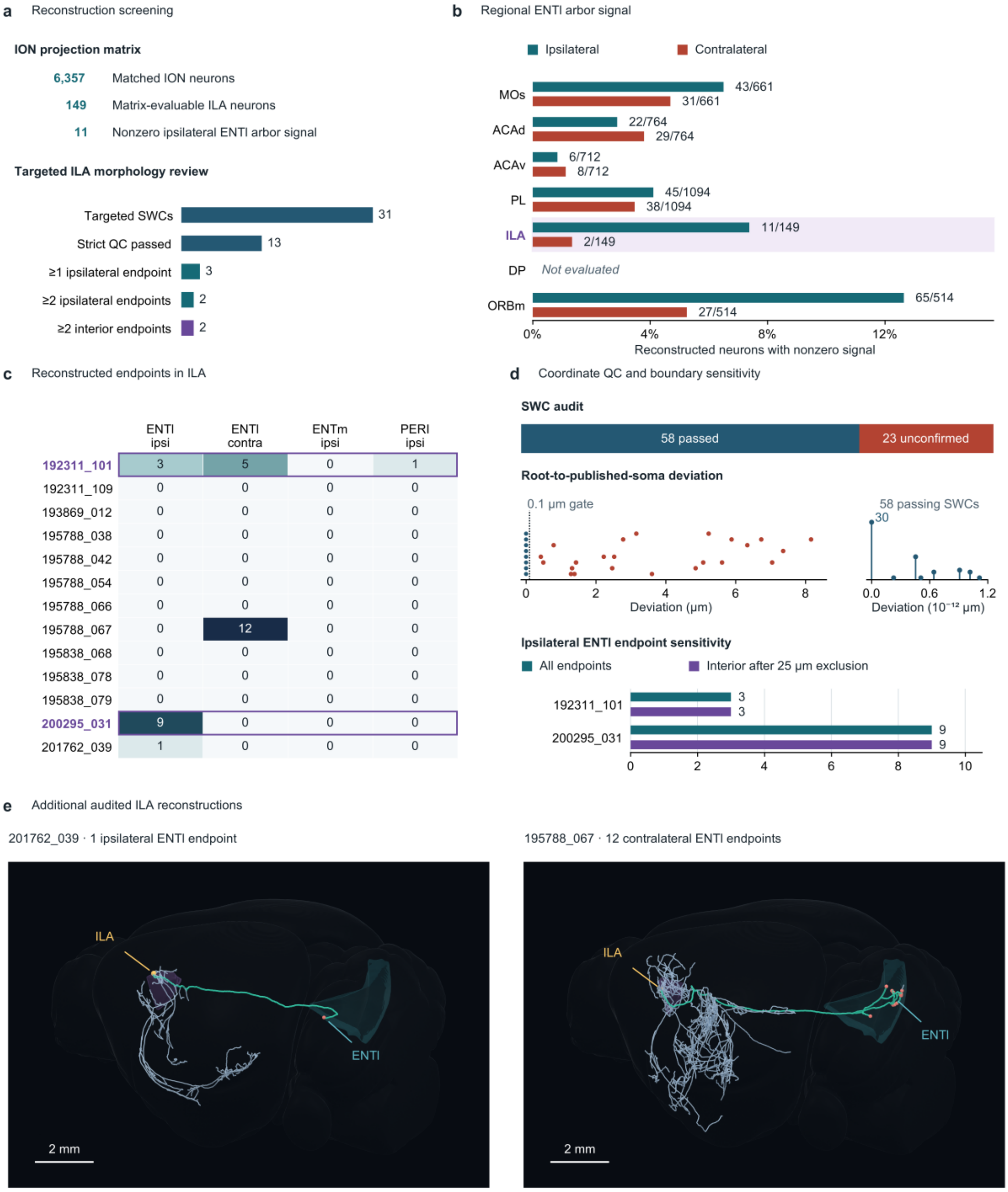



**Supplementary Fig. 27 External reconstruction screening and morphological quality control for ILA-to-ENTl projections.** **a,** ION projection-matrix screening and targeted morphology review of infralimbic area (ILA) neurons. **b,** Proportions of matrix-evaluable neurons with nonzero ipsilateral or contralateral ENTl axonal arbor length across PFC subregions. **c,** Region- and hemisphere-specific endpoint counts for 13 ILA reconstructions passing strict quality control (QC). Violet outlines indicate the two examples in Fig. 6i. **d,** Root-to-soma coordinate consistency across 81 reconstructions and endpoint sensitivity to exclusion of a 25 μm atlas boundary band. **e,** Additional ILA reconstructions with one ipsilateral boundary-band endpoint and 12 contralateral ENTl endpoints, respectively. Scale bars, 2 mm. Reconstructed endpoints do not establish synaptic identity (*3*, *16*, *17*).

### Supplementary Figure 28

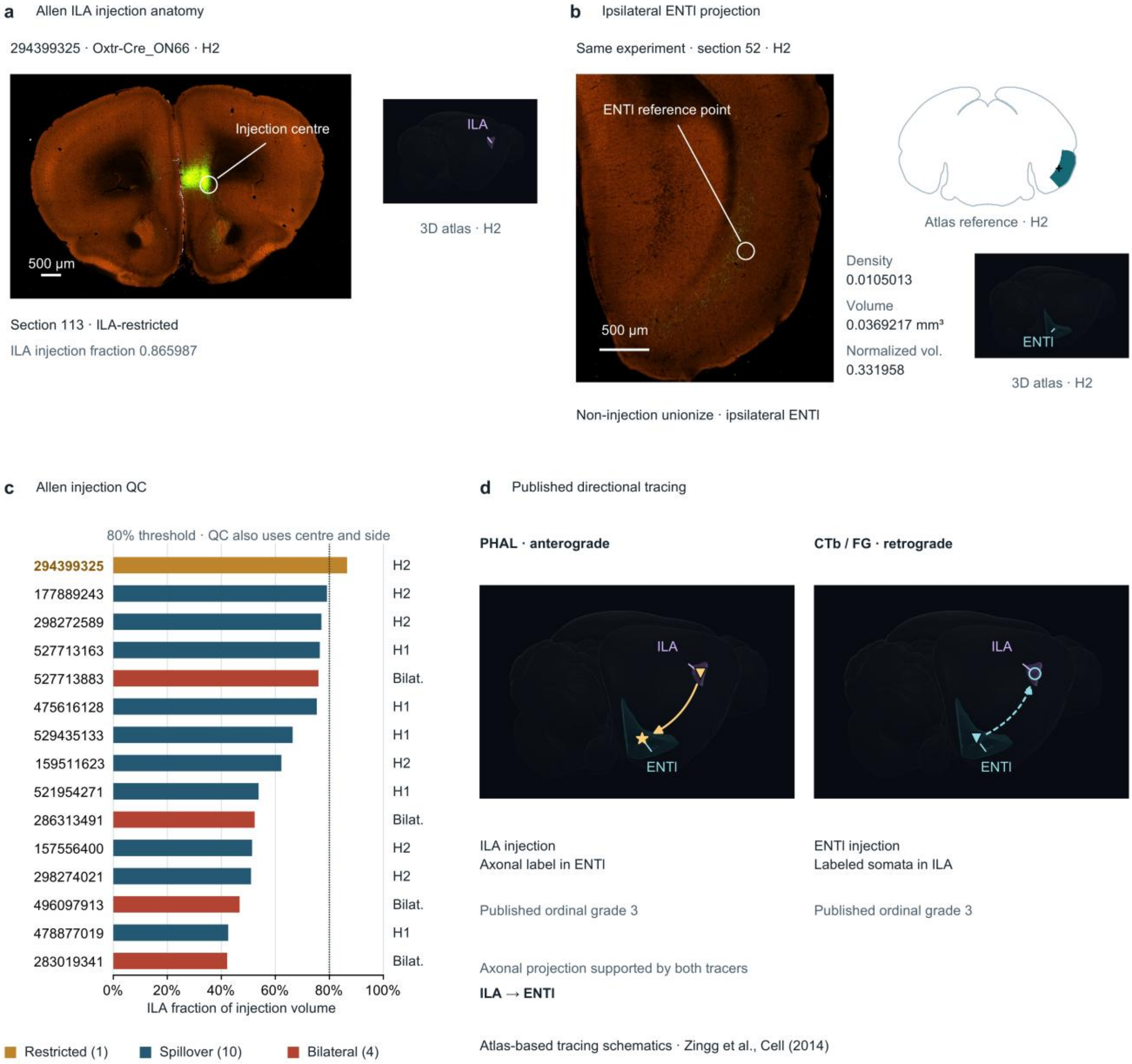



**Supplementary Fig. 28 Independent tracer-based evidence for ILA-to-ENTl connectivity. a,b,** ILA injection (**a**) and ipsilateral ENTl fluorescence (**b**) from Allen experiment 294399325, with separate CCF2017 anatomical references (*2, 16, 18*). Circles indicate the injection center and ENTl reference point, respectively. Scale bars, 500 μm. **c,** Injection-volume fractions and QC classifications across 15 Allen experiments. The 80% threshold is applied together with injection-center and hemisphere criteria. **d,** Atlas-based schematics of published anterograde and retrograde tracing experiments, showing axonal labeling in ENTl and somatic labeling in ILA, respectively (*19*). Arrows indicate tracer transport. These observations support ILA-to-ENTl connectivity at the regional level.

### Supplementary Figure 29

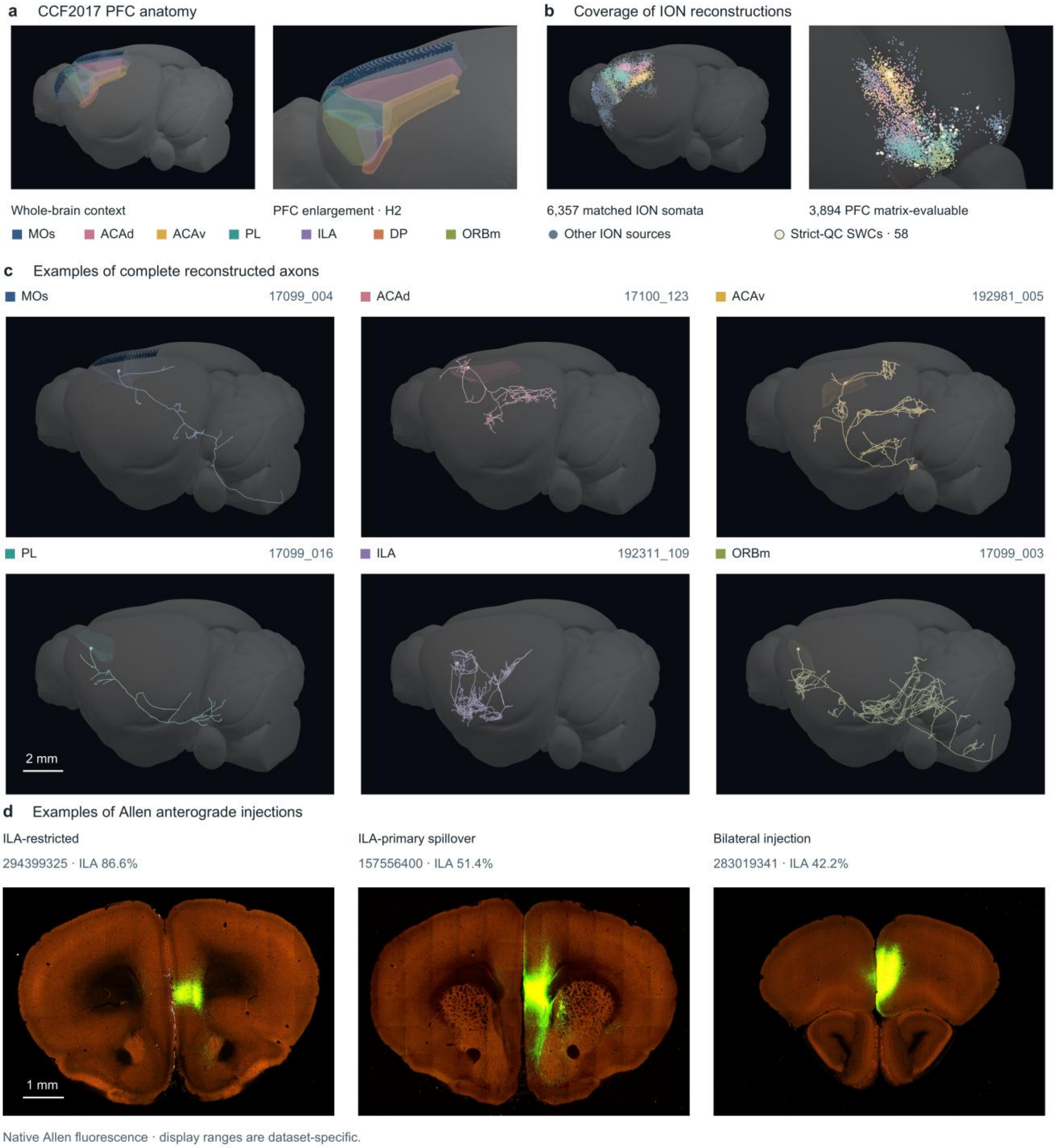


**Supplementary Fig. 29 Anatomical coverage of external neuronal reconstruction and tracing datasets.** **a,** Three-dimensional anatomy of seven PFC subregions in the CCF2017 atlas, shown in whole-brain and enlarged views (*16*). **b,** Registered somata of 6,357 matched ION neurons and 3,894 matrix-evaluable PFC neurons, with 58 QC-passed reconstructions highlighted. **c,** Examples of complete reconstructed axons from six PFC source regions, displayed at a common physical scale (*3, 17*). Colors indicate source regions. Scale bar, 2 mm. **d,** Allen fluorescence images illustrating ILA-restricted, ILA-primary with spillover and bilateral injections (*2, 18*). Percentages indicate the fraction of injection volume within ILA. Images share a physical scale but retain experiment-specific display ranges. Scale bar, 1 mm.

### Supplementary Figure 30

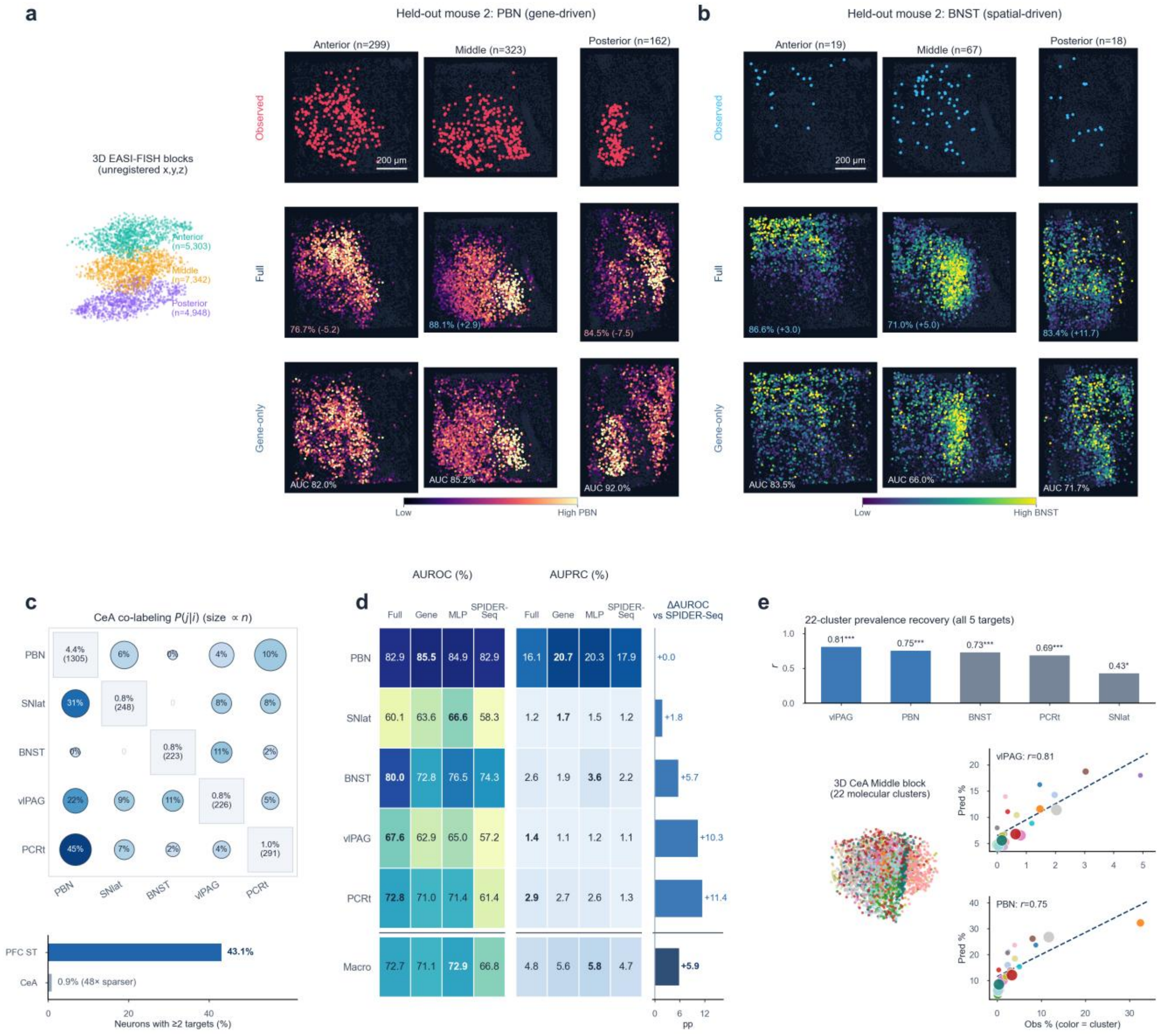


**Supplementary Fig. 30 Cross-animal neuronal projection prediction in central amygdala EASI-FISH data.** **a,b,** Three unregistered 3D EASI-FISH blocks from held-out mouse ANM_2 (anterior, middle and posterior) and observed projection labels versus full CoProjNet and gene-only predictions for PBN (**a**) and BNST (**b**). **c,** Pairwise retrograde co-labeling across five targets in both mice (color, conditional co-labeling probability; bubble size, dual-labeled count) and prevalence of neurons positive for at least two targets in PFC SPIDER-Seq versus CeA EASI-FISH. **d,** Pooled bidirectional animal-holdout AUROC and AUPRC across full CoProjNet, gene-only, matched MLP and the SPIDER-Seq baseline, with AUROC differences relative to the baseline. **e,** Recovery of target-specific projection prevalence across 22 molecular CeA clusters, including observed-versus-predicted comparisons for vlPAG and PBN. Animal-holdout evaluation uses ANM_1 ↔ ANM_2 with three seeds per direction; scale bars are shown in the panels.

### Supplementary Tables 1–30

#### Supplementary Table 1

Datasets and external anatomical resources used in this study

| Dataset or resource | Assay or data type | Analysis unit | Analyzed cohort | Measured features or readout | Use in this study | Public source or accession |
| --- | --- | --- | --- | --- | --- | --- |
| SPIDER-Seq spatial PFC (*11*) | Spatial transcriptomics and projection-barcode imaging | Cells and tissue sections | 124,829 cells across 36 coronal PFC sections | 32 RNA genes and 15 measured spatial projection targets | Projection prediction and spatial evaluation. Spatial input for hidden- and unmeasured-target analyses | Hugging Face spatial data<br>SPIDER-web: sp.PFC.rds |
| SPIDER-Seq dissociated PFC reference (*11*) | Single-cell RNA-seq with projection barcodes | Neurons and reference mice | 15,791 excitatory neurons from 3 mice. ENTl-I measured in 10,244 cells from Adult2 and Adult3 | 26,902 RNA features in the processed reference. The cross-assay analyses used 32 shared RNA genes | Reference supervision for hidden BLA-I and ACB-I and spatially unmeasured ENTl-I | GEO: GSE273066<br>SPIDER-web: Adult.Ex.rds |
| Bhattacherjee et al. mouse PFC MERFISH (*14*, *38*) | Multiplexed error-robust fluorescence in situ hybridization | Cells in one tissue section | Section 44: 19,517 cells in the released section. 5,507 cells in the primary analysis | Spatial RNA and cell coordinates. The external application used 17 shared RNA genes | External spatial inference and comparison of regional projection-source shares | Zenodo: 8247792<br>PFC MERFISH Cell Browser |
| ION mouse PFC projectome (Gao et al.) and compiled projection matrix (Liu et al.) (*3*, *17*, *40*) | Whole-brain single-neuron reconstructions, projection matrix and registered SWCs | Neurons | 6,357 matched ION neurons, including 3,894 matrix-evaluable neurons in the studied PFC subregions. 81 SWCs audited, 58 passed QC | Regional reconstructed axonal arbor length. Axonal endpoint positions from audited SWCs | Regional evidence for ILA-to-ENTl projections and single-neuron reconstruction examples | Mouse PFC projectome<br>Zenodo: 14242861 (matrix) |
| Allen Mouse Brain Connectivity Atlas (*2*, *18*) | Viral anterograde tracing | Tracer experiments and images | 15 candidate experiments assessed for injection QC. Experiment 294399325 shown in Fig. 6j | Injection and projection fluorescence. Regional injection and projection measurements (unionizes) | Regional anatomical support for an ILA projection to ipsilateral ENTl | Allen Connectivity Atlas<br>Experiment 294399325 |
| Allen Mouse Common Coordinate Framework (*16*) | Anatomical atlas, CCFv3 (2017) | Atlas voxels and regions | 25-μm annotation volume used for the external morphology audit | Voxelwise anatomical labels and associated structure definitions | Anatomical annotation, morphology endpoint localization and figure reference | Allen CCF2017 annotations |
| Zingg et al. mouse neocortical tracing (*19*) | Published anterograde and retrograde tracing matrices | Region-to-region entries | ILA-to-ENTl entries from both published directed matrices | Ordinal grades of regional connectivity | Supporting evidence for the direction of the ILA-to-ENTl projection | UCLA B.R.A.I.N. matrices |
| Wang et al. mouse CeA 3D EASI-FISH (*25*) | Three-dimensional spatial transcriptomics with retrograde projection labeling | Neurons, tissue blocks and mice | 29,509 neurons from 2 mice (3 unregistered AP blocks per mouse; 22 molecular clusters) | 29 RNA genes, 3D block coordinates and 5 retrograde projection targets (PBN, SNlat, BNST, vlPAG, PCRt) | Cross-animal projection transfer and molecular-cluster prevalence evaluation across a distinct brain region | Figshare: 10.25378/janelia.21171373 |

**Table note:** Cohort sizes refer to the units used in each analysis. For MERFISH section 44, the released section and primary analysis are reported separately. MERFISH provides expression and spatial coordinates, with no measured same-cell projection labels. The ION matrix and the audited SWCs share a source resource. The external anatomy supports projections at the regional level. PFC, prefrontal cortex. ILA, infralimbic area. ENTl, lateral entorhinal area. QC, quality control. SWC, neuronal morphology file format.

### Supplementary Table 2

Comprehensive comparison of neuronal projection-target prediction performance between CoProjNet and SPIDER-Seq.

| Metric | CoProjNet | SPIDER-Seq |
| --- | --- | --- |
| Macro-AUPRC (%) | **46.81 ± 1.38** | 44.76 ± 1.07 |
| Macro-AUROC (%) | **86.15 ± 0.63** | 84.82 ± 0.66 |
| Micro-AUPRC (%) | **58.97 ± 1.48** | 56.75 ± 1.10 |
| Micro-AUROC (%) | **89.22 ± 0.42** | 88.26 ± 0.41 |
| Micro-precision (%) | 61.06 ± 1.56 | **70.39 ± 2.08** |
| Micro-recall (%) | **48.76 ± 0.86** | 32.64 ± 1.44 |
| Micro-F1 (%) | **54.16 ± 0.97** | 44.57 ± 1.22 |
| Sample Jaccard (%) | **22.71 ± 0.54** | 16.83 ± 0.44 |
| Hamming loss | 0.0900 ± 0.0028 | **0.0885 ± 0.0019** |
| Ranking loss | **0.1284 ± 0.0039** | 0.1343 ± 0.0041 |
| Coverage (ranks) | **5.26 ± 0.06** | 5.37 ± 0.05 |
| One error | **0.2944 ± 0.0074** | 0.3053 ± 0.0106 |

**Table note**: Performance was evaluated across 36 mouse PFC sections using five-fold section-held-out cross-validation with three training seeds. Values represent mean ± standard deviation (SD) across five folds, with results first averaged across the three seeds within each fold. Micro-precision, micro-recall, micro-F1, sample Jaccard and Hamming loss were calculated using a fixed probability threshold of 0.5. Higher values indicate better performance for all metrics except Hamming loss, ranking loss, coverage and one error. The best result for each metric is highlighted in bold. SPIDER-Seq refers to the SPIDER-Seq-based XGBoost baseline.

### Supplementary Table 3

Paired ranking performance across outer folds and training seeds.

| | | Macro-AUPRC (%) | | | Macro-AUROC (%) | | |
| --- | --- | --- | --- | --- | --- | --- | --- |
| Outer fold | Seed | CoProjNet | SPIDER-Seq | Δ (pp) | CoProjNet | SPIDER-Seq | Δ (pp) |
| 1 | 42 | **48.39** | 45.90 | +2.50 | **86.68** | 85.09 | +1.59 |
| 1 | 43 | **48.49** | 45.90 | +2.60 | **86.62** | 85.09 | +1.54 |
| 1 | 44 | **48.37** | 45.90 | +2.48 | **86.55** | 85.09 | +1.47 |
| 2 | 42 | **47.33** | 45.23 | +2.10 | **86.73** | 85.69 | +1.05 |
| 2 | 43 | **47.20** | 45.23 | +1.97 | **86.86** | 85.69 | +1.17 |
| 2 | 44 | **47.36** | 45.23 | +2.12 | **86.86** | 85.69 | +1.18 |
| 3 | 42 | **48.04** | 45.28 | +2.75 | **86.42** | 84.86 | +1.57 |
| 3 | 43 | **47.02** | 45.28 | +1.74 | **86.04** | 84.86 | +1.19 |
| 3 | 44 | **47.59** | 45.28 | +2.31 | **86.29** | 84.86 | +1.44 |
| 4 | 42 | **45.37** | 44.21 | +1.16 | **85.82** | 84.57 | +1.25 |
| 4 | 43 | **45.70** | 44.21 | +1.49 | **85.78** | 84.57 | +1.21 |
| 4 | 44 | **46.03** | 44.21 | +1.82 | **85.88** | 84.57 | +1.31 |
| 5 | 42 | **44.73** | 43.19 | +1.54 | **85.11** | 83.90 | +1.21 |
| 5 | 43 | **45.40** | 43.19 | +2.21 | **85.37** | 83.90 | +1.47 |
| 5 | 44 | **45.12** | 43.19 | +1.94 | **85.26** | 83.90 | +1.37 |

**Table note**: Performance was evaluated on held-out sections in each of five outer folds for training seeds 42, 43 and 44. The same held-out sections are used for all three seeds in each fold. Δ is the paired CoProjNet minus SPIDER-Seq difference in percentage points (pp). Bold indicates the higher displayed score for each matched fold and seed. SPIDER-Seq refers to the SPIDER-Seq-based XGBoost baseline.

### Supplementary Table 4

Prediction performance by projection target.

| | | | | CoProjNet (%) | | | | | SPIDER-Seq (%) | | | | |
|---|---|---|---|---|---|---|---|---|---|---|---|---|---|
| Target | Cells | Positive cells | Positive (%) | AUPRC | AUROC | Precision | Recall | F1 | AUPRC | AUROC | Precision | Recall | F1 |
| VIS-I | 124,829 | 12,103 | 9.70 | **37.84** | **81.20** | 48.82 | **28.54** | **36.02** | 35.81 | 80.12 | **58.06** | 9.97 | 17.02 |
| SSp-I | 124,829 | 6,476 | 5.19 | **46.42** | **91.94** | 52.73 | **36.98** | **43.42** | 43.46 | 91.10 | **62.31** | 19.22 | 29.38 |
| CP-I | 124,829 | 28,531 | 22.86 | **74.87** | **89.23** | 66.63 | **69.49** | **68.03** | 72.53 | 88.21 | **75.33** | 51.49 | 61.17 |
| AUD-I | 124,829 | 2,417 | 1.94 | **28.93** | **91.06** | 49.65 | **18.66** | **27.08** | 28.48 | 89.41 | **58.08** | 11.01 | 18.50 |
| RSP-I | 124,829 | 9,997 | 8.01 | **42.31** | **87.48** | 50.76 | **34.72** | **41.22** | 39.45 | 86.24 | **56.70** | 18.08 | 27.41 |
| BLA-I | 124,829 | 15,558 | 12.46 | **41.53** | **80.67** | 52.39 | **29.28** | **37.56** | 38.79 | 78.99 | **59.15** | 11.95 | 19.88 |
| ACB-I | 124,829 | 19,938 | 15.97 | **69.40** | **89.85** | 65.83 | **61.03** | **63.33** | 67.85 | 89.21 | **73.14** | 48.28 | 58.17 |
| AId-I | 124,829 | 9,900 | 7.93 | **33.32** | **80.27** | 51.59 | **17.45** | **26.07** | 30.97 | 78.33 | **64.11** | 7.27 | 13.06 |
| ECT-I | 124,829 | 9,050 | 7.25 | **31.81** | **82.13** | 48.92 | **16.20** | **24.32** | 30.59 | 80.89 | **55.66** | 6.63 | 11.85 |
| ACB-C | 124,829 | 29,103 | 23.31 | **72.47** | **88.19** | 65.84 | **67.53** | **66.67** | 70.82 | 87.21 | **72.52** | 52.80 | 61.11 |
| ECT-C | 124,829 | 4,630 | 3.71 | **19.66** | **82.28** | 41.50 | **6.07** | **10.59** | 18.54 | 79.60 | **47.75** | 2.29 | 4.37 |
| CP-C | 124,829 | 23,968 | 19.20 | **65.81** | **87.37** | 61.54 | **59.47** | **60.47** | 63.44 | 86.05 | **70.45** | 40.52 | 51.45 |
| AId-C | 124,829 | 25,058 | 20.07 | **58.84** | **83.96** | 58.20 | **52.72** | **55.32** | 56.22 | 82.39 | **67.91** | 29.47 | 41.11 |
| RSP-C | 124,829 | 3,125 | 2.50 | **16.61** | **83.46** | 41.43 | **3.98** | **7.25** | 15.45 | 81.21 | **47.96** | 1.50 | 2.92 |
| LHA-I | 124,829 | 4,448 | 3.56 | **57.82** | **92.02** | 62.85 | **57.17** | **59.87** | 56.96 | 91.39 | **69.42** | 45.41 | 54.91 |

**Table note**: For each seed, metrics were computed on pooled out-of-fold predictions and then averaged across the three seeds. Positive cells and prevalence describe the observed labels. Precision, recall and F1 use a fixed probability threshold of 0.5. Bold indicates the higher displayed score for each target and metric. SPIDER-Seq refers to the SPIDER-Seq-based XGBoost baseline.

### Supplementary Table 5

Ranking performance by held-out mouse PFC section.

| | | | | Valid targets | | Macro-AUPRC (%) | | | Macro-AUROC (%) | | |
|---|---|---|---|---|---|---|---|---|---|---|---|
| Section | AP order | AP coord. | Cells | AUPRC | AUROC | CoProjNet | SPIDER-Seq | Δ (pp) | CoProjNet | SPIDER-Seq | Δ (pp) |
| IT_slice_36 | 1 | 0.5556 | 2,645 | 15 | 15 | **40.70** | 38.54 | +2.16 | **86.56** | 85.07 | +1.50 |
| IT_slice_35 | 2 | 0.6111 | 2,215 | 15 | 15 | **36.55** | 34.35 | +2.20 | **84.84** | 83.64 | +1.20 |
| IT_slice_34 | 3 | 0.6667 | 2,102 | 15 | 15 | **41.86** | 38.76 | +3.10 | **84.79** | 83.07 | +1.72 |
| IT_slice_33 | 4 | 0.7222 | 1,199 | 15 | 15 | **34.57** | 29.78 | +4.79 | **81.61** | 78.43 | +3.17 |
| IT_slice_32 | 5 | 0.7778 | 1,413 | 15 | 15 | **40.54** | 37.77 | +2.77 | **85.53** | 83.65 | +1.87 |
| IT_slice_31 | 6 | 0.8333 | 1,677 | 15 | 15 | **40.98** | 37.82 | +3.16 | **84.84** | 81.86 | +2.98 |
| IT_slice_30 | 7 | 0.8889 | 2,353 | 15 | 15 | **39.98** | 37.66 | +2.32 | **84.77** | 83.05 | +1.73 |
| IT_slice_29 | 8 | 0.9444 | 2,301 | 15 | 15 | **39.36** | 37.37 | +1.98 | **83.66** | 82.32 | +1.34 |
| IT_slice_28 | 9 | 1.0000 | 1,888 | 15 | 15 | **34.79** | 33.96 | +0.83 | **82.55** | 81.68 | +0.88 |
| IT_slice_27 | 10 | 1.0556 | 2,216 | 15 | 15 | **38.87** | 37.29 | +1.57 | **83.57** | 81.98 | +1.59 |
| IT_slice_26 | 11 | 1.1111 | 2,113 | 15 | 15 | **43.10** | 39.89 | +3.21 | **85.79** | 84.17 | +1.62 |
| IT_slice_25 | 12 | 1.1667 | 2,551 | 15 | 15 | **38.74** | 37.51 | +1.23 | **84.64** | 83.66 | +0.98 |
| IT_slice_24 | 13 | 1.2222 | 2,581 | 15 | 15 | **46.11** | 42.80 | +3.31 | **86.88** | 84.87 | +2.01 |
| IT_slice_23 | 14 | 1.2778 | 3,027 | 15 | 15 | **44.20** | 42.57 | +1.64 | **86.36** | 84.95 | +1.41 |
| IT_slice_22 | 15 | 1.3333 | 3,400 | 15 | 15 | **45.42** | 43.33 | +2.09 | **86.59** | 84.84 | +1.75 |
| IT_slice_21 | 16 | 1.3889 | 3,161 | 15 | 15 | **45.49** | 43.61 | +1.88 | **86.30** | 85.17 | +1.13 |
| IT_slice_20 | 17 | 1.4444 | 4,164 | 15 | 15 | **48.20** | 44.55 | +3.65 | **86.15** | 84.40 | +1.75 |
| IT_slice_19 | 18 | 1.5000 | 4,356 | 15 | 15 | **47.07** | 45.01 | +2.06 | **87.30** | 85.53 | +1.77 |
| IT_slice_18 | 19 | 1.5556 | 4,419 | 15 | 15 | **46.22** | 43.97 | +2.25 | **87.36** | 85.70 | +1.65 |
| IT_slice_17 | 20 | 1.6111 | 4,701 | 15 | 15 | **47.07** | 44.32 | +2.75 | **87.61** | 86.21 | +1.40 |
| IT_slice_16 | 21 | 1.6667 | 4,034 | 15 | 15 | **43.61** | 41.78 | +1.84 | **86.16** | 84.30 | +1.86 |
| IT_slice_15 | 22 | 1.7222 | 4,271 | 15 | 15 | **48.43** | 46.37 | +2.06 | **87.11** | 85.96 | +1.15 |
| IT_slice_14 | 23 | 1.7778 | 4,754 | 15 | 15 | **47.17** | 44.56 | +2.61 | **86.86** | 85.61 | +1.26 |
| IT_slice_13 | 24 | 1.8333 | 4,543 | 15 | 15 | **47.69** | 45.58 | +2.12 | **86.48** | 85.38 | +1.10 |
| IT_slice_12 | 25 | 1.8889 | 3,891 | 15 | 15 | **47.84** | 46.25 | +1.59 | **86.33** | 85.14 | +1.19 |
| IT_slice_11 | 26 | 1.9444 | 5,659 | 15 | 15 | **47.30** | 45.89 | +1.41 | **86.85** | 85.68 | +1.17 |
| IT_slice_10 | 27 | 2.0000 | 4,689 | 15 | 15 | **48.44** | 46.61 | +1.82 | **85.94** | 84.70 | +1.24 |
| IT_slice_09 | 28 | 2.0556 | 4,071 | 15 | 15 | **46.89** | 45.32 | +1.57 | **85.71** | 84.68 | +1.03 |
| IT_slice_08 | 29 | 2.1111 | 5,351 | 15 | 15 | **43.15** | 41.15 | +2.00 | **84.58** | 83.41 | +1.17 |
| IT_slice_07 | 30 | 2.1667 | 4,350 | 15 | 15 | **44.27** | 42.63 | +1.64 | **82.39** | 81.08 | +1.31 |
| IT_slice_06 | 31 | 2.2222 | 4,343 | 15 | 15 | **44.41** | 43.14 | +1.27 | **85.31** | 84.16 | +1.15 |
| IT_slice_05 | 32 | 2.2778 | 4,476 | 15 | 15 | 41.78 | **42.90** | −1.12 | 81.26 | **81.41** | −0.15 |
| IT_slice_04 | 33 | 2.3333 | 3,893 | 15 | 15 | **48.84** | 46.08 | +2.76 | **86.57** | 84.93 | +1.64 |
| IT_slice_03 | 34 | 2.3889 | 3,989 | 15 | 15 | **44.96** | 43.71 | +1.24 | **82.51** | 80.93 | +1.59 |
| IT_slice_02 | 35 | 2.4444 | 4,652 | 15 | 15 | **45.85** | 42.70 | +3.16 | **83.75** | 81.56 | +2.19 |
| IT_slice_01 | 36 | 2.5000 | 3,381 | 15 | 15 | **44.07** | 42.84 | +1.23 | **81.53** | 80.57 | +0.96 |

**Table note**: Section-level scores and paired differences are means across the three seeds. Sections are ordered by anteroposterior (AP) coordinate, reported on the source scale. Valid targets are those included in the respective macro average. Δ is CoProjNet minus SPIDER-Seq in percentage points (pp). Bold indicates the higher displayed score within each section. SPIDER-Seq refers to the SPIDER-Seq-based XGBoost baseline.

### Supplementary Table 6

Classification performance under fixed and validation-selected probability thresholds.

| Method | Threshold policy | Min. threshold | Max. threshold | Micro-precision (%) | Micro-recall (%) | Micro-F1 (%) | Sample Jaccard (%) | Hamming loss |
|---|---|---|---|---|---|---|---|---|
| CoProjNet | Fixed 0.5 | 0.50 | 0.50 | 61.06 | **48.76** | **54.16** | **22.71** | 0.0900 |
| CoProjNet | Validation-selected | 0.41 | 0.46 | **53.06** | **59.07** | **55.88** | **24.77** | **0.1018** |
| SPIDER-Seq | Fixed 0.5 | 0.50 | 0.50 | **70.39** | 32.64 | 44.57 | 16.83 | **0.0885** |
| SPIDER-Seq | Validation-selected | 0.24 | 0.28 | 51.94 | 57.10 | 54.39 | 24.43 | 0.1045 |

**Table note**: Metrics are means across five outer folds after averaging the three seeds within each fold. For each fit, the validation-selected threshold maximizes micro-F1 over the prespecified threshold grid on validation data. The minimum and maximum thresholds span the 15 fits per method and policy. Bold indicates the better displayed value between methods within the same threshold policy. Lower Hamming loss is better. SPIDER-Seq refers to the SPIDER-Seq-based XGBoost baseline.

### Supplementary Table 7

Target-wise prediction performance across input modalities and query configurations.

| **Projection target** | **Pooled OOF AP (%)** | | | | **Paired ΔAP (pp)** | | |
|---|---|---|---|---|---|---|---|
| | **Full** | **Gene-only** | **Spatial-only** | **Static query** | **Full − Gene-only** | **Full − Spatial-only** | **Full − Static query** |
| VIS-I | 37.84 | 20.08 | 28.98 | 36.87 | +17.77 | +8.86 | +0.97 |
| SSp-I | 46.42 | 24.44 | 32.03 | 45.96 | +21.98 | +14.40 | +0.46 |
| CP-I | 74.87 | 61.54 | 57.07 | 73.97 | +13.33 | +17.80 | +0.90 |
| AUD-I | 28.93 | 17.98 | 15.84 | 30.26 | +10.95 | +13.08 | -1.34 |
| RSP-I | 42.31 | 25.31 | 30.50 | 41.73 | +17.00 | +11.80 | +0.58 |
| BLA-I | 41.53 | 31.76 | 31.13 | 40.62 | +9.76 | +10.40 | +0.90 |
| ACB-I | 69.40 | 48.51 | 54.84 | 68.66 | +20.89 | +14.56 | +0.74 |
| AId-I | 33.32 | 24.95 | 22.86 | 32.94 | +8.37 | +10.46 | +0.37 |
| ECT-I | 31.81 | 24.48 | 20.71 | 31.57 | +7.33 | +11.10 | +0.24 |
| ACB-C | 72.47 | 53.29 | 57.36 | 71.88 | +19.18 | +15.12 | +0.59 |
| ECT-C | 19.66 | 16.58 | 10.92 | 19.95 | +3.08 | +8.74 | -0.29 |
| CP-C | 65.81 | 46.83 | 51.62 | 65.24 | +18.98 | +14.20 | +0.58 |
| AId-C | 58.84 | 50.83 | 39.23 | 57.79 | +8.01 | +19.61 | +1.05 |
| RSP-C | 16.61 | 8.41 | 11.80 | 16.06 | +8.20 | +4.81 | +0.55 |
| LHA-I | 57.82 | 26.80 | 22.65 | 56.60 | +31.01 | +35.17 | +1.22 |

**Table note**: For each projection target, average precision (AP) was calculated from pooled out-of-fold (OOF) predictions separately for each training seed and then averaged across the three seeds. Paired ΔAP values are the full model’s AP minus the AP of the corresponding gene-only, spatial-only or static-query variant, expressed in percentage points (pp). Supplementary Table 8 reports macro-AUPRC averaged across held-out folds.

### Supplementary Table 8

Performance of model ablations and architecture controls.

| Model or contrast | Parameters | Macro-AUPRC (%)<br>mean ± s.d. | Paired contrast | Δ (pp)<br>mean ± s.d. | Positive folds |
|---|---|---|---|---|---|
| **Input modality** | | | | | |
| Full | 49,466 | 46.81 ± 1.38 | — | — | — |
| Gene-only | 42,703 | 32.53 ± 1.08 | Full − Gene-only | +14.28 ± 1.27 | 5/5 |
| Spatial-only | 44,346 | 32.80 ± 1.36 | Full − Spatial-only | +14.01 ± 0.86 | 5/5 |
| **Graph topology** | | | | | |
| True graph | 49,466 | 46.81 ± 1.38 | True − identity | −0.08 ± 0.17 | 3/5 |
| Identity graph | 49,466 | 46.89 ± 1.38 | — | — | — |
| Permuted graph | 49,466 | 46.76 ± 1.50 | True − permuted | +0.05 ± 0.26 | 2/5 |
| Derived contrast | — | — | Permuted − identity | −0.13 ± 0.20 | 1/5 |
| **Target-query conditioning and interaction** | | | | | |
| Cell-conditioned query | 49,466 | 46.81 ± 1.38 | Conditioned − static | +0.53 ± 0.33 | 5/5 |
| Static query | 43,087 | 46.28 ± 1.13 | — | — | — |
| Identity × Static | 43,087 | 46.21 ± 1.16 | — | — | — |
| Identity × Conditioned | 49,466 | 46.89 ± 1.38 | Conditioned − static (identity graph) | +0.68 ± 0.32 | 5/5 |
| True × Static | 43,087 | 46.28 ± 1.13 | True − identity (static query) | +0.07 ± 0.20 | 3/5 |
| True × Conditioned | 49,466 | 46.81 ± 1.38 | Conditioned − static (true graph) | +0.53 ± 0.33 | 5/5 |
| Graph × query interaction | — | — | Query gain (true) − query gain (identity) | −0.15 ± 0.34 | 2/5 |
| **Query components and gating** | | | | | |
| Full (cell-conditioned gate) | 49,466 | 46.81 ± 1.38 | — | — | — |
| No shared spatial shift | 47,354 | 46.60 ± 1.32 | Full − no shared shift | +0.21 ± 0.19 | 5/5 |
| No gated low-rank shift | 47,081 | 46.64 ± 1.34 | Full − no gated low-rank shift | +0.17 ± 0.09 | 5/5 |
| Fixed gate | 48,361 | 46.60 ± 1.65 | Full − fixed gate | +0.21 ± 0.43 | 3/5 |
| Learned global gate | 48,362 | 46.64 ± 1.58 | Full − learned global gate | +0.17 ± 0.34 | 3/5 |
| **Model capacity and architecture** | | | | | |
| Full (cross-attention) | 49,466 | 46.81 ± 1.38 | — | — | — |
| Widened static query | 49,408 | 46.52 ± 1.13 | Full − widened static | +0.29 ± 0.32 | 4/5 |
| Pooled MLP | 49,481 | 46.97 ± 1.31 | Full − Pooled MLP | −0.16 ± 0.41 | 2/5 |

**Table note**: Macro-AUPRC values are reported as mean ± s.d. across five held-out folds, averaged over three training seeds per fold. Paired differences were calculated within matched folds and seeds and are expressed in percentage points (pp). Positive folds indicate the number of folds with a positive paired difference. Parameter counts refer to trainable parameters. Permuted-graph results were averaged across three graph realizations per fold. All evaluations used section-held-out cross-validation within a single mouse brain.

### Supplementary Table 9

Within-section projection prediction across 15 targets.

| Target | Rank | Across held-out sections | | | | IT_slice_11 (displayed mean-score maps) | |
|---|---|---|---|---|---|---|---|
| | | Mean AP | Median AP | AP range | Detected positives, n (%) | AP | AUROC |
| **CP-I** | **1** | **0.6812** | 0.7520 | 0.3118–0.8575 | 1,205 (21.3%) | 0.7554 | 0.9092 |
| ACB-C | 2 | 0.6643 | 0.7289 | 0.4078–0.8035 | 1,400 (24.7%) | 0.7603 | 0.8940 |
| CP-C | 3 | 0.6478 | 0.6469 | 0.5036–0.7651 | 831 (14.7%) | 0.6178 | 0.8764 |
| ACB-I | 4 | 0.5691 | 0.6768 | 0.2230–0.7807 | 1,103 (19.5%) | 0.7426 | 0.9035 |
| LHA-I | 5 | 0.5445 | 0.5637 | 0.1816–0.7868 | 172 (3.0%) | 0.5866 | 0.9583 |
| AId-C | 6 | 0.5075 | 0.5625 | 0.2251–0.7517 | 1,116 (19.7%) | 0.5640 | 0.8349 |
| SSp-I | 7 | 0.4689 | 0.4906 | 0.2732–0.6710 | 247 (4.4%) | 0.4993 | 0.9495 |
| RSP-I | 8 | 0.4266 | 0.4567 | 0.1485–0.6323 | 352 (6.2%) | 0.2926 | 0.8579 |
| VIS-I | 9 | 0.3812 | 0.4007 | 0.1216–0.5205 | 538 (9.5%) | 0.3732 | 0.7952 |
| BLA-I | 10 | 0.3370 | 0.3201 | 0.1594–0.5422 | 809 (14.3%) | 0.4956 | 0.8205 |
| AUD-I | 11 | 0.3244 | 0.3488 | 0.0957–0.4856 | 89 (1.6%) | 0.3852 | 0.9493 |
| ECT-I | 12 | 0.3237 | 0.3227 | 0.2348–0.4090 | 387 (6.8%) | 0.3352 | 0.8425 |
| AId-I | 13 | 0.3132 | 0.3295 | 0.1302–0.6410 | 528 (9.3%) | 0.3696 | 0.8145 |
| ECT-C | 14 | 0.2012 | 0.1836 | 0.0417–0.3289 | 230 (4.1%) | 0.2761 | 0.8473 |
| RSP-C | 15 | 0.1698 | 0.1754 | 0.0309–0.3358 | 71 (1.3%) | 0.1250 | 0.8233 |

**Table note:** Within-section average precision (AP) was calculated separately for each of three training seeds, then averaged within each section. The mean, median and range give equal weight to the eligible sections of a single mouse brain. Targets were ranked by mean within-section AP. CP-I ranked first (0.6812), and IT_slice_11 was selected because its seed-mean AP (0.7513) was closest to the CP-I section median (0.7520). For the IT_slice_11 display, the three out-of-fold scores were first averaged for each of 5,659 cells, and AP and the area under the receiver operating characteristic curve (AUROC) were then calculated from those scores. Detected-positive percentages use cells with measured labels for the corresponding target. The displayed CP-I scores yielded AP 0.7554 and AUROC 0.9092, shown as 0.909 in Supplementary Fig. 6. For CP-I, mean within-section AUROC across all 36 held-out sections was 0.888 for CoProjNet; in IT_slice_11, AUROC was 0.909 for CoProjNet, 0.839 for the gene-only model and 0.838 for the coordinates-only model.

### Supplementary Table 10

Dorsoventral separation of CP-I and ACB-I projection patterns.

| Method | Cell set used | Across common evaluable sections | | | | IT_slice_11 | | |
|---|---|---|---|---|---|---|---|---|
| | | Evaluable sections, n | Median ΔDV [IQR] | ΔDV > 0, n/N | Direction agreement, n/N | CP-I mean DV rank | ACB-I mean DV rank | ΔDV |
| Measured | Detected labels | 36 | 0.2742 [0.2229, 0.2999] | 36/36 | — | 0.6986 | 0.4156 | 0.2830 |
| CoProjNet | Top 10% by score for each target | 36 | 0.4121 [0.3798, 0.4516] | 36/36 | 36/36 | 0.7777 | 0.3699 | 0.4077 |
| Coordinates only | Top 10% by score for each target | 36 | 0.5585 [0.4595, 0.5886] | 36/36 | 36/36 | 0.8284 | 0.3939 | 0.4344 |

**Table note:** Relative dorsoventral (DV) ranks were scaled from 0 (ventral) to 1 (dorsal) within each section and hemisphere. ΔDV is the CP-I mean rank minus the ACB-I mean rank. The measured arm uses cells with detected labels. Both models use the top 10% of cells for each target and stratum, ranked by mean out-of-fold score across three seeds. The coordinates-only scores were taken from the same held-out spatial evaluation cohort. Section estimates give equal weight to eligible hemispheres. The comparison covers 36 common evaluable sections and 71 of 72 section–hemisphere strata from a single mouse brain. The interquartile range (IQR) reports the 25th and 75th percentiles with linear interpolation. Direction agreement uses common evaluable sections with nonzero measured ΔDV. Values with $|\Delta DV| \leq 10^{-12}$ are ties. Measured ties are excluded from the agreement denominator and model ties count as discordant against nonzero measured differences. Direction agreement is undefined for the measured reference row. The difference magnitude also depends on how each arm defines its cell set.

### Supplementary Table 11

Projection ranking and fixed-budget candidate screening across spatial scales.

| Projection target | Model | Within-stratum ranking | | Cross-section Spearman's ρ | Detected hits Top-100 / section | CoProjNet − SPIDER-Seq | | |
|---|---|---|---|---|---|---|---|---|
| | | **AUROC** | **AP** | | | **ΔAUROC** | **ΔAP** | **Δhits** |
| VIS-I | CoProjNet | 0.7289 | 0.3164 | 0.7732 | 1,999 | 0.0172 | 0.0155 | 121 |
| | SPIDER-Seq | 0.7117 | 0.3009 | — | 1,878 | | | |
| | Gene only | 0.6905 | 0.2688 | 0.6995 | — | | | |
| | Coordinates only | 0.6487 | 0.2230 | 0.7327 | — | | | |
| SSp-I | CoProjNet | 0.8317 | 0.4179 | 0.5052 | 2,015 | 0.0138 | 0.0239 | 107 |
| | SPIDER-Seq | 0.8179 | 0.3940 | — | 1,908 | | | |
| | Gene only | 0.7833 | 0.3552 | 0.5163 | — | | | |
| | Coordinates only | 0.7469 | 0.2770 | 0.3462 | — | | | |
| CP-I | CoProjNet | 0.8340 | 0.5736 | 0.9156 | 3,089 | 0.0156 | 0.0241 | 67 |
| | SPIDER-Seq | 0.8184 | 0.5495 | — | 3,022 | | | |
| | Gene only | 0.7857 | 0.5077 | 0.8778 | — | | | |
| | Coordinates only | 0.7089 | 0.3959 | 0.8608 | — | | | |
| AUD-I | CoProjNet | 0.8639 | 0.3794 | 0.6306 | 1,108 | 0.0188 | 0.0345 | 78 |
| | SPIDER-Seq | 0.8451 | 0.3449 | — | 1,030 | | | |
| | Gene only | 0.8278 | 0.3324 | 0.6966 | — | | | |
| | Coordinates only | 0.7727 | 0.2028 | 0.5314 | — | | | |
| RSP-I | CoProjNet | 0.8193 | 0.4052 | 0.8713 | 2,072 | 0.0182 | 0.0171 | 123 |
| | SPIDER-Seq | 0.8011 | 0.3880 | — | 1,949 | | | |
| | Gene only | 0.7631 | 0.3422 | 0.7237 | — | | | |
| | Coordinates only | 0.6568 | 0.2169 | 0.8784 | — | | | |
| BLA-I | CoProjNet | 0.7687 | 0.3367 | 0.9188 | 1,768 | 0.0221 | 0.0277 | 159 |
| | SPIDER-Seq | 0.7466 | 0.3090 | — | 1,609 | | | |
| | Gene only | 0.7300 | 0.2939 | 0.7915 | — | | | |
| | Coordinates only | 0.6521 | 0.2176 | 0.9372 | — | | | |
| ACB-I | CoProjNet | 0.8238 | 0.4769 | 0.9509 | 2,594 | 0.0089 | 0.0087 | 47 |
| | SPIDER-Seq | 0.8149 | 0.4682 | — | 2,547 | | | |
| | Gene only | 0.7544 | 0.3978 | 0.9158 | — | | | |
| | Coordinates only | 0.7038 | 0.3408 | 0.9122 | — | | | |
| AId-I | CoProjNet | 0.7806 | 0.3191 | 0.8168 | 1,522 | 0.0245 | 0.0197 | 109 |
| | SPIDER-Seq | 0.7561 | 0.2994 | — | 1,413 | | | |
| | Gene only | 0.7463 | 0.2905 | 0.6124 | — | | | |
| | Coordinates only | 0.6545 | 0.1996 | 0.7782 | — | | | |
| ECT-I | CoProjNet | 0.7898 | 0.3214 | 0.6940 | 1,669 | 0.0104 | 0.0138 | 90 |
| | SPIDER-Seq | 0.7794 | 0.3075 | — | 1,579 | | | |
| | Gene only | 0.7602 | 0.2905 | 0.6117 | — | | | |
| | Coordinates only | 0.7005 | 0.2022 | 0.7139 | — | | | |
| ACB-C | CoProjNet | 0.8299 | 0.5764 | 0.8640 | 3,039 | 0.0192 | 0.0250 | 63 |
| | SPIDER-Seq | 0.8108 | 0.5514 | — | 2,976 | | | |
| | Gene only | 0.7812 | 0.5125 | 0.6412 | — | | | |
| | Coordinates only | 0.7059 | 0.4251 | 0.7969 | — | | | |
| ECT-C | CoProjNet | 0.8019 | 0.2384 | 0.7187 | 998 | 0.0314 | 0.0196 | 102 |
| | SPIDER-Seq | 0.7706 | 0.2188 | — | 896 | | | |
| | Gene only | 0.7747 | 0.2214 | 0.7394 | — | | | |
| | Coordinates only | 0.6956 | 0.1307 | 0.7503 | — | | | |
| CP-C | CoProjNet | 0.8252 | 0.5443 | 0.5135 | 3,119 | 0.0171 | 0.0241 | 58 |
| | SPIDER-Seq | 0.8081 | 0.5202 | — | 3,061 | | | |
| | Gene only | 0.7823 | 0.4875 | 0.1840 | — | | | |
| | Coordinates only | 0.7154 | 0.4003 | 0.5893 | — | | | |
| AId-C | CoProjNet | 0.7987 | 0.4766 | 0.9308 | 2,504 | 0.0209 | 0.0272 | 156 |
| | SPIDER-Seq | 0.7778 | 0.4494 | — | 2,348 | | | |
| | Gene only | 0.7570 | 0.4271 | 0.8887 | — | | | |
| | Coordinates only | 0.6545 | 0.2992 | 0.9532 | — | | | |

| **Projection target** | **Model** | **Within-stratum ranking** | | **Cross-section Spearman’s ρ** | **Detected hits Top-100 / section** | **CoProjNet − SPIDER-Seq** | | |
|---|---|---|---|---|---|---|---|---|
| | | **AUROC** | **AP** | | | **ΔAUROC** | **ΔAP** | **Δhits** |
| RSP-C | CoProjNet | 0.7451 | 0.2099 | 0.7803 | 736 | 0.0161 | 0.0106 | 43 |
| | SPIDER-Seq | 0.7290 | 0.1993 | — | 693 | | | |
| | Gene only | 0.6845 | 0.1671 | 0.7695 | — | | | |
| | Coordinates only | 0.6689 | 0.1511 | 0.7350 | — | | | |
| LHA-I | CoProjNet | 0.9128 | 0.5925 | 0.4866 | 2,125 | 0.0147 | 0.0157 | 57 |
| | SPIDER-Seq | 0.8980 | 0.5768 | — | 2,068 | | | |
| | Gene only | 0.8966 | 0.5483 | 0.4075 | — | | | |
| | Coordinates only | 0.7810 | 0.2058 | 0.3091 | — | | | |
| **Mean / total** | **CoProjNet** | **0.8103** | **0.4123** | **0.7580** | **30,357** | **0.0179** | **0.0205** | **1,380** |
| | **SPIDER-Seq** | **0.7924** | **0.3918** | **—** | **28,977** | | | |
| | **Gene only** | **0.7678** | **0.3629** | **0.6717** | **—** | | | |
| | **Coordinates only** | **0.6977** | **0.2592** | **0.7217** | **—** | | | |

**Table note:** Within-stratum AUROC and AP compare cells from the same held-out section, PFC subregion and hemisphere. Metrics are averaged across seeds within strata, across eligible strata within sections and across sections, equally at each step. Cross-section Spearman’s $\rho$ relates section-mean scores to measured positive fractions; correlations are calculated per seed and then averaged. Screening uses three-seed mean scores and 100 candidates per section and target: 3,600 per target and model, or 54,000 cell–target pairs across 15 targets. Δ columns report CoProjNet minus SPIDER-Seq. The final group contains equal-weight target means for ranking metrics and sums for hits. Dashes indicate metrics not reported for that model in this comparison. All sections are from a single mouse brain.

### Supplementary Table 12

Anatomical coverage of within-stratum evaluation.

| Projection target | Anatomical group counts | | | Anatomical coverage | |
| --- | --- | --- | --- | --- | --- |
| | Audited groups | Evaluable groups | Excluded for insufficient detected positives | Evaluable sections | Evaluable PFC subregions |
| VIS-I | 334 | 266 | 68 | 36 | 7 |
| SSp-I | 334 | 98 | 236 | 36 | 5 |
| CP-I | 334 | 260 | 74 | 36 | 7 |
| AUD-I | 334 | 56 | 278 | 36 | 4 |
| RSP-I | 334 | 244 | 90 | 36 | 7 |
| BLA-I | 334 | 248 | 86 | 36 | 7 |
| ACB-I | 334 | 263 | 71 | 35 | 7 |
| AId-I | 334 | 258 | 76 | 36 | 7 |
| ECT-I | 334 | 230 | 104 | 36 | 7 |
| ACB-C | 334 | 304 | 30 | 36 | 7 |
| ECT-C | 334 | 157 | 177 | 36 | 6 |
| CP-C | 334 | 301 | 33 | 36 | 7 |
| AId-C | 334 | 272 | 62 | 36 | 7 |
| RSP-C | 334 | 90 | 244 | 36 | 7 |
| LHA-I | 334 | 144 | 190 | 36 | 7 |
| **Total** | 5,010 | 3,191 | 1,819 | — | — |

**Table note:** An anatomical group is defined by section, PFC subregion and hemisphere. Eligibility required at least 10 cells with a detected projection label and 10 without a detected label, with complete pairing across models and seeds. Of 5,010 audited target × anatomical group combinations, 3,191 were evaluable. Of 334 distinct anatomical groups, 333 were evaluable for at least one target. Dashes in the total row denote target-specific coverage counts.

### Supplementary Table 13

Partition design and evaluation coverage for contiguous section holdout.

| Test block | Seven consecutive test sections | Training changes with buffering | | Training / validation / test sections | Evaluation coverage | |
| --- | --- | --- | --- | --- | --- | --- |
| | | Removed from training | Added to training | | Test cells | Evaluable / audited target × stratum pairs |
| Posterior | IT_slice_36–IT_slice_30 | IT_slice_29 | IT_slice_01 | 20 / 7 / 7 | 13,604 | 361/780 (46.3%) |
| Central | IT_slice_22–IT_slice_16 | IT_slice_23<br>IT_slice_15 | IT_slice_36<br>IT_slice_01 | 20 / 7 / 7 | 28,235 | 694/1,050 (66.1%) |
| Anterior | IT_slice_07–IT_slice_01 | IT_slice_08 | IT_slice_36 | 20 / 7 / 7 | 29,084 | 705/930 (75.8%) |

**Table note:** Test ranges are inclusive and listed from posterior to anterior. Adjacent and Buffered used identical test and validation sections and the same numbers of training, validation and test sections. The number of training cells and the anatomical composition of the training set could differ. A stratum is defined by section, prefrontal cortex (PFC) subregion and hemisphere. A target × stratum combination was eligible if it contained at least 10 cells with a detected projection label and 10 without a detected label, with complete pairing across models and seeds. Coverage uses all audited combinations across the 15 projection targets as the denominator. All sections were from a single mouse brain.

### Supplementary Table 14

Within-stratum AUROC under contiguous section holdout.

| Projection target | CoProjNet | | Coordinates only | | AUROC differences | |
|---|---|---|---|---|---|---|
| | Adjacent | Buffered | Adjacent | Buffered | Buffered model gain | CoProjNet buffering effect |
| **Posterior** | | | | | | |
| VIS-I | 0.7462 | 0.6957 | 0.6628 | 0.6330 | +0.0627 | −0.0505 |
| SSp-I | 0.8218 | 0.8085 | 0.7376 | 0.7318 | +0.0766 | −0.0133 |
| CP-I | 0.8069 | 0.7593 | 0.6702 | 0.6382 | +0.1210 | −0.0477 |
| AUD-I | 0.8753 | 0.8562 | 0.7916 | 0.7809 | +0.0753 | −0.0191 |
| RSP-I | 0.8076 | 0.7682 | 0.6534 | 0.6503 | +0.1179 | −0.0394 |
| BLA-I | 0.7926 | 0.7584 | 0.6327 | 0.6249 | +0.1334 | −0.0342 |
| ACB-I | 0.7891 | 0.7050 | 0.6691 | 0.5808 | +0.1241 | −0.0841 |
| AId-I | 0.8180 | 0.8012 | 0.6279 | 0.6412 | +0.1600 | −0.0168 |
| ECT-I | 0.7724 | 0.7659 | 0.6837 | 0.6628 | +0.1032 | −0.0065 |
| ACB-C | 0.7871 | 0.7495 | 0.6652 | 0.6256 | +0.1239 | −0.0377 |
| ECT-C | 0.7892 | 0.7889 | 0.6712 | 0.6483 | +0.1405 | −0.0004 |
| CP-C | 0.7748 | 0.7368 | 0.6780 | 0.6603 | +0.0765 | −0.0380 |
| AId-C | 0.7461 | 0.7253 | 0.6352 | 0.6171 | +0.1082 | −0.0208 |
| RSP-C | 0.7489 | 0.7192 | 0.6619 | 0.6510 | +0.0682 | −0.0297 |
| LHA-I | 0.8500 | 0.8227 | 0.7033 | 0.6912 | +0.1315 | −0.0273 |
| **Mean** | 0.7951 | 0.7640 | 0.6763 | 0.6558 | +0.1082 | −0.0310 |
| **Central** | | | | | | |
| VIS-I | 0.7218 | 0.7133 | 0.6468 | 0.6344 | +0.0788 | −0.0085 |
| SSp-I | 0.8451 | 0.8366 | 0.7511 | 0.7501 | +0.0864 | −0.0085 |
| CP-I | 0.8301 | 0.8259 | 0.7156 | 0.7140 | +0.1118 | −0.0042 |
| AUD-I | 0.8904 | 0.8891 | 0.7729 | 0.7577 | +0.1313 | −0.0013 |
| RSP-I | 0.7937 | 0.7830 | 0.6694 | 0.6561 | +0.1268 | −0.0108 |
| BLA-I | 0.7754 | 0.7691 | 0.6497 | 0.6460 | +0.1231 | −0.0063 |
| ACB-I | 0.8354 | 0.8268 | 0.6806 | 0.6726 | +0.1542 | −0.0086 |
| AId-I | 0.7704 | 0.7582 | 0.6320 | 0.6141 | +0.1441 | −0.0122 |
| ECT-I | 0.8029 | 0.7947 | 0.6969 | 0.6833 | +0.1114 | −0.0082 |
| ACB-C | 0.8395 | 0.8344 | 0.7081 | 0.6973 | +0.1371 | −0.0051 |
| ECT-C | 0.7979 | 0.7920 | 0.6966 | 0.6680 | +0.1240 | −0.0059 |
| CP-C | 0.8321 | 0.8269 | 0.7140 | 0.7091 | +0.1178 | −0.0052 |
| AId-C | 0.8027 | 0.7955 | 0.6709 | 0.6568 | +0.1387 | −0.0072 |
| RSP-C | 0.7514 | 0.7456 | 0.7132 | 0.7028 | +0.0428 | −0.0058 |
| LHA-I | 0.9068 | 0.9065 | 0.7816 | 0.7681 | +0.1384 | −0.0003 |
| **Mean** | 0.8131 | 0.8065 | 0.7000 | 0.6887 | +0.1178 | −0.0065 |

| Projection target | CoProjNet | | Coordinates only | | AUROC differences | |
|---|---|---|---|---|---|---|
| | Adjacent | Buffered | Adjacent | Buffered | Buffered model gain | CoProjNet buffering effect |
| **Anterior** | | | | | | |
| VIS-I | 0.6538 | 0.6515 | 0.5488 | 0.5537 | +0.0978 | −0.0023 |
| SSp-I | 0.7538 | 0.7765 | 0.5478 | 0.6254 | +0.1511 | +0.0227 |
| CP-I | 0.8242 | 0.8247 | 0.6318 | 0.6381 | +0.1866 | +0.0005 |
| AUD-I | 0.7593 | 0.7566 | 0.5593 | 0.5785 | +0.1781 | −0.0028 |
| RSP-I | 0.8212 | 0.7907 | 0.5481 | 0.5841 | +0.2066 | −0.0305 |
| BLA-I | 0.7209 | 0.7160 | 0.5629 | 0.5987 | +0.1173 | −0.0049 |
| ACB-I | 0.8150 | 0.8129 | 0.6668 | 0.6789 | +0.1340 | −0.0021 |
| AId-I | 0.7406 | 0.7277 | 0.6081 | 0.6111 | +0.1166 | −0.0129 |
| ECT-I | 0.7516 | 0.7589 | 0.5856 | 0.5994 | +0.1596 | +0.0074 |
| ACB-C | 0.8159 | 0.8165 | 0.6232 | 0.6247 | +0.1918 | +0.0006 |
| ECT-C | 0.7591 | 0.7651 | 0.5539 | 0.5968 | +0.1683 | +0.0060 |
| CP-C | 0.8180 | 0.8125 | 0.6264 | 0.6186 | +0.1939 | −0.0054 |
| AId-C | 0.7748 | 0.7853 | 0.5646 | 0.5797 | +0.2056 | +0.0105 |
| RSP-C | 0.6992 | 0.6766 | 0.5398 | 0.5549 | +0.1216 | −0.0227 |
| LHA-I | 0.9123 | 0.9166 | 0.6449 | 0.6609 | +0.2557 | +0.0043 |
| **Mean** | 0.7746 | 0.7725 | 0.5875 | 0.6069 | +0.1656 | −0.0021 |

**Table note:** AUROC is the area under the receiver operating characteristic curve. A stratum comprises cells in the same held-out section, prefrontal cortex (PFC) subregion and hemisphere. For each target, AUROC was averaged across seeds within strata, across eligible strata within sections and across eligible sections, with equal weighting at each step. Buffered model gain is CoProjNet minus Coordinates only in the Buffered condition. CoProjNet buffering effect is Buffered minus Adjacent for CoProjNet. Differences were calculated before rounding. Each block mean weights all 15 targets equally. All sections were from a single mouse brain.

### Supplementary Table 15

Target-wise source-share error and edge-mask sensitivity.

| Projection target | Main analysis | | | Edge-mask analysis | | |
|---|---|---|---|---|---|---|
| | CoProjNet | Coordinates only | Δ | CoProjNet | Coordinates only | Δ |
| VIS-I | 6.30 | 7.19 | −0.89 | 7.17 | 7.94 | −0.77 |
| SSp-I | 6.34 | 11.16 | −4.81 | 6.38 | 11.16 | −4.77 |
| CP-I | 5.80 | 6.75 | −0.95 | 6.34 | 7.13 | −0.79 |
| AUD-I | 19.66 | 10.46 | +9.20 | 19.66 | 10.46 | +9.20 |
| RSP-I | 8.34 | 11.10 | −2.76 | 9.86 | 10.70 | −0.84 |
| BLA-I | 8.10 | 5.48 | +2.62 | 8.64 | 5.54 | +3.10 |
| ACB-I | 3.43 | 6.33 | −2.90 | 3.51 | 6.33 | −2.82 |
| AId-I | 5.48 | 16.09 | −10.60 | 5.86 | 16.09 | −10.23 |
| ECT-I | 14.99 | 19.02 | −4.03 | 15.64 | 19.02 | −3.38 |
| ACB-C | 2.84 | 5.49 | −2.65 | 2.67 | 5.49 | −2.82 |
| ECT-C | 6.04 | 13.71 | −7.67 | 6.44 | 13.71 | −7.27 |
| CP-C | 4.58 | 5.12 | −0.54 | 4.35 | 5.12 | −0.77 |
| AId-C | 5.88 | 7.59 | −1.71 | 6.32 | 7.60 | −1.28 |
| RSP-C | 10.86 | 21.82 | −10.96 | 11.72 | 21.82 | −10.10 |
| LHA-I | 5.78 | 6.79 | −1.01 | 5.78 | 6.79 | −1.01 |
| **Equal-weight mean across targets** | 7.63 | 10.27 | −2.64 | 8.02 | 10.33 | −2.30 |

**Table note:** Values are five-subregion mean absolute source-share errors in percentage points (pp), calculated from unrounded counts for MOs, ACAd, PL, ILA and DP. For each target, source share is the positive count in a subregion divided by the total positive count across the five subregions, separately for each dataset and model. Δ is CoProjNet minus Coordinates only; negative values indicate lower error with CoProjNet. Main analysis uses 5,507 MERFISH slice-44 cells. Edge-mask analysis excludes 135 cells and retains 5,372; the 2,173-cell SPIDER-Seq IT_slice_18 reference remains unchanged. The final row weights all 15 targets equally. These are descriptive population-distribution comparisons for one section pair under exploratory two-dimensional alignment, not MERFISH single-cell classification errors. In the same main-analysis cohort (Supplementary Table 16), the gene-only model yielded an equal-weight mean MAE of 9.11 pp across the 15 targets (Pearson's $r = 0.697$; CoProjNet achieved lower error on 10 of 15 targets), and a target-invariant regional-mean baseline yielded 9.79 pp ($r = 0.629$).

### Supplementary Table 16

Positive-cell counts and projection source shares.

| Projection target | Source subregion | SPIDER-Seq measured | CoProjNet | Coordinates only | Gene only |
|---|---|---|---|---|---|
| VIS-I | MOs | 92/337 (27.30%) | 500/1747 (28.62%) | 712/1928 (36.93%) | 575/2004 (28.69%) |
| | ACAd | 88/337 (26.11%) | 460/1747 (26.33%) | 504/1928 (26.14%) | 250/2004 (12.48%) |
| | PL | 120/337 (35.61%) | 347/1747 (19.86%) | 380/1928 (19.71%) | 425/2004 (21.21%) |
| | ILA | 30/337 (8.90%) | 382/1747 (21.87%) | 332/1928 (17.22%) | 631/2004 (31.49%) |
| | DP | 7/337 (2.08%) | 58/1747 (3.32%) | 0/1928 (0.00%) | 123/2004 (6.14%) |
| SSp-I | MOs | 137/190 (72.11%) | 742/962 (77.13%) | 861/861 (100.00%) | 826/2046 (40.37%) |
| | ACAd | 41/190 (21.58%) | 55/962 (5.72%) | 0/861 (0.00%) | 291/2046 (14.22%) |
| | PL | 11/190 (5.79%) | 58/962 (6.03%) | 0/861 (0.00%) | 402/2046 (19.65%) |
| | ILA | 1/190 (0.53%) | 96/962 (9.98%) | 0/861 (0.00%) | 440/2046 (21.51%) |
| | DP | 0/190 (0.00%) | 11/962 (1.14%) | 0/861 (0.00%) | 87/2046 (4.25%) |
| CP-I | MOs | 334/686 (48.69%) | 1251/1980 (63.18%) | 1534/2340 (65.56%) | 1078/2432 (44.33%) |
| | ACAd | 129/686 (18.80%) | 346/1980 (17.47%) | 409/2340 (17.48%) | 354/2432 (14.56%) |
| | PL | 170/686 (24.78%) | 301/1980 (15.20%) | 397/2340 (16.97%) | 503/2432 (20.68%) |
| | ILA | 50/686 (7.29%) | 77/1980 (3.89%) | 0/2340 (0.00%) | 411/2432 (16.90%) |
| | DP | 3/686 (0.44%) | 5/1980 (0.25%) | 0/2340 (0.00%) | 86/2432 (3.54%) |
| AUD-I | MOs | 48/65 (73.85%) | 89/225 (39.56%) | 500/500 (100.00%) | 396/1021 (38.79%) |
| | ACAd | 14/65 (21.54%) | 15/225 (6.67%) | 0/500 (0.00%) | 150/1021 (14.69%) |
| | PL | 1/65 (1.54%) | 35/225 (15.56%) | 0/500 (0.00%) | 206/1021 (20.18%) |
| | ILA | 2/65 (3.08%) | 79/225 (35.11%) | 0/500 (0.00%) | 222/1021 (21.74%) |
| | DP | 0/65 (0.00%) | 7/225 (3.11%) | 0/500 (0.00%) | 47/1021 (4.60%) |
| RSP-I | MOs | 69/253 (27.27%) | 483/1353 (35.70%) | 421/970 (43.40%) | 942/2807 (33.56%) |
| | ACAd | 95/253 (37.55%) | 415/1353 (30.67%) | 477/970 (49.18%) | 371/2807 (13.22%) |
| | PL | 75/253 (29.64%) | 212/1353 (15.67%) | 72/970 (7.42%) | 589/2807 (20.98%) |
| | ILA | 14/253 (5.53%) | 198/1353 (14.63%) | 0/970 (0.00%) | 751/2807 (26.75%) |
| | DP | 0/253 (0.00%) | 45/1353 (3.33%) | 0/970 (0.00%) | 154/2807 (5.49%) |
| BLA-I | MOs | 85/268 (31.72%) | 168/938 (17.91%) | 381/1796 (21.21%) | 397/1286 (30.87%) |
| | ACAd | 32/268 (11.94%) | 67/938 (7.14%) | 157/1796 (8.74%) | 147/1286 (11.43%) |
| | PL | 47/268 (17.54%) | 149/938 (15.88%) | 395/1796 (21.99%) | 283/1286 (22.01%) |
| | ILA | 81/268 (30.22%) | 395/938 (42.11%) | 570/1796 (31.74%) | 397/1286 (30.87%) |
| | DP | 23/268 (8.58%) | 159/938 (16.95%) | 293/1796 (16.31%) | 62/1286 (4.82%) |

| Projection target | Source subregion | SPIDER-Seq measured | CoProjNet | Coordinates only | Gene only |
|---|---|---|---|---|---|
| ACB-I | MOs | 47/535 (8.79%) | 46/1634 (2.82%) | 0/1371 (0.00%) | 559/2113 (26.46%) |
| | ACAd | 44/535 (8.22%) | 107/1634 (6.55%) | 45/1371 (3.28%) | 242/2113 (11.45%) |
| | PL | 143/535 (26.73%) | 545/1634 (33.35%) | 545/1371 (39.75%) | 472/2113 (22.34%) |
| | ILA | 239/535 (44.67%) | 762/1634 (46.63%) | 651/1371 (47.48%) | 719/2113 (34.03%) |
| | DP | 62/535 (11.59%) | 174/1634 (10.65%) | 130/1371 (9.48%) | 121/2113 (5.73%) |
| AId-I | MOs | 18/92 (19.57%) | 67/670 (10.00%) | 0/460 (0.00%) | 683/2339 (29.20%) |
| | ACAd | 7/92 (7.61%) | 41/670 (6.12%) | 0/460 (0.00%) | 280/2339 (11.97%) |
| | PL | 17/92 (18.48%) | 106/670 (15.82%) | 25/460 (5.43%) | 478/2339 (20.44%) |
| | ILA | 42/92 (45.65%) | 328/670 (48.96%) | 303/460 (65.87%) | 754/2339 (32.24%) |
| | DP | 8/92 (8.70%) | 128/670 (19.10%) | 132/460 (28.70%) | 144/2339 (6.16%) |
| ECT-I | MOs | 49/115 (42.61%) | 117/435 (26.90%) | 257/903 (28.46%) | 431/1325 (32.53%) |
| | ACAd | 19/115 (16.52%) | 31/435 (7.13%) | 36/903 (3.99%) | 184/1325 (13.89%) |
| | PL | 24/115 (20.87%) | 37/435 (8.51%) | 0/903 (0.00%) | 280/1325 (21.13%) |
| | ILA | 18/115 (15.65%) | 156/435 (35.86%) | 317/903 (35.11%) | 361/1325 (27.25%) |
| | DP | 5/115 (4.35%) | 94/435 (21.61%) | 293/903 (32.45%) | 69/1325 (5.21%) |
| ACB-C | MOs | 40/249 (16.06%) | 88/804 (10.95%) | 85/1155 (7.36%) | 111/370 (30.00%) |
| | ACAd | 32/249 (12.85%) | 123/804 (15.30%) | 246/1155 (21.30%) | 52/370 (14.05%) |
| | PL | 91/249 (36.55%) | 311/804 (38.68%) | 476/1155 (41.21%) | 103/370 (27.84%) |
| | ILA | 83/249 (33.33%) | 252/804 (31.34%) | 327/1155 (28.31%) | 87/370 (23.51%) |
| | DP | 3/249 (1.20%) | 30/804 (3.73%) | 21/1155 (1.82%) | 17/370 (4.59%) |
| ECT-C | MOs | 20/44 (45.45%) | 289/714 (40.48%) | 555/696 (79.74%) | 482/1336 (36.08%) |
| | ACAd | 10/44 (22.73%) | 90/714 (12.61%) | 62/696 (8.91%) | 192/1336 (14.37%) |
| | PL | 6/44 (13.64%) | 120/714 (16.81%) | 76/696 (10.92%) | 271/1336 (20.28%) |
| | ILA | 8/44 (18.18%) | 181/714 (25.35%) | 3/696 (0.43%) | 323/1336 (24.18%) |
| | DP | 0/44 (0.00%) | 34/714 (4.76%) | 0/696 (0.00%) | 68/1336 (5.09%) |
| CP-C | MOs | 39/165 (23.64%) | 77/412 (18.69%) | 201/954 (21.07%) | 371/1075 (34.51%) |
| | ACAd | 28/165 (16.97%) | 91/412 (22.09%) | 284/954 (29.77%) | 151/1075 (14.05%) |
| | PL | 74/165 (44.85%) | 158/412 (38.35%) | 384/954 (40.25%) | 258/1075 (24.00%) |
| | ILA | 24/165 (14.55%) | 79/412 (19.17%) | 85/954 (8.91%) | 244/1075 (22.70%) |
| | DP | 0/165 (0.00%) | 7/412 (1.70%) | 0/954 (0.00%) | 51/1075 (4.74%) |
| AId-C | MOs | 213/460 (46.30%) | 885/1451 (60.99%) | 1400/2145 (65.27%) | 503/1308 (38.46%) |
| | ACAd | 96/460 (20.87%) | 236/1451 (16.26%) | 380/2145 (17.72%) | 182/1308 (13.91%) |
| | PL | 96/460 (20.87%) | 213/1451 (14.68%) | 350/2145 (16.32%) | 294/1308 (22.48%) |
| | ILA | 52/460 (11.30%) | 109/1451 (7.51%) | 15/2145 (0.70%) | 271/1308 (20.72%) |
| | DP | 3/460 (0.65%) | 8/1451 (0.55%) | 0/2145 (0.00%) | 58/1308 (4.43%) |

| Projection target | Source subregion | SPIDER-Seq measured | CoProjNet | Coordinates only | Gene only |
|---|---|---|---|---|---|
| RSP-C | MOs | 10/22 (45.45%) | 243/748 (32.49%) | 1/1 (100.00%) | 466/1255 (37.13%) |
| | ACAd | 7/22 (31.82%) | 132/748 (17.65%) | 0/1 (0.00%) | 182/1255 (14.50%) |
| | PL | 2/22 (9.09%) | 138/748 (18.45%) | 0/1 (0.00%) | 251/1255 (20.00%) |
| | ILA | 2/22 (9.09%) | 193/748 (25.80%) | 0/1 (0.00%) | 297/1255 (23.67%) |
| | DP | 1/22 (4.55%) | 42/748 (5.61%) | 0/1 (0.00%) | 59/1255 (4.70%) |
| LHA-I | MOs | 30/210 (14.29%) | 272/1121 (24.26%) | 30/1099 (2.73%) | 312/752 (41.49%) |
| | ACAd | 17/210 (8.10%) | 130/1121 (11.60%) | 144/1099 (13.10%) | 96/752 (12.77%) |
| | PL | 45/210 (21.43%) | 251/1121 (22.39%) | 353/1099 (32.12%) | 118/752 (15.69%) |
| | ILA | 90/210 (42.86%) | 394/1121 (35.15%) | 485/1099 (44.13%) | 190/752 (25.27%) |
| | DP | 28/210 (13.33%) | 74/1121 (6.60%) | 87/1099 (7.92%) | 36/752 (4.79%) |

**Table note:** Each entry is n/N (source share). n is the number of detected-positive SPIDER-Seq cells or predicted-positive MERFISH cells in the indicated source subregion for that target. N is the corresponding target-positive total across MOs, ACAd, PL, ILA and DP within the same dataset and model. The four data columns therefore have independent target-specific denominators; neither 2,173 nor 5,507 is used as a source-share denominator. SPIDER-Seq uses measured labels from 2,173 IT_slice_18 left-side cells. MERFISH uses the full 5,507-cell slice-44 cohort and each model's frozen binary calls at reference-validation thresholds applied after averaging scores over three training seeds. This table shows main analysis only; both main and edge-mask counts are provided in the accompanying CSV. These are source shares across different sections under exploratory two-dimensional alignment, not within-subregion positive prevalence or MERFISH single-cell prediction accuracy.

### Supplementary Table 17

Out-of-fold joint co-projection prediction across all 105 target pairs in 36 held-out PFC sections.

| Target pair | Dual (n) | Prev. (%) | Jaccard | log2 lift | CoProjNet AP (%) | SPIDER-Seq AP (%) | ΔAP (pp) | CoProjNet AUC (%) | SPIDER-Seq AUC (%) | ΔAUC (pp) |
|---|---|---|---|---|---|---|---|---|---|---|
| CP-I+AId-C | 12,254 | 9.82 | 0.296 | +1.10 | 56.61 | 52.13 | +4.48 | 90.98 | 89.76 | +1.22 |
| VIS-I+LHA-I | 615 | 0.49 | 0.039 | +0.51 | 19.64 | 15.24 | +4.41 | 95.13 | 94.61 | +0.52 |
| SSp-I+ECT-I | 1,491 | 1.19 | 0.106 | +1.67 | 30.23 | 26.02 | +4.21 | 94.75 | 93.47 | +1.28 |
| AUD-I+LHA-I | 86 | 0.07 | 0.013 | +0.00 | 10.72 | 6.53 | +4.19 | 95.14 | 92.00 | +3.13 |
| BLA-I+AId-C | 6,283 | 5.03 | 0.183 | +1.01 | 31.08 | 27.21 | +3.87 | 86.88 | 84.73 | +2.15 |
| SSp-I+CP-I | 4,189 | 3.36 | 0.136 | +1.50 | 41.56 | 37.72 | +3.84 | 94.35 | 93.55 | +0.80 |
| ECT-C+LHA-I | 86 | 0.07 | 0.010 | -0.94 | 6.21 | 2.40 | +3.81 | 93.05 | 88.31 | +4.74 |
| SSp-I+BLA-I | 1,710 | 1.37 | 0.084 | +1.08 | 27.72 | 23.91 | +3.81 | 93.89 | 92.74 | +1.15 |
| CP-I+CP-C | 9,651 | 7.73 | 0.225 | +0.82 | 48.91 | 45.27 | +3.64 | 89.88 | 88.73 | +1.15 |
| CP-I+BLA-I | 6,702 | 5.37 | 0.179 | +0.91 | 35.80 | 32.19 | +3.61 | 88.53 | 87.02 | +1.51 |
| SSp-I+RSP-I | 1,515 | 1.21 | 0.101 | +1.55 | 23.94 | 20.44 | +3.51 | 93.92 | 92.99 | +0.93 |
| SSp-I+LHA-I | 192 | 0.15 | 0.018 | -0.27 | 11.38 | 7.93 | +3.45 | 94.71 | 93.14 | +1.57 |
| CP-C+AId-C | 8,472 | 6.79 | 0.209 | +0.82 | 37.91 | 34.47 | +3.44 | 87.38 | 85.92 | +1.46 |
| VIS-I+SSp-I | 2,202 | 1.76 | 0.134 | +1.81 | 28.06 | 24.68 | +3.38 | 93.14 | 92.30 | +0.85 |
| CP-I+ACB-C | 10,010 | 8.02 | 0.210 | +0.59 | 48.86 | 45.64 | +3.22 | 89.23 | 88.04 | +1.19 |
| BLA-I+AId-I | 3,886 | 3.11 | 0.180 | +1.66 | 24.14 | 20.94 | +3.20 | 87.40 | 85.45 | +1.95 |
| SSp-I+AId-C | 2,874 | 2.30 | 0.100 | +1.14 | 33.04 | 29.92 | +3.11 | 93.75 | 92.76 | +0.99 |
| VIS-I+AUD-I | 730 | 0.58 | 0.053 | +1.64 | 22.07 | 19.06 | +3.02 | 95.21 | 94.24 | +0.97 |
| AUD-I+AId-I | 328 | 0.26 | 0.027 | +0.77 | 9.05 | 6.10 | +2.95 | 92.47 | 90.55 | +1.92 |
| BLA-I+ACB-I | 6,162 | 4.94 | 0.210 | +1.31 | 39.98 | 37.07 | +2.91 | 91.30 | 90.49 | +0.81 |
| ACB-I+ACB-C | 8,299 | 6.65 | 0.204 | +0.84 | 50.27 | 47.44 | +2.83 | 90.91 | 89.80 | +1.10 |
| ACB-I+CP-C | 6,404 | 5.13 | 0.171 | +0.74 | 44.70 | 41.87 | +2.83 | 90.67 | 89.56 | +1.11 |
| VIS-I+CP-I | 5,323 | 4.26 | 0.151 | +0.94 | 33.34 | 30.52 | +2.82 | 89.48 | 88.50 | +0.98 |
| AUD-I+ECT-I | 926 | 0.74 | 0.088 | +2.40 | 23.49 | 20.70 | +2.79 | 94.70 | 93.57 | +1.13 |
| CP-I+ACB-I | 7,915 | 6.34 | 0.195 | +0.80 | 46.51 | 43.78 | +2.73 | 90.29 | 89.50 | +0.79 |
| ACB-C+AId-C | 10,096 | 8.09 | 0.229 | +0.79 | 40.99 | 38.28 | +2.71 | 87.24 | 85.86 | +1.38 |
| RSP-I+AId-C | 3,251 | 2.60 | 0.102 | +0.70 | 24.19 | 21.49 | +2.70 | 90.30 | 88.98 | +1.32 |
| CP-I+AUD-I | 1,515 | 1.21 | 0.051 | +1.46 | 26.51 | 23.83 | +2.68 | 94.63 | 93.73 | +0.90 |

| Target pair | Dual (n) | Prev. (%) | Jaccard | log2 lift | CoProjNet AP (%) | SPIDER-Seq AP (%) | ΔAP (pp) | CoProjNet AUC (%) | SPIDER-Seq AUC (%) | ΔAUC (pp) |
|---|---|---|---|---|---|---|---|---|---|---|
| SSp-I+ACB-I | 1,152 | 0.92 | 0.046 | +0.16 | 15.55 | 12.94 | +2.62 | 90.45 | 89.13 | +1.33 |
| ACB-I+AId-C | 6,652 | 5.33 | 0.173 | +0.73 | 36.70 | 34.09 | +2.60 | 89.32 | 88.05 | +1.27 |
| CP-I+ECT-I | 3,596 | 2.88 | 0.106 | +0.80 | 25.92 | 23.33 | +2.59 | 88.91 | 87.66 | +1.26 |
| BLA-I+CP-C | 4,514 | 3.62 | 0.129 | +0.60 | 24.81 | 22.23 | +2.58 | 87.00 | 85.12 | +1.88 |
| BLA-I+ECT-C | 1,374 | 1.10 | 0.073 | +1.25 | 13.26 | 10.80 | +2.46 | 89.04 | 86.06 | +2.98 |
| VIS-I+BLA-I | 2,247 | 1.80 | 0.088 | +0.57 | 14.85 | 12.40 | +2.45 | 87.11 | 85.57 | +1.53 |
| AUD-I+RSP-C | 180 | 0.14 | 0.034 | +1.57 | 9.52 | 7.08 | +2.44 | 89.94 | 86.84 | +3.10 |
| SSp-I+CP-C | 1,410 | 1.13 | 0.049 | +0.18 | 15.30 | 12.86 | +2.44 | 91.18 | 89.26 | +1.92 |
| VIS-I+AId-C | 4,079 | 3.27 | 0.123 | +0.75 | 25.83 | 23.39 | +2.43 | 88.02 | 86.73 | +1.29 |
| BLA-I+ECT-I | 4,150 | 3.32 | 0.203 | +1.88 | 22.92 | 20.49 | +2.43 | 86.81 | 84.78 | +2.04 |
| VIS-I+RSP-I | 4,410 | 3.53 | 0.249 | +2.19 | 29.20 | 26.80 | +2.40 | 90.46 | 89.08 | +1.38 |
| ACB-C+CP-C | 20,052 | 16.06 | 0.607 | +1.84 | 64.04 | 61.66 | +2.39 | 88.56 | 87.37 | +1.20 |
| SSp-I+ACB-C | 1,289 | 1.03 | 0.038 | -0.23 | 14.97 | 12.59 | +2.37 | 91.49 | 89.14 | +2.36 |
| AId-I+ECT-C | 811 | 0.65 | 0.059 | +1.14 | 9.19 | 6.87 | +2.32 | 90.06 | 87.68 | +2.38 |
| SSp-I+AId-I | 652 | 0.52 | 0.041 | +0.34 | 9.48 | 7.19 | +2.29 | 91.26 | 88.95 | +2.31 |
| CP-I+RSP-I | 4,703 | 3.77 | 0.139 | +1.04 | 34.54 | 32.33 | +2.21 | 91.65 | 90.74 | +0.92 |
| ACB-I+AId-I | 4,182 | 3.35 | 0.163 | +1.40 | 32.66 | 30.48 | +2.17 | 91.11 | 90.09 | +1.02 |
| BLA-I+ACB-C | 5,553 | 4.45 | 0.142 | +0.61 | 26.83 | 24.70 | +2.13 | 86.39 | 84.41 | +1.97 |
| ECT-I+ECT-C | 1,143 | 0.92 | 0.091 | +1.77 | 13.22 | 11.11 | +2.11 | 90.40 | 88.27 | +2.13 |
| ECT-I+AId-C | 3,116 | 2.50 | 0.101 | +0.78 | 20.03 | 17.94 | +2.09 | 87.39 | 85.10 | +2.29 |
| RSP-I+ECT-C | 632 | 0.51 | 0.045 | +0.77 | 9.16 | 7.11 | +2.05 | 90.91 | 88.48 | +2.43 |
| AUD-I+BLA-I | 845 | 0.68 | 0.049 | +1.49 | 20.28 | 18.24 | +2.05 | 94.50 | 93.16 | +1.34 |
| ACB-I+LHA-I | 2,316 | 1.86 | 0.105 | +1.70 | 55.40 | 53.36 | +2.04 | 97.63 | 97.45 | +0.18 |
| VIS-I+ACB-C | 3,169 | 2.54 | 0.083 | +0.17 | 16.98 | 14.94 | +2.03 | 85.01 | 83.83 | +1.19 |
| RSP-I+AId-I | 1,436 | 1.15 | 0.078 | +0.86 | 24.63 | 22.64 | +2.00 | 88.99 | 87.20 | +1.79 |
| RSP-I+ACB-C | 2,596 | 2.08 | 0.071 | +0.16 | 16.27 | 14.29 | +1.98 | 87.45 | 85.82 | +1.62 |
| RSP-I+BLA-I | 1,678 | 1.34 | 0.070 | +0.43 | 12.51 | 10.56 | +1.95 | 88.99 | 87.27 | +1.71 |
| AUD-I+ACB-I | 617 | 0.49 | 0.028 | +0.68 | 12.02 | 10.08 | +1.94 | 89.36 | 87.02 | +2.33 |
| RSP-I+CP-C | 2,498 | 2.00 | 0.079 | +0.38 | 16.97 | 15.10 | +1.87 | 88.58 | 87.18 | +1.40 |
| AUD-I+RSP-I | 496 | 0.40 | 0.042 | +1.36 | 16.68 | 14.85 | +1.84 | 95.42 | 94.12 | +1.30 |
| VIS-I+CP-C | 2,859 | 2.29 | 0.086 | +0.30 | 15.81 | 13.98 | +1.82 | 86.30 | 84.75 | +1.55 |

| Target pair | Dual (n) | Prev. (%) | Jaccard | log2 lift | CoProjNet AP (%) | SPIDER-Seq AP (%) | ΔAP (pp) | CoProjNet AUC (%) | SPIDER-Seq AUC (%) | ΔAUC (pp) |
|---|---|---|---|---|---|---|---|---|---|---|
| CP-I+ECT-C | 2,013 | 1.61 | 0.065 | +0.93 | 19.00 | 17.22 | +1.77 | 90.33 | 88.79 | +1.54 |
| SSp-I+ECT-C | 893 | 0.72 | 0.087 | +1.89 | 15.02 | 13.29 | +1.73 | 92.53 | 90.61 | +1.92 |
| CP-I+AId-I | 3,763 | 3.01 | 0.109 | +0.73 | 16.92 | 15.27 | +1.65 | 86.01 | 84.25 | +1.76 |
| ECT-C+CP-C | 1,782 | 1.43 | 0.066 | +1.00 | 15.62 | 13.97 | +1.65 | 88.67 | 86.25 | +2.42 |
| ACB-I+ECT-I | 2,737 | 2.19 | 0.104 | +0.92 | 22.00 | 20.36 | +1.63 | 90.53 | 89.33 | +1.20 |
| VIS-I+ECT-I | 1,585 | 1.27 | 0.081 | +0.85 | 16.02 | 14.42 | +1.60 | 89.28 | 87.91 | +1.37 |
| RSP-I+LHA-I | 588 | 0.47 | 0.042 | +0.72 | 21.77 | 20.21 | +1.57 | 96.51 | 95.86 | +0.65 |
| RSP-I+ECT-I | 1,551 | 1.24 | 0.089 | +1.10 | 21.80 | 20.26 | +1.54 | 91.11 | 90.23 | +0.88 |
| SSp-I+RSP-C | 270 | 0.22 | 0.029 | +0.74 | 7.36 | 5.85 | +1.52 | 89.52 | 86.45 | +3.08 |
| VIS-I+ACB-I | 3,292 | 2.64 | 0.115 | +0.77 | 19.87 | 18.39 | +1.48 | 89.00 | 88.17 | +0.83 |
| VIS-I+ECT-C | 683 | 0.55 | 0.043 | +0.61 | 8.41 | 6.93 | +1.48 | 88.99 | 86.74 | +2.26 |
| ACB-I+RSP-C | 483 | 0.39 | 0.021 | -0.05 | 5.27 | 3.80 | +1.47 | 87.40 | 83.48 | +3.92 |
| SSp-I+AUD-I | 1,794 | 1.44 | 0.253 | +3.84 | 32.98 | 31.54 | +1.45 | 94.69 | 93.99 | +0.70 |
| AUD-I+CP-C | 663 | 0.53 | 0.026 | +0.51 | 11.32 | 9.89 | +1.43 | 92.45 | 89.99 | +2.46 |
| RSP-I+ACB-I | 2,495 | 2.00 | 0.091 | +0.64 | 17.22 | 15.81 | +1.41 | 89.96 | 88.63 | +1.33 |
| AId-I+CP-C | 3,552 | 2.85 | 0.117 | +0.90 | 18.70 | 17.30 | +1.40 | 87.62 | 85.81 | +1.81 |
| ECT-I+CP-C | 2,711 | 2.17 | 0.089 | +0.64 | 16.67 | 15.28 | +1.38 | 88.13 | 86.46 | +1.67 |
| ECT-C+RSP-C | 279 | 0.22 | 0.037 | +1.27 | 4.92 | 3.56 | +1.36 | 88.99 | 86.57 | +2.42 |
| AId-I+LHA-I | 335 | 0.27 | 0.024 | -0.07 | 8.13 | 6.80 | +1.33 | 92.18 | 90.72 | +1.45 |
| ACB-I+ECT-C | 1,501 | 1.20 | 0.065 | +1.02 | 13.24 | 11.97 | +1.27 | 88.94 | 86.67 | +2.27 |
| AId-I+ACB-C | 4,243 | 3.40 | 0.122 | +0.88 | 21.23 | 19.98 | +1.25 | 87.68 | 85.94 | +1.73 |
| AId-I+ECT-I | 2,334 | 1.87 | 0.140 | +1.70 | 20.15 | 18.91 | +1.24 | 87.76 | 86.00 | +1.76 |
| ECT-I+RSP-C | 435 | 0.35 | 0.037 | +0.94 | 8.56 | 7.33 | +1.23 | 91.37 | 89.45 | +1.92 |
| AUD-I+ACB-C | 591 | 0.47 | 0.019 | +0.07 | 10.49 | 9.29 | +1.21 | 92.68 | 90.22 | +2.46 |
| ACB-C+ECT-C | 1,990 | 1.59 | 0.063 | +0.88 | 16.59 | 15.42 | +1.17 | 88.97 | 87.42 | +1.54 |
| AId-I+RSP-C | 437 | 0.35 | 0.035 | +0.82 | 7.19 | 6.04 | +1.16 | 88.92 | 86.23 | +2.69 |
| CP-I+LHA-I | 1,503 | 1.20 | 0.048 | +0.56 | 45.58 | 44.44 | +1.14 | 96.28 | 95.64 | +0.64 |
| ECT-I+ACB-C | 3,060 | 2.45 | 0.087 | +0.54 | 16.32 | 15.18 | +1.14 | 87.22 | 85.14 | +2.09 |
| BLA-I+LHA-I | 604 | 0.48 | 0.031 | +0.12 | 13.02 | 11.92 | +1.10 | 94.82 | 94.19 | +0.63 |
| RSP-I+RSP-C | 471 | 0.38 | 0.037 | +0.91 | 10.53 | 9.45 | +1.07 | 91.01 | 89.10 | +1.91 |
| ECT-C+AId-C | 2,731 | 2.19 | 0.101 | +1.56 | 15.85 | 14.78 | +1.07 | 86.91 | 84.95 | +1.96 |

| Target pair | Dual (n) | Prev. (%) | Jaccard | log2 lift | CoProjNet AP (%) | SPIDER-Seq AP (%) | ΔAP (pp) | CoProjNet AUC (%) | SPIDER-Seq AUC (%) | ΔAUC (pp) |
|---|---|---|---|---|---|---|---|---|---|---|
| CP-C+RSP-C | 1,654 | 1.33 | 0.065 | +1.46 | 14.34 | 13.30 | +1.04 | 89.57 | 88.02 | +1.56 |
| CP-C+LHA-I | 285 | 0.23 | 0.010 | -1.58 | 3.40 | 2.43 | +0.97 | 86.29 | 83.16 | +3.13 |
| ACB-C+RSP-C | 1,458 | 1.17 | 0.047 | +1.00 | 10.82 | 9.88 | +0.94 | 89.04 | 87.22 | +1.83 |
| AId-I+AId-C | 4,026 | 3.23 | 0.130 | +1.02 | 18.02 | 17.17 | +0.86 | 86.00 | 83.90 | +2.10 |
| VIS-I+AId-I | 1,333 | 1.07 | 0.064 | +0.47 | 8.89 | 8.22 | +0.68 | 86.43 | 84.24 | +2.18 |
| BLA-I+RSP-C | 456 | 0.37 | 0.025 | +0.23 | 4.06 | 3.46 | +0.60 | 86.86 | 83.42 | +3.45 |
| AUD-I+AId-C | 1,091 | 0.87 | 0.041 | +1.17 | 21.78 | 21.27 | +0.51 | 94.13 | 93.03 | +1.10 |
| RSP-C+LHA-I | 86 | 0.07 | 0.011 | -0.37 | 4.77 | 4.26 | +0.51 | 89.58 | 85.44 | +4.14 |
| AUD-I+ECT-C | 606 | 0.49 | 0.094 | +2.76 | 11.90 | 11.42 | +0.48 | 91.51 | 89.29 | +2.23 |
| VIS-I+RSP-C | 299 | 0.24 | 0.020 | -0.02 | 1.87 | 1.50 | +0.37 | 85.07 | 81.73 | +3.34 |
| ACB-C+LHA-I | 399 | 0.32 | 0.012 | -1.38 | 3.18 | 3.04 | +0.14 | 86.73 | 84.45 | +2.28 |
| CP-I+RSP-C | 939 | 0.75 | 0.031 | +0.39 | 7.39 | 7.26 | +0.12 | 88.49 | 87.04 | +1.44 |
| AId-C+LHA-I | 359 | 0.29 | 0.012 | -1.31 | 4.78 | 4.72 | +0.07 | 87.86 | 85.73 | +2.13 |
| AId-C+RSP-C | 950 | 0.76 | 0.035 | +0.60 | 6.16 | 6.19 | -0.03 | 85.46 | 83.84 | +1.62 |
| ECT-I+LHA-I | 202 | 0.16 | 0.015 | -0.67 | 4.47 | 5.04 | -0.57 | 89.73 | 89.35 | +0.38 |

**Table note:** The 105 unordered pairs of 15 measured PFC targets each contain at least 50 observed dual-projecting neurons. Joint scores are products of the two target probabilities. Jaccard overlap is $|A \cap B| / |A \cup B|$; log2 co-projection lift is $\log2[P(A,B) / (P(A)P(B))]$. Results compare CoProjNet with matched-input SPIDER-Seq baseline using five-fold section-held-out predictions (three seeds per fold). ΔAUPRC and ΔAUROC denote CoProjNet minus baseline in percentage points; pairs are ranked by ΔAUPRC.

### Supplementary Table 18

Multi-target collateral hub prediction across target-cardinality thresholds (≥1 to ≥6 targets) and all 36 held-out PFC sections.

**Part A. Pooled and 36-section collateral hub performance across target-cardinality thresholds (≥1 to ≥6 targets)**

| Hub threshold | Cells (n) | Prev. (%) | CoProjNet AUPRC (%) | SPIDER-Seq AUPRC (%) | Pooled ΔAP (pp) | Section wins (AP) | Section ΔAP ± 95% CI | Wilcoxon P (AP) | Section wins (AUC) | Section ΔAUC (pp) |
|---|---|---|---|---|---|---|---|---|---|---|
| ≥1 targets | 76,512 | 61.29 | 89.83 | 90.16 | -0.32 | 11/36 | -0.20 ± 0.25 | 0.019 | 15/36 | +0.01 |
| ≥2 targets | 53,846 | 43.14 | 81.51 | 81.60 | -0.09 | 18/36 | +0.06 ± 0.41 | 0.846 | 21/36 | +0.16 |
| ≥3 targets | 33,385 | 26.74 | 70.57 | 69.08 | +1.50 | 32/36 | +1.82 ± 0.68 | $1.25×10^{-7}$ | 33/36 | +1.28 |
| ≥4 targets | 19,224 | 15.40 | 60.35 | 57.27 | +3.08 | 34/36 | +3.76 ± 0.98 | $2.56×10^{-9}$ | 35/36 | +2.09 |
| ≥5 targets | 10,676 | 8.55 | 50.57 | 46.70 | +3.87 | 34/36 | +4.78 ± 1.22 | $4.92×10^{-9}$ | 35/36 | +2.42 |
| ≥6 targets | 5,618 | 4.50 | 41.50 | 36.98 | +4.51 | 32/36 | +5.15 ± 1.61 | $9.35×10^{-8}$ | 35/36 | +2.39 |

**Part B. Per-section ΔAUPRC (CoProjNet − SPIDER-Seq, percentage points) across all 36 held-out PFC sections**

| Section ID | ≥4 hubs (n) | ≥1 target | ≥2 targets | ≥3 targets | ≥4 targets | ≥5 targets | ≥6 targets |
|---|---|---|---|---|---|---|---|
| IT_slice_01 | 672 | +0.07 | +0.71 | +1.85 | +2.69 | +4.69 | +7.61 |
| IT_slice_02 | 881 | +0.98 | +1.18 | +2.01 | +3.87 | +5.35 | +9.27 |
| IT_slice_03 | 820 | -0.59 | -0.55 | +0.27 | +1.47 | +3.42 | +2.79 |
| IT_slice_04 | 832 | +0.43 | +0.87 | +1.34 | +1.85 | +2.20 | +2.85 |
| IT_slice_05 | 1,000 | -1.00 | -1.59 | -1.87 | -2.48 | -3.86 | -3.33 |
| IT_slice_06 | 773 | -0.06 | +0.02 | +1.12 | +2.06 | +4.07 | +2.78 |
| IT_slice_07 | 891 | -0.07 | -0.24 | -0.14 | +0.30 | +2.43 | +2.19 |
| IT_slice_08 | 864 | -0.68 | -0.42 | +1.67 | +3.40 | +3.47 | +0.83 |
| IT_slice_09 | 746 | -0.80 | +0.00 | +1.52 | +0.80 | +1.08 | +0.95 |
| IT_slice_10 | 874 | -0.24 | +0.42 | +1.28 | +3.05 | +4.60 | +6.07 |
| IT_slice_11 | 839 | -0.90 | -0.50 | +0.85 | +2.82 | +3.45 | +5.61 |
| IT_slice_12 | 583 | -0.26 | +0.60 | +0.50 | +3.82 | +5.10 | +5.12 |
| IT_slice_13 | 799 | -0.22 | -0.17 | +0.70 | +3.40 | +3.42 | +5.31 |
| IT_slice_14 | 778 | -0.17 | -0.21 | +1.11 | +2.21 | +3.14 | +4.73 |
| IT_slice_15 | 650 | -0.68 | -0.08 | +1.74 | +4.23 | +3.78 | +4.20 |
| IT_slice_16 | 589 | -0.03 | +0.54 | +2.95 | +3.96 | +4.33 | +4.13 |
| IT_slice_17 | 676 | -0.27 | -0.27 | +1.93 | +3.34 | +3.78 | +4.79 |
| IT_slice_18 | 612 | -0.84 | -0.57 | +1.67 | +3.13 | +4.58 | +2.67 |

| Section ID | ≥4 hubs (n) | ≥1 target | ≥2 targets | ≥3 targets | ≥4 targets | ≥5 targets | ≥6 targets |
|---|---|---|---|---|---|---|---|
| IT_slice_19 | 650 | -0.04 | +0.14 | +2.26 | +4.60 | +5.20 | +3.69 |
| IT_slice_20 | 687 | -0.42 | +0.01 | +2.68 | +5.62 | +8.46 | +11.78 |
| IT_slice_21 | 521 | -0.02 | +0.43 | +2.27 | +4.51 | +4.77 | +6.46 |
| IT_slice_22 | 470 | +0.17 | +0.64 | +2.03 | +4.47 | +6.86 | +6.51 |
| IT_slice_23 | 445 | +0.22 | +0.03 | +4.50 | +7.13 | +6.81 | +8.75 |
| IT_slice_24 | 364 | +0.49 | +1.49 | +3.94 | +5.97 | +8.70 | +10.15 |
| IT_slice_25 | 215 | -1.39 | -1.40 | +2.18 | +6.67 | +8.85 | +6.67 |
| IT_slice_26 | 238 | +0.51 | +1.99 | +4.00 | +8.10 | +12.34 | +10.14 |
| IT_slice_27 | 213 | -1.33 | -1.96 | +1.76 | +3.30 | +1.11 | -2.01 |
| IT_slice_28 | 156 | -0.78 | -0.99 | +0.43 | +0.34 | -0.25 | -3.45 |
| IT_slice_29 | 277 | +0.09 | +0.27 | +2.71 | +5.92 | +6.02 | +3.84 |
| IT_slice_30 | 225 | -0.67 | -0.04 | +1.79 | +3.10 | +3.05 | +4.65 |
| IT_slice_31 | 147 | +0.29 | +1.19 | +3.31 | +8.83 | +7.11 | +16.25 |
| IT_slice_32 | 114 | -0.81 | -1.87 | -0.63 | +3.43 | +6.38 | +6.04 |
| IT_slice_33 | 68 | +2.96 | +5.23 | +11.27 | +14.56 | +18.61 | +20.62 |
| IT_slice_34 | 207 | -0.89 | -1.45 | +0.42 | +3.49 | +4.67 | +5.57 |
| IT_slice_35 | 145 | +0.25 | -0.68 | +0.61 | +2.83 | +3.95 | +4.85 |
| IT_slice_36 | 203 | -0.59 | -0.76 | -0.42 | -1.43 | +0.30 | -3.62 |

**Table note:** A neuron is positive at threshold k when at least k of the 15 targets were experimentally detected ($k = 1–6$). Its hub score is the sum of the 15 predicted target probabilities. Part A reports pooled performance, section-wise wins and paired statistics across 36 held-out sections; Part B gives section-level ΔAUPRC.

### Supplementary Table 19

Within-subregion collateral bifurcation performance across 10 contrasts spanning ILA, PL, ACAd and MOs.

| Subregion | Bifurcation contrast | Dual (n) | Anchor (n) | Dual (%) | CoProjNet AP (%) | SPIDER-Seq AP (%) | ΔAP (pp) | CoProjNet AUC (%) | ΔAUC (pp) | Wins (AP) | Wilcoxon P (AP) | Wins (AUC) |
|---|---|---|---|---|---|---|---|---|---|---|---|---|
| ILA | ACB-I+BLA-I vs ACB-I-only | 2,016 | 6,058 | 33.3 | 60.78 | 57.19 | +3.59 | 75.27 | +2.12 | 19/20 | $3.81×10^{-6}$ | 19/20 |
| ILA | BLA-I+LHA-I vs BLA-I-only | 213 | 3,459 | 6.2 | 64.65 | 61.69 | +2.96 | 91.21 | +1.19 | 8/10 | 0.027 | 8/10 |
| PL | ACB-I+BLA-I vs ACB-I-only | 1,414 | 5,195 | 27.2 | 47.46 | 46.68 | +0.78 | 72.17 | +1.14 | 14/21 | 0.111 | 14/21 |
| PL | CP-I+CP-C vs CP-I-only | 2,732 | 5,044 | 54.2 | 87.13 | 85.35 | +1.78 | 84.87 | +1.80 | 23/25 | $7.50×10^{-5}$ | 21/25 |
| PL | CP-I+ACB-I vs CP-I-only | 2,876 | 5,044 | 57.0 | 85.62 | 84.93 | +0.69 | 81.38 | +1.08 | 17/25 | 0.230 | 15/25 |
| PL | BLA-I+LHA-I vs BLA-I-only | 92 | 2,572 | 3.6 | 60.24 | 59.80 | +0.44 | 91.40 | +0.91 | 0/2 | n/a (<6 sec) | 0/2 |
| ACAd | CP-I+CP-C vs CP-I-only | 1,997 | 4,613 | 43.3 | 78.20 | 76.42 | +1.78 | 81.92 | +1.53 | 24/32 | $2.34×10^{-4}$ | 24/32 |
| ACAd | RSP-I+VIS-I vs RSP-I-only | 1,194 | 2,259 | 52.9 | 75.85 | 73.35 | +2.50 | 74.80 | +1.47 | 25/29 | 0.0069 | 22/29 |
| MOs | CP-I+SSp-I vs CP-I-only | 3,424 | 15,468 | 22.1 | 55.55 | 51.93 | +3.62 | 80.41 | +1.59 | 29/36 | $1.72×10^{-4}$ | 29/36 |
| MOs | CP-I+CP-C vs CP-I-only | 3,732 | 15,468 | 24.1 | 60.94 | 57.33 | +3.61 | 80.99 | +1.72 | 31/36 | $4.40×10^{-6}$ | 35/36 |

**Table note:** Ten contrasts across ILA, PL, ACAd and MOs compare dual-projecting neurons with anchor-only neurons within the same subregion, using OOF scores for the additional target. Eligible sections contain at least 10 cells in each group. Section-wise gains and two-sided paired Wilcoxon tests are reported; tests involving fewer than six eligible sections are marked not applicable.

### Supplementary Table 20

Out-of-fold cross-attention target selectivity, complete 35-token ILA switch audit, spatial gate statistics and 15-checkpoint reproducibility.

**Part A. Per-target top selective cross-attention tokens (z-score) and spatial coordinate share (124,829 neurons)**

| Target | Circuit module | Top-3 target-selective tokens (z-score) | Spatial share (%) | ML z | DV z | AP z |
|---|---|---|---|---|---|---|
| LHA-I | Limbic | *Pou3f1* (+3.33), *Adamts2* (+3.03), *Grp* (+3.01) | 8.27 | +0.85 | +2.62 | +0.88 |
| BLA-I | Limbic | ML (+1.77), *S100b* (+1.49), *Deptor* (+1.40) | 7.84 | +1.77 | +0.55 | +0.67 |
| ACB-I | Limbic | *Otof* (+1.93), *Ddit4l* (+1.69), *Fstl5* (+1.63) | 7.89 | +1.20 | +0.77 | +0.99 |
| ACB-C | Limbic | *Bdnf* (+1.43), *Dio3* (+1.18), *Otof* (+1.11) | 7.20 | -0.85 | -0.20 | +0.00 |
| CP-I | Striatal | *Tnnc1* (+2.55), *S100b* (+2.07), *Slc24a2* (+2.06) | 7.01 | +0.17 | -1.02 | -0.59 |
| CP-C | Striatal | *Tnnc1* (+1.69), *Bdnf* (+1.36), *Ptn* (+1.22) | 6.87 | -1.28 | -0.73 | -0.77 |
| AId-I | Striatal | *Dlk1* (+1.90), *Efnb3* (+1.56), DV (+1.33) | 7.93 | +0.09 | +1.33 | +1.23 |
| AId-C | Striatal | *Oprk1* (+1.68), *Deptor* (+1.64), *Pcp4* (+1.59) | 7.34 | +0.73 | -0.44 | +0.00 |
| ECT-I | Cortical | *Penk* (+2.02), *Calb1* (+1.69), *Etv1* (+1.34) | 7.40 | -0.77 | +0.15 | +0.49 |
| ECT-C | Cortical | AP (+1.92), *Syt6* (+1.74), *Sema3d* (+1.65) | 7.92 | +0.32 | +0.60 | +1.92 |

| Target | Circuit module | Top-3 target-selective tokens (z-score) | Spatial share (%) | ML z | DV z | AP z |
|---|---|---|---|---|---|---|
| RSP-I | Cortical | *Hap1* (+3.55), *Nnat* (+2.15), *Efnb3* (+1.66) | 6.49 | -2.36 | -0.65 | -2.08 |
| RSP-C | Cortical | *Cbln2* (+2.29), *Cdh13* (+2.23), *Calb1* (+1.25) | 6.80 | -0.51 | -1.16 | -1.03 |
| SSp-I | Cortical | *Etv1* (+1.45), *Ptn* (+1.34), *Syt6* (+0.98) | 6.98 | +0.04 | -0.96 | -0.71 |
| AUD-I | Cortical | *Syt6* (+1.95), *Etv1* (+1.91), *Rspo1* (+1.51) | 7.05 | +0.10 | -0.75 | -0.66 |
| VIS-I | Cortical | *Rorb* (+2.08), *Nnat* (+1.43), *Scn4b* (+0.73) | 7.32 | +0.49 | -0.11 | -0.33 |

**Part B. Complete 35-token molecular and spatial switch audit in ILA (BLA-I+ACB-I dual vs ACB-I-only; 24/35 concordant)**

| Token | Modality | Dual mean | Anchor-only mean | Cohen's d | Bonferroni q | BLA-I ΔAttn ($\times 10^{-3}$) | Concordant |
|---|---|---|---|---|---|---|---|
| DV | Spatial | -3.726 | -3.527 | -0.606 | $7.48 \times 10^{-96}$ | -0.003 | Yes |
| AP | Spatial | 1.852 | 1.677 | +0.576 | $1.92 \times 10^{-83}$ | +2.018 | Yes |
| *Cpne7* | Gene | 4.910 | 2.717 | +0.311 | $9.41 \times 10^{-36}$ | +1.068 | Yes |
| *Fstl5* | Gene | 2.163 | 1.148 | +0.260 | $4.86 \times 10^{-24}$ | +2.168 | Yes |
| *Cdh13* | Gene | 13.473 | 10.770 | +0.241 | $2.49 \times 10^{-15}$ | -1.655 | No |
| *Pou3f1* | Gene | 0.240 | 0.800 | -0.215 | $2.37 \times 10^{-14}$ | -2.038 | Yes |
| *Bdnf* | Gene | 2.518 | 1.704 | +0.151 | $5.15 \times 10^{-5}$ | +0.980 | Yes |
| *Nnat* | Gene | 5.420 | 4.140 | +0.142 | 0.0031 | -0.947 | No |
| *Adamts2* | Gene | 1.666 | 2.751 | -0.125 | $1.78 \times 10^{-8}$ | -1.771 | Yes |
| *Grp* | Gene | 2.169 | 3.150 | -0.120 | $9.64 \times 10^{-7}$ | -1.209 | Yes |
| *Scn4b* | Gene | 0.187 | 0.486 | -0.117 | 0.032 | -0.193 | Yes |
| *Calb1* | Gene | 4.745 | 3.635 | +0.111 | 0.030 | +0.189 | Yes |
| *Hap1* | Gene | 4.620 | 3.684 | +0.103 | 0.062 | -0.105 | No |

| Token | Modality | Dual mean | Anchor-only mean | Cohen's d | Bonferroni q | BLA-I ΔAttn ($\times 10^{-3}$) | Concordant |
| --- | --- | --- | --- | --- | --- | --- | --- |
| *Penk* | Gene | 2.086 | 1.354 | +0.094 | $6.60 \times 10^{-5}$ | +0.777 | Yes |
| *Pcp4* | Gene | 0.614 | 0.921 | -0.093 | 0.021 | +1.090 | No |
| *S100b* | Gene | 0.388 | 0.236 | +0.089 | 0.046 | +0.181 | Yes |
| *Tnnc1* | Gene | 1.416 | 0.984 | +0.084 | 0.636 | +0.597 | Yes |
| *Cbln2* | Gene | 0.685 | 0.966 | -0.068 | 0.850 | -1.210 | Yes |
| *Etv1* | Gene | 3.238 | 2.839 | +0.063 | 1.000 | -0.552 | No |
| *Dio3* | Gene | 0.795 | 0.622 | +0.059 | 1.000 | +0.557 | Yes |
| *Slc24a2* | Gene | 1.880 | 2.298 | -0.059 | 1.000 | +1.363 | No |
| ML | Spatial | 0.157 | 0.178 | -0.056 | $6.38 \times 10^{-6}$ | +0.052 | No |
| *Cux2* | Gene | 3.066 | 2.709 | +0.053 | 1.000 | +0.482 | Yes |
| *Sema3d* | Gene | 1.558 | 1.327 | +0.051 | 1.000 | -0.416 | No |
| *Rorb* | Gene | 0.879 | 0.663 | +0.050 | 1.000 | +0.042 | Yes |
| *Syt6* | Gene | 0.206 | 0.287 | -0.046 | 1.000 | -0.464 | Yes |
| *Otof* | Gene | 1.589 | 1.426 | +0.041 | 1.000 | +0.555 | Yes |
| *Ddit4l* | Gene | 0.130 | 0.151 | -0.018 | 1.000 | +0.184 | No |
| *Ptn* | Gene | 1.078 | 1.173 | -0.015 | 1.000 | +0.535 | No |
| *Rspo1* | Gene | 0.253 | 0.271 | -0.009 | 1.000 | -0.045 | Yes |
| *Dlk1* | Gene | 0.724 | 0.758 | -0.009 | 1.000 | -0.816 | Yes |
| *Oprk1* | Gene | 0.328 | 0.317 | +0.006 | 1.000 | +0.433 | Yes |
| *Efnb3* | Gene | 2.110 | 2.140 | -0.005 | 1.000 | -1.099 | Yes |
| *Tshz2* | Gene | 1.666 | 1.649 | +0.002 | 1.000 | -0.588 | No |
| *Deptor* | Gene | 0.414 | 0.418 | -0.002 | 1.000 | -0.160 | Yes |

##### Part C. Expression-guided spatial gate weights across cortical layers and projection target cardinality

| Stratum | Neurons (n) | Mean gate | SD | 95% CI |
| --- | --- | --- | --- | --- |
| **Cortical layer class (124,829 held-out neurons)** | | | | |
| L2/3 IT | 26,638 | 1.5429 | 0.1942 | ±0.0023 |
| L5 PT | 16,165 | 1.5381 | 0.2017 | ±0.0031 |
| L6 IT | 8,811 | 1.4936 | 0.1843 | ±0.0038 |
| L4/5 IT | 17,796 | 1.4683 | 0.1752 | ±0.0026 |
| L5 IT | 23,476 | 1.4111 | 0.1622 | ±0.0021 |

| Stratum | Neurons (n) | Mean gate | SD | 95% CI |
| --- | --- | --- | --- | --- |
| L5 NP | 16,319 | 1.3656 | 0.1892 | ±0.0029 |
| L6 CT | 15,624 | 1.3276 | 0.1507 | ±0.0024 |
| **True projection target cardinality (0–8 targets)** | | | | |
| 0 targets | 48,317 | 1.3737 | 0.1765 | ±0.0016 |
| 1 target | 22,666 | 1.4791 | 0.1986 | ±0.0026 |
| 2 targets | 20,461 | 1.5157 | 0.1929 | ±0.0026 |
| 3 targets | 14,161 | 1.5223 | 0.1909 | ±0.0031 |
| 4 targets | 8,548 | 1.5156 | 0.1858 | ±0.0039 |
| 5 targets | 5,058 | 1.5067 | 0.1816 | ±0.0050 |
| 6 targets | 2,849 | 1.4873 | 0.1748 | ±0.0064 |
| 7 targets | 1,459 | 1.4915 | 0.1696 | ±0.0087 |
| 8 targets | 708 | 1.4855 | 0.1654 | ±0.0122 |

**Part D. Out-of-fold cross-attention reproducibility across all 15 frozen checkpoints (5 folds × 3 seeds; 525 entries)**

| Pairwise checkpoint comparison | Mean Pearson r | SD | Min r | Max r |
| --- | --- | --- | --- | --- |
| Within-fold across seeds (n=15 pairs) | 0.5913 | 0.0674 | 0.4434 | 0.6852 |
| Cross-fold across held-out folds (n=90 pairs) | 0.5241 | 0.0794 | 0.3819 | 0.6925 |

**Table note:** Analyses use OOF attention and gate weights from 15 fold–seed checkpoints (36 PFC sections; 124,829 neurons). Part A reports target-selective tokens and spatial-coordinate attention. Part B compares all 35 tokens between ILA BLA-I+ACB-I dual projectors ($n = 2,016$) and ACB-I-only neurons ($n = 4,042$), including Cohen's d, adjusted significance, attention shifts and sign concordance. Part C summarizes gate values by cortical layer and target count; Part D reports attention correlations between checkpoints.

### Supplementary Table 21

Section-wise ranking and screening performance of dissociated-reference transfer.

| Section | Cells, n | Detected BLA-I, n (%) | AP | AUROC | Observed top-100 hits | Shuffled top-100 hits, mean | ΔHits |
| --- | --- | --- | --- | --- | --- | --- | --- |
| IT_slice_36 | 2,645 | 93 (3.52%) | 0.0650 | 0.6241 | 10 | 6.2 | +3.8 |
| IT_slice_35 | 2,215 | 65 (2.93%) | 0.0381 | 0.5718 | 4 | 3.7 | +0.3 |
| IT_slice_34 | 2,102 | 62 (2.95%) | 0.0640 | 0.6454 | 11 | 4.0 | +7.0 |
| IT_slice_33 | 1,199 | 29 (2.42%) | 0.0493 | 0.6686 | 7 | 2.2 | +4.8 |
| IT_slice_32 | 1,413 | 43 (3.04%) | 0.0546 | 0.5689 | 6 | 2.4 | +3.6 |
| IT_slice_31 | 1,677 | 69 (4.11%) | 0.0423 | 0.5360 | 2 | 2.9 | −0.9 |
| IT_slice_30 | 2,353 | 117 (4.97%) | 0.0822 | 0.5926 | 10 | 4.8 | +5.2 |
| IT_slice_29 | 2,301 | 144 (6.26%) | 0.1029 | 0.5749 | 14 | 9.2 | +4.8 |
| IT_slice_28 | 1,888 | 120 (6.36%) | 0.0939 | 0.6166 | 13 | 7.3 | +5.7 |
| IT_slice_27 | 2,216 | 140 (6.32%) | 0.0969 | 0.5857 | 10 | 7.6 | +2.4 |
| IT_slice_26 | 2,113 | 117 (5.54%) | 0.0792 | 0.6170 | 9 | 4.4 | +4.6 |
| IT_slice_25 | 2,551 | 142 (5.57%) | 0.0947 | 0.6238 | 12 | 4.0 | +8.0 |
| IT_slice_24 | 2,581 | 200 (7.75%) | 0.0991 | 0.5865 | 14 | 8.0 | +6.0 |
| IT_slice_23 | 3,027 | 248 (8.19%) | 0.1159 | 0.6317 | 11 | 9.4 | +1.6 |
| IT_slice_22 | 3,400 | 185 (5.44%) | 0.0851 | 0.6244 | 13 | 5.2 | +7.8 |
| IT_slice_21 | 3,161 | 318 (10.06%) | 0.1484 | 0.6466 | 14 | 11.7 | +2.3 |
| IT_slice_20 | 4,164 | 322 (7.73%) | 0.1155 | 0.6329 | 13 | 8.6 | +4.4 |
| IT_slice_19 | 4,356 | 331 (7.60%) | 0.1378 | 0.6832 | 22 | 7.8 | +14.2 |
| IT_slice_18 | 4,419 | 451 (10.21%) | 0.1819 | 0.6746 | 23 | 11.6 | +11.4 |
| IT_slice_17 | 4,701 | 469 (9.98%) | 0.1831 | 0.6925 | 20 | 15.6 | +4.4 |
| IT_slice_16 | 4,034 | 428 (10.61%) | 0.1680 | 0.6502 | 22 | 10.3 | +11.7 |
| IT_slice_15 | 4,271 | 518 (12.13%) | 0.2162 | 0.6851 | 28 | 13.2 | +14.8 |
| IT_slice_14 | 4,754 | 740 (15.57%) | 0.2628 | 0.6825 | 33 | 22.6 | +10.4 |
| IT_slice_13 | 4,543 | 709 (15.61%) | 0.3110 | 0.7222 | 43 | 21.2 | +21.8 |
| IT_slice_12 | 3,891 | 499 (12.82%) | 0.2182 | 0.6700 | 28 | 15.1 | +12.9 |
| IT_slice_11 | 5,659 | 809 (14.30%) | 0.2574 | 0.6986 | 37 | 22.4 | +14.6 |
| IT_slice_10 | 4,689 | 920 (19.62%) | 0.3221 | 0.6821 | 41 | 28.4 | +12.6 |
| IT_slice_09 | 4,071 | 590 (14.49%) | 0.2616 | 0.6936 | 36 | 18.3 | +17.7 |
| IT_slice_08 | 5,351 | 899 (16.80%) | 0.2747 | 0.6720 | 33 | 27.2 | +5.8 |
| IT_slice_07 | 4,350 | 755 (17.36%) | 0.3022 | 0.6870 | 36 | 31.6 | +4.4 |
| IT_slice_06 | 4,343 | 860 (19.80%) | 0.3133 | 0.6574 | 42 | 25.9 | +16.1 |
| IT_slice_05 | 4,476 | 934 (20.87%) | 0.3436 | 0.6574 | 49 | 28.0 | +21.0 |
| IT_slice_04 | 3,893 | 631 (16.21%) | 0.2966 | 0.6851 | 48 | 23.8 | +24.2 |
| IT_slice_03 | 3,989 | 768 (19.25%) | 0.3194 | 0.6529 | 45 | 24.6 | +20.4 |
| IT_slice_02 | 4,652 | 1,022 (21.97%) | 0.3717 | 0.6658 | 52 | 26.0 | +26.0 |
| IT_slice_01 | 3,381 | 811 (23.99%) | 0.3788 | 0.6374 | 53 | 34.6 | +18.4 |
| **Overall** | **124,829** | **15,558 (12.46%)** | **0.1819** | **0.6444** | **864** | **509.7** | **+354.3** |

**Table note**: Data are 36 SPIDER-Seq PFC sections from a single mouse brain, ordered by frozen posterior-to-anterior rank; sections are not independent animal replicates. The reference-only logistic model used BLA-I labels and binary detection (>0) of 32 shared RNA genes from dissociated cells. Spatial BLA-I labels were withheld during fitting and scoring and used only after predictions were frozen. AP (average precision) and AUROC were computed within each section; Overall gives their 36-section equal-weight means. Overall cell and detected counts are summed; its percentage is the pooled detected fraction. Both conditions shortlist 100 cells per section with stable cell-ID tie breaking. Shuffled hits average 20 independently refitted within-mouse label shuffles preserving each mouse’s positive count; Overall averages their cross-section totals. ΔHits is observed hits minus shuffled mean, calculated before rounding. Non-detection does not establish biological absence of projection.

### Supplementary Table 22

Performance of reference-only and spatially supervised models for withheld projection targets

| Target | Model | Aggregation | Mean within-section ranking | | Fixed-budget screening | |
| --- | --- | --- | --- | --- | --- | --- |
| | | | **AP** | **AUROC** | **Detected hits** | **Precision @100** |
| BLA-I | Reference-only neural | Seed-wise metrics | 0.177277 | 0.643097 | 859.00 | 0.238611 |
| BLA-I | Joint CoProjNet | Seed-wise metrics | 0.180660 | 0.646998 | 894.33 | 0.248426 |
| BLA-I | Reference-only neural | Ensemble scores | 0.177469 | 0.645363 | 861 | 0.239167 |
| BLA-I | Joint CoProjNet | Ensemble scores | 0.181015 | 0.648828 | 895 | 0.248611 |
| BLA-I | Reference-only logistic | Single fitted model | 0.181870 | 0.644367 | 864 | 0.240000 |
| BLA-I | Reference-only XGBoost | Ensemble scores | 0.182382 | 0.643954 | 982 | 0.272778 |
| ACB-I | Reference-only neural | Seed-wise metrics | 0.266879 | 0.709545 | 1,265.67 | 0.351574 |
| ACB-I | Joint CoProjNet | Seed-wise metrics | 0.269919 | 0.713655 | 1,301.67 | 0.361574 |
| ACB-I | Reference-only neural | Ensemble scores | 0.266854 | 0.709538 | 1,263 | 0.350833 |
| ACB-I | Joint CoProjNet | Ensemble scores | 0.269928 | 0.713701 | 1,303 | 0.361944 |
| ACB-I | Reference-only logistic | Single fitted model | 0.268475 | 0.706746 | 1,272 | 0.353333 |
| ACB-I | Reference-only XGBoost | Ensemble scores | 0.280745 | 0.707632 | 1,402 | 0.389444 |

**Table note:** AP, average precision; AUROC, area under the receiver operating characteristic curve. Each target was hidden separately from all spatial training and validation labels; the other 14 spatial targets provided auxiliary supervision for Joint CoProjNet. Evaluation used the same 124,829 cells in 36 held-out sections. AP and AUROC were calculated within each section and averaged equally across sections. Seed-wise metrics were calculated separately for seeds 42, 43 and 44 and then averaged across seeds; detected hits in these rows are mean totals across seeds and can be fractional. Ensemble scores were the equal-weight cell-level mean of the three seed scores before ranking and evaluation. Logistic regression was a single frozen fit, not a three-seed ensemble; its row is reported once per target. Each model shortlisted 100 cells per section (3,600 in total), using descending score and ascending stable cell ID for ties. Detected hits are shortlisted cells with an experimentally detected target label; Precision@100 is the total detected hits divided by 3,600. Spatial target labels were used only after scores were frozen. BLA-I Joint has lower AP but more detected hits than logistic regression; these are distinct screening outcomes. Reference-only XGBoost used 32 shared RNA detection features, inherited benchmark parameters and source-validation AP for boosting-round selection. The three source-fitted seed scores were averaged before spatial evaluation, using the same candidate budget and tie rule.

### Supplementary Table 23

Seed-wise paired effects of spatial auxiliary supervision on withheld-target prediction

| Target | Seed | Mean within-section AP | | | Mean within-section AUROC | | | Detected hits at top 100 | | |
|---|---|---|---|---|---|---|---|---|---|---|
| | | **Neural** | **Joint** | **ΔAP** | **Neural** | **Joint** | **ΔAUROC** | **Neural** | **Joint** | **ΔHits** |
| BLA-I | 42 | 0.174451 | 0.175905 | +0.001454 | 0.634922 | 0.638366 | +0.003444 | 845 | 866 | +21 |
| BLA-I | 43 | 0.177934 | 0.187949 | +0.010015 | 0.644920 | 0.659425 | +0.014505 | 869 | 938 | +69 |
| BLA-I | 44 | 0.179446 | 0.178125 | −0.001321 | 0.649451 | 0.643203 | −0.006247 | 863 | 879 | +16 |
| ACB-I | 42 | 0.267342 | 0.268524 | +0.001182 | 0.710138 | 0.712142 | +0.002004 | 1,265 | 1,291 | +26 |
| ACB-I | 43 | 0.266189 | 0.270121 | +0.003932 | 0.708460 | 0.713777 | +0.005317 | 1,264 | 1,305 | +41 |
| ACB-I | 44 | 0.267106 | 0.271112 | +0.004006 | 0.710036 | 0.715046 | +0.005010 | 1,268 | 1,309 | +41 |

**Table note:** AP, average precision; AUROC, area under the receiver operating characteristic curve. Neural and Joint denote Reference-only neural and Joint CoProjNet, respectively. The two models used paired seeds 42, 43 and 44. AP and AUROC were calculated within each of the 36 held-out sections and averaged equally; detected hits are the cross-section total among 100 shortlisted cells per section (3,600 candidates per model and seed). Each difference (Δ) is Joint minus Neural, computed from unrounded values. Negative differences are retained. Seeds are training sensitivities, not independent animals or biological replicates; no significance test or confidence interval is implied.

### Supplementary Table 24

Anatomical distribution of whole-section top-100 candidates and detected hits

| Region | Cell coverage | | Candidates | | Detected hits | | Exclusive detected hits | | Differences | |
|---|---|---|---|---|---|---|---|---|---|---|
| | **Evaluated cells** | **Detected cells** | **Neural** | **Joint** | **Neural** | **Joint** | **Joint only** | **Neural only** | **ΔHits** | **ΔCandidates** |
| MOs | 48,104 | 5,720 | 1,129 | 994 | 249 | 254 | 50 | 45 | +5 | −135 |
| ACAd | 13,998 | 1,444 | 308 | 300 | 59 | 62 | 10 | 7 | +3 | −8 |
| ACAv | 3,799 | 92 | 119 | 148 | 5 | 7 | 3 | 1 | +2 | +29 |
| PL | 19,256 | 2,572 | 465 | 495 | 168 | 177 | 30 | 21 | +9 | +30 |
| ILA | 26,467 | 3,459 | 1,000 | 1,098 | 225 | 233 | 35 | 27 | +8 | +98 |
| DP | 4,563 | 573 | 327 | 309 | 54 | 53 | 11 | 12 | −1 | −18 |
| ORBm | 8,642 | 1,698 | 252 | 256 | 101 | 109 | 20 | 12 | +8 | +4 |
| **Overall** | **124,829** | **15,558** | **3,600** | **3,600** | **861** | **895** | **159** | **125** | **+34** | **0** |

**Table note:** All values describe the BLA-I experiment using frozen three-seed ensemble scores. Regions follow Allen PFC annotations. For each section, 100 candidates were selected globally before anatomical decomposition; totals cover 36 sections. Evaluated and detected cells are the regional population and its experimentally detected BLA-I subset. Joint and Neural denote Joint CoProjNet and Reference-only neural. Exclusive detected hits are experimentally detected cells shortlisted by only the named model. ΔHits = Joint hits − Neural hits; ΔCandidates = Joint candidates − Neural candidates. Overall is the sum of the seven regional count rows; the frozen Unassigned category contains no cells. Regional candidate allocation differences do not establish improved discrimination within a region, and raw hit counts are not biological enrichment.

### Supplementary Table 25

Anatomy-matched local ranking performance and evaluation coverage

| Region | Evaluation coverage and budget | | | Detected hits | | | Mean local AP | | |
|---|---|---|---|---|---|---|---|---|---|
| | **Sections valid/present** | **Groups valid/total** | **Local budget** | **Neural** | **Joint** | **ΔHits** | **Neural** | **Joint** | **ΔAP** |
| MOs | 36/36 | 71/72 | 4,808 | 1,178 | 1,121 | −57 | 0.196969 | 0.198873 | +0.001904 |
| ACAd | 27/35 | 51/70 | 1,149 | 261 | 261 | 0 | 0.225741 | 0.227241 | +0.001500 |
| ACAv | 2/9 | 2/18 | 73 | 5 | 4 | −1 | 0.079272 | 0.060575 | −0.018698 |
| PL | 26/27 | 48/54 | 1,830 | 510 | 522 | +12 | 0.235125 | 0.243333 | +0.008209 |
| ILA | 20/30 | 40/60 | 2,380 | 616 | 647 | +31 | 0.234630 | 0.238393 | +0.003763 |
| DP | 14/19 | 14/38 | 162 | 75 | 76 | +1 | 0.496372 | 0.504385 | +0.008013 |
| ORBm | 11/11 | 22/22 | 874 | 305 | 311 | +6 | 0.320950 | 0.333228 | +0.012279 |
| **Overall** | **36/36** | **248/334** | **11,276** | **2,950** | **2,942** | **−8** | **0.212030** | **0.216068** | **+0.004038** |

**Table note:** All values describe the BLA-I experiment using frozen three-seed ensemble scores. A physical group is section × PFC subregion × hemisphere. An eligible group contains at least 10 experimentally detected and 10 not-detected cells and complete paired predictions. Of 334 physical groups, 248 are eligible, covering all 36 sections; valid/present sections and valid/total groups show unequal regional support. Each model receives $K = \text{ceil}(N/10)$ candidates within each eligible group, where $N$ is its evaluable cell count. The budget column is the sum for one model, not the combined budget for two models. Hits are summed counts. Local AP is first averaged equally across eligible groups within a section and then equally across eligible sections; region rows apply this hierarchy within that region. The Overall AP uses all eligible groups within each section and then equal section weights; it is not a pooled-cell AP or a mean of regional APs. Δ = Joint minus Neural, using unrounded values. Matched-local screening did not retain an overall hit advantage (−8), despite a positive AP difference. ILA provides a descriptive positive follow-up signal, not a validated new mechanism. Whole-section top-100 and local 10% screening have different budgets and evaluation support, so their absolute hit totals must not be compared directly.

### Supplementary Table 26

Anatomical distribution and cross-reference support of ENTl-I candidate cells.

| Region | Screenable cells | Candidate count | | | Relative allocation | | | Strict consensus candidates | Sections represented | Descriptive priority |
|---|---|---|---|---|---|---|---|---|---|---|
| | | **Pooled** | **Adult2** | **Adult3** | **Pooled** | **Adult2** | **Adult3** | | | |
| **A. Joint CoProjNet** | | | | | | | | | | |
| MOs | 48,104 | 688 | 625 | 971 | 0.496 | 0.451 | 0.700 | 268 | 36 | No |
| ACAd | 13,998 | 286 | 280 | 392 | 0.708 | 0.694 | 0.971 | 144 | 35 | No |
| ACAv | 3,799 | 226 | 230 | 192 | 2.063 | 2.099 | 1.752 | 120 | 9 | Yes |
| PL | 19,256 | 554 | 521 | 594 | 0.998 | 0.938 | 1.070 | 267 | 27 | No |
| **ILA** | **26,467** | **1,203** | **1,289** | **935** | **1.576** | **1.689** | **1.225** | **534** | **30** | **Yes** |
| DP | 4,563 | 331 | 367 | 217 | 2.515 | 2.789 | 1.649 | 109 | 19 | Yes |
| ORBm | 8,642 | 312 | 288 | 299 | 1.252 | 1.156 | 1.200 | 151 | 11 | Yes |
| **Total** | **124,829** | **3,600** | **3,600** | **3,600** | — | — | — | **1,593 (44.25%)** | **36** | — |
| **B. Reference-only neural** | | | | | | | | | | |
| MOs | 48,104 | 683 | 563 | 966 | 0.492 | 0.406 | 0.696 | 286 | 36 | No |
| ACAd | 13,998 | 275 | 265 | 388 | 0.681 | 0.656 | 0.961 | 155 | 34 | No |
| ACAv | 3,799 | 222 | 251 | 189 | 2.026 | 2.291 | 1.725 | 126 | 9 | Yes |
| PL | 19,256 | 562 | 515 | 596 | 1.012 | 0.927 | 1.073 | 280 | 27 | No |
| **ILA** | **26,467** | **1,214** | **1,332** | **940** | **1.590** | **1.745** | **1.232** | **568** | **30** | **Yes** |
| DP | 4,563 | 329 | 371 | 213 | 2.500 | 2.819 | 1.619 | 116 | 19 | Yes |
| ORBm | 8,642 | 315 | 303 | 308 | 1.264 | 1.216 | 1.236 | 167 | 11 | Yes |
| **Total** | **124,829** | **3,600** | **3,600** | **3,600** | — | — | — | **1,698 (47.17%)** | **36** | — |
| **C. Reference-only XGBoost** | | | | | | | | | | |
| MOs | 48,104 | 772 | 886 | 968 | 0.556 | 0.639 | 0.698 | 104 | 29 | No |
| ACAd | 13,998 | 293 | 335 | 288 | 0.726 | 0.830 | 0.713 | 51 | 24 | No |
| ACAv | 3,799 | 247 | 214 | 224 | 2.254 | 1.953 | 2.045 | 62 | 9 | Yes |
| PL | 19,256 | 501 | 505 | 527 | 0.902 | 0.909 | 0.949 | 79 | 24 | No |
| **ILA** | **26,467** | **1,215** | **1,169** | **1,104** | **1.592** | **1.532** | **1.446** | **245** | **28** | **Yes** |
| DP | 4,563 | 303 | 300 | 222 | 2.303 | 2.280 | 1.687 | 35 | 12 | Yes |
| ORBm | 8,642 | 269 | 191 | 267 | 1.079 | 0.766 | 1.071 | 32 | 8 | No |
| **Total** | **124,829** | **3,600** | **3,600** | **3,600** | — | — | — | **608 (16.89%)** | **36** | — |

**Table note:** ENTl-I was not assayed in the spatial panel. Each model used pooled Adult2 + Adult3, Adult2-only and Adult3-only references, with three-seed mean scores selecting 100 candidates per section (36 sections; 3,600 per setting); score ties followed stable cell IDs. Relative allocation is (regional candidates/3,600)/(regional screenable cells/124,829). Strict consensus requires shared selection across all three reference settings, support from at least two pooled seeds and two paired single-reference seeds, and informative nonconstant rankings. Descriptive priority requires allocation $>1$ in all three settings, strict candidates in at least three sections, and allocation $>1$ in both single-animal references for at least two paired seeds. Parentheses in total rows give strict consensus as a percentage of 3,600 pooled candidates. Total sections count distinct sections and are not sums of regional counts. Relative allocation and priority are reported by region; dashes mark the corresponding total cells. Spatial auxiliary supervision applies to Joint CoProjNet.

### Supplementary Table 27

Region-wise reconstructed axonal evidence for projections to ENTl

| Region | Spatial ENTl-I candidates | External ION reconstruction evidence | | | | Morphology audit | |
|---|---|---|---|---|---|---|---|
| | **Strict consensus** | **Matrix-evaluable neurons** | **Ipsilateral ENTl arbor-positive** | **Contralateral ENTl arbor-positive** | **Identified source brains** | **Strictly evaluable morphologies** | **Neurons with ≥2 ipsilateral ENTl endpoints** |
| **ILA** | **534** | **149** | **11** | **2** | **33** | **13** | **2** |
| ORBm | 151 | 514 | 65 | 27 | 46 | 10 | 4 |
| ACAv | 120 | 712 | 6 | 8 | 35 | 7 | 2 |
| PL | 267 | 1,094 | 45 | 38 | 74 | 10 | 5 |
| ACAd | 144 | 764 | 22 | 29 | 74 | 8 | 3 |
| MOs | 268 | 661 | 43 | 31 | 96 | 10 | 4 |
| DP | 109 | 0 | N/A | N/A | 0 | 0 | N/A |

**Table note:** Spatial ENTl-I strict-consensus counts are Joint CoProjNet ENTl-I spatial candidates; ENTl-I was not assayed in the spatial panel. Spatial ENTl-I candidate and external ION reconstructions are different cells from different datasets and have different denominators. Arbor-positive denotes nonzero reconstructed axonal arbor signal, not an endpoint count, a synapse count or a projecting-neuron prevalence. Strictly evaluable morphologies passed the frozen cross-file, soma/source-region and coordinate QC. Endpoint counts concern reconstructed axonal leaves, not biologically confirmed terminals or synapses. Morphologies were acquired as a targeted subset; their counts cannot estimate population projection rates. Identified source brains are distinct official brain records among matrix-evaluable neurons in each region, not animal replicates for statistical testing; brain records can be shared across regions. DP has no ION reconstruction coverage: coverage counts are zero and unassessed projection outcomes are N/A. This is source-region anatomical support, not same-cell validation of spatial ENTl-I predictions. No correlation or significance analysis was performed.

### Supplementary Table 28

Audited single-neuron morphology and reconstructed endpoint evidence in ILA

| Neuron ID | Source brain ID | Soma hemisphere | ENTl endpoints | | | ENTm endpoints | PERI endpoints |
|---|---|---|---|---|---|---|---|
| | | | **Ipsilateral** | **Interior ipsilateral** | **Contralateral** | **Ipsilateral** | **Ipsilateral** |
| **192311_101** | **192311** | **1** | **3** | **3** | **5** | **0** | **1** |
| 192311_109 | 192311 | 1 | 0 | 0 | 0 | 0 | 0 |
| 193869_012 | 193869 | 1 | 0 | 0 | 0 | 0 | 0 |
| 195788_038 | 195788 | 1 | 0 | 0 | 0 | 0 | 0 |
| 195788_042 | 195788 | 1 | 0 | 0 | 0 | 0 | 0 |
| 195788_054 | 195788 | 1 | 0 | 0 | 0 | 0 | 0 |
| 195788_066 | 195788 | 1 | 0 | 0 | 0 | 0 | 0 |
| 195788_067 | 195788 | 1 | 0 | 0 | 12 | 0 | 0 |
| 195838_068 | 195838 | 1 | 0 | 0 | 0 | 0 | 0 |
| 195838_078 | 195838 | 1 | 0 | 0 | 0 | 0 | 0 |
| 195838_079 | 195838 | 1 | 0 | 0 | 0 | 0 | 0 |
| **200295_031** | **200295** | **1** | **9** | **9** | **0** | **0** | **0** |
| 201762_039 | 201762 | 2 | 1 | 0 | 0 | 0 | 0 |

**Table note:** Thirty-one ILA morphologies underwent targeted review; 13 passed strict cross-file and source-region QC and are listed, including true zero-endpoint records. Three have at least one ipsilateral ENTl endpoint; two have at least two, and both retain at least two after exclusion of a one-voxel CCF2017 boundary band (25 μm). Interior endpoints are those retained by this frozen boundary exclusion. Ipsilateral and contralateral refer to the soma hemisphere; hemisphere 1 or 2 is the frozen atlas hemisphere code. The 0.1 μm root-to-published-soma numerical consistency threshold is distinct from the 25 μm atlas voxel size. These are reconstructed axonal endpoints, not synapses confirmed by synaptic labeling. Source brain IDs were verified against official source records and the documented lookup audit, not inferred from filenames. The Figure 6i examples belong to two different official brains. Bold marks those two displayed examples. These reconstructed neurons are independent anatomical records and are not individually paired with spatial ENTl-I candidate cells. The full 31-record ILA review and 81-record SWC QC set (58 passing, 23 unconfirmed) are retained in Source Data; unconfirmed morphologies are not treated as zero-endpoint neurons. Soma AP/DV/ML coordinates are retained in Source Data.

### Supplementary Table 29

Bidirectional cross-animal evaluation and retrograde co-labeling structure on 3D central amygdala (CeA) EASI-FISH.

**Part A. Pooled bidirectional cross-animal evaluation across 29,509 CeA neurons (3 seeds averaged per cell)**

| Model | Macro AUC | PBN AUC | SNlat AUC | BNST AUC | vlPAG AUC | PCRt AUC | Macro AP | PBN AP | SNlat AP | BNST AP | vlPAG AP | PCRt AP |
|---|---|---|---|---|---|---|---|---|---|---|---|---|
| CoProjNet (Full) | 72.68 | 82.92 | 60.13 | 79.99 | 67.58 | 72.79 | 4.83 | 16.08 | 1.21 | 2.62 | 1.37 | 2.90 |
| CoProjNet (Gene-only) | 71.15 | 85.46 | 63.63 | 72.81 | 62.88 | 70.96 | 5.60 | 20.67 | 1.65 | 1.86 | 1.13 | 2.68 |
| MLP (Matched) | 72.88 | 84.85 | 66.61 | 76.52 | 65.03 | 71.40 | 5.83 | 20.29 | 1.45 | 3.63 | 1.20 | 2.59 |
| SPIDER-Seq | 66.83 | 82.89 | 58.31 | 74.34 | 57.24 | 61.36 | 4.73 | 17.91 | 1.16 | 2.22 | 1.05 | 1.33 |

**Part B. Direction-specific cross-animal generalization (mean ± SD across 3 random seeds)**

| Direction | Model | Macro AUROC (%) | Macro AUPRC (%) | PBN AUC | SNlat AUC | BNST AUC | vlPAG AUC | PCRt AUC |
|---|---|---|---|---|---|---|---|---|
| ANM_1 → ANM_2 | CoProjNet (Full) | 71.48 ± 1.86 | 4.80 ± 0.50 | 83.30 | 56.92 | 78.67 | 63.41 | 75.11 |
| ANM_1 → ANM_2 | CoProjNet (Gene-only) | 69.59 ± 0.37 | 5.76 ± 0.10 | 84.75 | 59.35 | 69.38 | 62.03 | 72.46 |
| ANM_1 → ANM_2 | MLP (Matched) | 71.27 ± 0.92 | 5.97 ± 0.61 | 85.07 | 66.87 | 70.38 | 57.68 | 76.37 |
| ANM_1 → ANM_2 | SPIDER-Seq | 67.48 ± 1.38 | 5.45 ± 0.30 | 85.20 | 60.50 | 76.38 | 58.65 | 56.66 |
| ANM_2 → ANM_1 | CoProjNet (Full) | 72.16 ± 1.29 | 6.08 ± 0.40 | 80.93 | 63.63 | 79.93 | 68.90 | 67.40 |
| ANM_2 → ANM_1 | CoProjNet (Gene-only) | 70.95 ± 0.56 | 6.85 ± 0.70 | 86.17 | 67.19 | 75.04 | 59.81 | 66.53 |
| ANM_2 → ANM_1 | MLP (Matched) | 72.82 ± 0.46 | 6.25 ± 0.07 | 83.80 | 66.55 | 78.63 | 68.63 | 66.48 |
| ANM_2 → ANM_1 | SPIDER-Seq | 68.77 ± 0.93 | 4.84 ± 0.11 | 82.26 | 60.79 | 72.48 | 62.07 | 66.25 |

**Part C. CeA retrograde co-labeling matrix: conditional probability P(column | row) and dual-labeled counts (n = 29,509)**

| Anchor target (row) | PBN | SNlat | BNST | vlPAG | PCRt |
|---|---|---|---|---|---|
| PBN | n=1,305 (4.42%) | 5.8% (76) | 0.1% (1) | 3.8% (49) | 10.1% (132) |
| SNlat | 30.6% (76) | n=248 (0.84%) | 0.0% (0) | 8.5% (21) | 8.5% (21) |
| BNST | 0.4% (1) | 0.0% (0) | n=223 (0.76%) | 11.2% (25) | 2.2% (5) |

| Anchor target (row) | PBN | SNlat | BNST | vlPAG | PCRt |
| --- | --- | --- | --- | --- | --- |
| vlPAG | 21.7% (49) | 9.3% (21) | 11.1% (25) | n=226 (0.77%) | 5.3% (12) |
| PCRt | 45.4% (132) | 7.2% (21) | 1.7% (5) | 4.1% (12) | n=291 (0.99%) |

**Table note:** The dataset contains 29,509 neurons from two mice, 29 genes, 3D block-normalized coordinates and retrograde labels for five targets. Models are evaluated by bidirectional animal holdout (ANM_1 → ANM_2 and ANM_2 → ANM_1; three seeds per direction). Parts A and B provide pooled and direction-specific AUROC/AUPRC; Part C gives target prevalence and pairwise conditional co-labeling probabilities P(column | row), with dual-labeled cell counts.

### Supplementary Table 30

Cross-animal projection prevalence recovery across 22 published CeA EASI-FISH molecular cell clusters.

**Part A. Cross-animal cluster-level prevalence correlation across all 22 CeA EASI-FISH molecular clusters**

| Target | CoProjNet Full r | Full P | Gene-only r | Gene-only P | SPIDER-Seq r | SPIDER-Seq P |
|---|---|---|---|---|---|---|
| PBN | 0.751 | $5.55×10^{-5}$ | 0.841 | $9.52×10^{-7}$ | 0.894 | $2.12×10^{-8}$ |
| SNlat | 0.429 | 0.047 | 0.606 | 0.0028 | 0.673 | $6.04×10^{-4}$ |
| BNST | 0.729 | $1.21×10^{-4}$ | 0.716 | $1.76×10^{-4}$ | 0.672 | $6.11×10^{-4}$ |
| vlPAG | 0.807 | $5.62×10^{-6}$ | 0.880 | $6.98×10^{-8}$ | 0.738 | $8.84×10^{-5}$ |
| PCRt | 0.687 | $4.11×10^{-4}$ | 0.762 | $3.72×10^{-5}$ | 0.666 | $7.10×10^{-4}$ |

**Part B. Observed versus CoProjNet (Full) predicted projection prevalence (%) across all 22 CeA clusters**

| Cluster | Cells (n) | PBN Obs | PBN Pred | SNlat Obs | SNlat Pred | BNST Obs | BNST Pred | vlPAG Obs | vlPAG Pred | PCRt Obs | PCRt Pred |
|---|---|---|---|---|---|---|---|---|---|---|---|
| C1 | 342 | 8.77 | 23.68 | 0.58 | 9.92 | 0.00 | 6.54 | 1.46 | 16.22 | 3.51 | 14.42 |
| C2 | 963 | 2.39 | 15.99 | 0.10 | 5.87 | 0.31 | 7.38 | 1.97 | 14.25 | 0.42 | 10.00 |
| C3 | 1,293 | 32.48 | 32.24 | 4.49 | 12.50 | 0.23 | 6.40 | 1.47 | 11.58 | 3.63 | 11.79 |
| C4 | 112 | 0.89 | 10.66 | 0.89 | 6.19 | 0.89 | 8.06 | 0.00 | 5.52 | 0.00 | 9.11 |
| C5 | 1,507 | 0.13 | 4.56 | 0.60 | 4.75 | 0.00 | 3.95 | 0.00 | 4.38 | 0.20 | 5.20 |
| C6 | 2,390 | 0.38 | 6.25 | 0.00 | 4.01 | 0.25 | 7.28 | 0.00 | 4.71 | 0.21 | 5.30 |
| C7 | 553 | 0.36 | 14.11 | 7.96 | 9.33 | 0.00 | 4.29 | 0.36 | 11.06 | 0.00 | 8.50 |
| C8 | 1,926 | 0.31 | 5.77 | 0.21 | 4.19 | 0.26 | 6.55 | 0.26 | 5.27 | 0.16 | 5.37 |
| C9 | 122 | 2.46 | 21.04 | 0.82 | 10.20 | 0.00 | 12.43 | 4.92 | 17.99 | 0.82 | 13.09 |
| C10 | 1,206 | 0.75 | 6.29 | 0.58 | 4.84 | 1.49 | 9.71 | 0.25 | 4.36 | 0.08 | 6.12 |
| C11 | 922 | 8.03 | 26.15 | 0.98 | 9.78 | 0.76 | 9.60 | 3.04 | 18.72 | 3.69 | 15.03 |
| C12 | 786 | 2.93 | 14.09 | 1.02 | 7.09 | 0.25 | 8.99 | 0.25 | 6.77 | 0.76 | 9.04 |
| C13 | 2,361 | 1.23 | 10.17 | 0.04 | 6.34 | 2.92 | 14.89 | 0.80 | 6.54 | 0.38 | 8.72 |
| C14 | 353 | 3.97 | 23.67 | 0.57 | 10.03 | 0.28 | 6.42 | 0.28 | 13.94 | 0.28 | 11.97 |
| C15 | 425 | 2.35 | 20.67 | 0.24 | 10.59 | 0.47 | 10.19 | 0.00 | 7.97 | 0.24 | 13.97 |
| C16 | 3,785 | 11.70 | 26.78 | 1.48 | 12.26 | 0.69 | 7.16 | 2.03 | 11.39 | 2.51 | 14.50 |
| C17 | 1,117 | 2.06 | 11.54 | 0.09 | 5.59 | 0.98 | 8.55 | 0.18 | 6.48 | 0.45 | 7.86 |
| C18 | 896 | 4.02 | 18.48 | 0.45 | 8.41 | 0.67 | 6.93 | 0.67 | 10.41 | 1.45 | 10.39 |
| C19 | 672 | 5.06 | 15.34 | 0.45 | 7.48 | 2.83 | 12.29 | 1.19 | 8.84 | 1.19 | 10.79 |
| C20 | 2,303 | 0.17 | 6.17 | 0.65 | 6.95 | 0.13 | 5.29 | 0.04 | 4.53 | 0.26 | 5.97 |

| Cluster | Cells (n) | PBN Obs | PBN Pred | SNlat Obs | SNlat Pred | BNST Obs | BNST Pred | vlPAG Obs | vlPAG Pred | PCRt Obs | PCRt Pred |
|---|---|---|---|---|---|---|---|---|---|---|---|
| C21 | 2,478 | 0.40 | 8.52 | 0.28 | 6.39 | 0.32 | 5.39 | 0.16 | 5.58 | 0.20 | 7.02 |
| C22 | 2,997 | 3.34 | 12.12 | 0.47 | 6.75 | 1.10 | 8.18 | 0.63 | 6.79 | 1.07 | 8.79 |

**Table note:** Observed and OOF-predicted projection prevalences are compared across 22 published molecular clusters and five measured targets. Part A reports Pearson correlations for full CoProjNet, gene-only and the SPIDER-Seq baseline; Part B provides cluster sizes and observed and predicted prevalences.

**Supplementary Methods 1–15**
**Supplementary Methods 1**

#### Data preprocessing and feature specification.

We used the publicly available SPIDER-Seq dataset comprising 124,829 cells from 36 consecutive coronal sections of a single mouse prefrontal cortex (PFC) (*11*). The dataset integrates spatially resolved gene expression, three-dimensional anatomical coordinates and projection labels derived from retrograde viral barcode measurements. For model development, the processed data were organized into a gene expression matrix (X_expression_csr.npz), a spatial coordinate matrix (X_spatial.npy) and a binary projection label matrix (target_labels.npy), with corresponding gene and target identities recorded in expression_features.csv and target_schema.csv. All matrices were aligned by cell index to maintain correspondence among molecular, anatomical and projection measurements.

Each cell was represented by expression measurements of 32 neuronal subtype marker genes and three anatomical coordinates corresponding to the mediolateral (ML), dorsoventral (DV) and anteroposterior (AP) axes. The spatial features were obtained from the processed fields ML_new, DV_new and AP_new, respectively. Gene features were ordered according to their indices in expression_features.csv, ensuring consistent correspondence between input columns and gene-specific model parameters. The 32 genes, in model input order, were *Pou3f1*, *Rorb*, *S100b*, *Hap1*, *Dio3*, *Cbln2*, *Penk*, *Bdnf*, *Dlk1*, *Otof*, *Sema3d*, *Adamts2*, *Cpne7*, *Tnnc1*, *Nnat*, *Cux2*, *Calb1*, *Etv1*, *Tshz2*, *Deptor*, *Syt6*, *Oprk1*, *Grp*, *Ddit4l*, *Rspo1*, *Fstl5*, *Slc24a2*, *Scn4b*, *Ptn*, *Pcp4*, *Efnb3* and *Cdh13*.

Projection labels were represented by a binary multi-label matrix $Y \in \{0,1\}^{N \times 15}$, where $Y_{ij} = 1$ indicated an observed positive projection label from cell $i$ to target $j$. The 15 target labels were VIS-I, SSp-I, CP-I, AUD-I, RSP-I, BLA-I, ACB-I, AId-I, ECT-I, ACB-C, ECT-C, CP-C, AId-C, RSP-C and

LHA-I, with their input column order defined by target_schema.csv. A cell could have multiple positive labels, reflecting the detection of projection-associated barcodes for multiple targets. Entries encoded as zero were treated as negative labels during training, indicating that no positive label was assigned for the corresponding target in the processed dataset, rather than establishing the anatomical absence of a projection. Projection labels were used only for model supervision and training-derived co-projection graph construction; cell-level prediction inputs consisted exclusively of gene expression and anatomical coordinates.

Gene expression and anatomical coordinates were standardized independently using statistics estimated from the training partition of each cross-validation fold. For a feature $v_k$, the standardized value for cell $i$ was calculated as

$$\tilde{v}_{ik} = \frac{v_{ik} - \mu_k^{\text{train}}}{s_k^{\text{train}}},$$

where

$$\mu_k^{\text{train}} = \frac{1}{N_{\text{train}}} \sum_{i \in \mathcal{I}_{\text{train}}} v_{ik}, \sigma_k^{\text{train}} = \sqrt{\frac{1}{N_{\text{train}}} \sum_{i \in \mathcal{I}_{\text{train}}} \left(v_{ik} - \mu_k^{\text{train}}\right)^2},$$

and $s_k^{\text{train}} = \sigma_k^{\text{train}}$ for nonconstant features and $s_k^{\text{train}} = 1$ otherwise. Expression values were converted to 32-bit floating-point precision before estimating the normalization statistics, which were computed in 64-bit precision. The resulting standardized features were stored in 32-bit precision. Training-derived means and scaling factors were applied unchanged to the corresponding validation and held-out test partitions, preventing information leakage during preprocessing. The section-level data partitions and cross-validation procedure are described in Supplementary Methods 5. This preprocessing applies to the measured-target benchmark; task-specific binary-detection inputs for MERFISH and reference-guided target expansion are described in Supplementary Methods 10–12.

#### Supplementary Methods 2

### Co-projection graph construction

CoProjNet constructed a target-level co-projection graph from the observed multi-label projection patterns in the training data. For each target $j$, the number of positive training cells was defined as $n_j = \sum_{i \in \mathcal{I}_{\text{train}}} Y_{ij}$, and the number of cells jointly labeled positive for targets $j$ and $k$ was $C_{jk} = \sum_{i \in \mathcal{I}_{\text{train}}} Y_{ij} Y_{ik}$. The empirical conditional co-projection probability was then calculated as

$$P_{jk} = \frac{C_{jk}}{n_j},$$

where $P_{jk}$ estimates the probability of a positive label for target $k$ given a positive label for target $j$. Because these probabilities are conditional, the resulting matrix is generally asymmetric. Graph construction required at least one positive training cell for each target.

To obtain a sparse target graph, self-connections were initially excluded and off-diagonal conditional probabilities were thresholded at $\tau = 0.2$:

$$B_{jk} = \begin{cases} 1, & j \neq k \text{ and } P_{jk} \geq \tau, \\ 0, & \text{otherwise.} \end{cases}$$

The retained edges were subsequently reweighted according to the number of neighbors in each adjacency column, followed by the addition of self-loops:

$$A_{jk} = \frac{\alpha B_{jk}}{\sum_{\ell=1}^{15} B_{\ell k} + \varepsilon} + \beta \delta_{jk},$$

where $\alpha = 0.3$ controls the off-diagonal edge weights, $\beta = 1.0$ specifies the self-loop weight, $\varepsilon = 10^{-6}$ ensures numerical stability, and $\delta_{jk}$ denotes the Kronecker delta. Thus, conditional probabilities determine graph connectivity, whereas the retained edges are assigned degree-adjusted weights rather than their original probability values.

The weighted adjacency matrix was normalized for graph convolution as

$$\widehat{\mathbf{A}} = \mathbf{D}^{-1/2}\mathbf{A}^{\top}\mathbf{D}^{-1/2}, D_{jj} = \sum_{k=1}^{15} A_{jk}.$$

Here, the degree matrix $\mathbf{D}$ was calculated from the row sums of $\mathbf{A}$ before transposition. This normalization preserves the directed structure induced by the conditional co-projection probabilities without explicitly symmetrizing the graph. The resulting matrix $\widehat{\mathbf{A}} \in \mathbb{R}^{15 \times 15}$ was used as the fixed adjacency matrix of the graph-based target encoder described in Supplementary Methods 3.

For each cross-validation fold, co-projection statistics and graph adjacency were independently calculated using only the corresponding training labels. Neither validation nor held-out test labels were used to estimate target relationships, threshold edges or determine edge weights. The graph remained fixed during model optimization, while the parameters of the graph-based target encoder were learned from the training data. Because all training seeds shared the same data partitions, they also shared the same training-derived adjacency matrix within each fold.

#### Supplementary Methods 3

### Network architecture and cell-conditioned query construction

CoProjNet encoded standardized gene expression and anatomical coordinates into separate feature tokens. For neuron $i$, the expression value $x_{ik}$ of gene $k$ was transformed into a 64-dimensional token using gene-specific learnable parameters:

$$\mathbf{e}_{ik}^{(g)} = \text{GELU}\left(x_{ik}\mathbf{w}_{k}^{(g)}+\mathbf{b}_{k}^{(g)}\right).$$

The three standardized anatomical coordinates $\mathbf{z}_i \in \mathbb{R}^3$ were independently encoded using the same tokenization operation with coordinate-specific parameters. The resulting 32 gene tokens and three coordinate tokens were concatenated, with gene tokens preceding coordinate tokens, to form $\mathbf{F}_i \in \mathbb{R}^{35\times 64}$. Zero-valued inputs were retained as valid measurements rather than treated as padding.

Projection targets were represented by one-hot identity vectors, forming an initial feature matrix $\mathbf{I}_{15}$. A two-layer graph convolutional network (GCN) encoded these identities using the normalized co-projection adjacency matrix $\widehat{\mathbf{A}}$ defined in Supplementary Methods 2 (*26*, *27*):

$$\mathbf{T} = \widehat{\mathbf{A}}\text{LeakyReLU}\left(\widehat{\mathbf{A}}\mathbf{I}_{15}W_1\right)W_2,$$

where $W_1 \in \mathbb{R}^{15\times 64}$ and $W_2 \in \mathbb{R}^{64\times 64}$ were learnable weight matrices without biases. LeakyReLU used a negative slope of 0.2. The resulting target embeddings $\mathbf{T} \in \mathbb{R}^{15\times 64}$ were shared across neurons and subsequently adapted through cell-specific query conditioning.

To encode anatomical context for query construction, standardized coordinates were augmented with fixed Fourier features (*28*):

$$\boldsymbol{\phi}(\mathbf{z}_i) = \left[\mathbf{z}_i, \sin\left(\frac{2\pi\mathbf{z}_i}{\lambda}\right), \cos\left(\frac{2\pi\mathbf{z}_i}{\lambda}\right)\right],$$

where sine and cosine were applied element-wise and the wavelength was fixed at $\lambda = 4$ in standardized coordinate units. The resulting nine-dimensional representation was processed by a residual spatial network:

$$\mathbf{h}_i = \mathrm{ReLU}\big(W_0\mathbf{z_i} + \mathbf{b_0} + W_{r2}\mathrm{Dropout}\big(\mathrm{GELU}(W_{r1}\boldsymbol{\phi}(\mathbf{z}_i) + \mathbf{b}_{r1})\big) + \mathbf{b}_{r2}\big).$$

The direct coordinate projection mapped three inputs to 32 dimensions, while the Fourier residual branch used dimensions $9 \rightarrow 41 \rightarrow 32$, with a dropout rate of 0.4. The resulting spatial representation $\mathbf{h}_i \in \mathbb{R}^{32}$ was further projected into a shared spatial shift $\mathbf{S}_i \in \mathbb{R}^{64}$. Both the direct and Fourier-derived components contributed to spatial conditioning without incorporating information from neighboring cells.

Target-specific spatial interactions were modeled through a rank-8 transformation of the graph-derived target embeddings and spatial representations:

$$\boldsymbol{\Delta}_{ij} = W_o\big[(W_t\mathbf{T}_j) \odot (W_s\mathbf{h}_i)\big],$$

where $W_t \in \mathbb{R}^{8\times 64}$, $W_s \in \mathbb{R}^{8\times 32}$ and $W_o \in \mathbb{R}^{64\times 8}$ were bias-free linear transformations. To incorporate molecular information, the gene tokens were mean-pooled into $\mathbf{m}_i = 32^{-1}\sum_{k=1}^{32} \mathbf{e}_{ik}^{(g)}$. The pooled representation was concatenated with the standardized coordinates and passed through a two-layer gating network with dimensions $67 \rightarrow 16 \rightarrow 1$, a ReLU hidden activation and a scaled sigmoid output:

$$g_i = 2\sigma\big(\mathrm{MLP}\,([\mathbf{m}_i, \mathbf{z}_i])\big).$$

The scalar $g_i \in (0,2)$ was shared across all 15 targets of the same neuron and modulated only the target-specific interaction. The final conditioned query was constructed as

$$\mathbf{Q}_{ij} = \mathbf{T}_j + \mathbf{S}_i + g_i\boldsymbol{\Delta}_{ij},$$

yielding $\mathbf{Q}_i \in \mathbb{R}^{15\times 64}$.

The conditioned queries were integrated with molecular and spatial feature tokens using a single multi-head cross-attention block. The 15 target queries served as queries, while the 35 feature tokens served as both keys and values. Attention was computed using two heads, each with a dimension of 32, followed by residual connections, layer normalization and a feed-forward network:

$$
\begin{aligned}
\mathbf{H}_i &= \text{LayerNorm}\left(\mathbf{Q}_i + \text{MHA}\left(\mathbf{Q}_i, \mathbf{F}_i, \mathbf{F}_i\right)\right), \\
\mathbf{R}_i &= \text{LayerNorm}\left(\mathbf{H}_i + \text{FFN}\left(\mathbf{H}_i\right)\right).
\end{aligned}
$$

The feed-forward network had dimensions $64 \rightarrow 128 \rightarrow 64$, with GELU activation and dropout of 0.4 after the hidden activation (*42*). Attention dropout was set to zero. No additional self-attention layers were used. The resulting representations $\mathbf{R}_i \in \mathbb{R}^{15 \times 64}$ were passed to a shared linear prediction head with target-specific biases:

$$
\hat{Y}_{ij} = \sigma\left(\mathbf{w}^{\top} \mathbf{R}_{ij} + b_j\right).
$$

Independent sigmoid activations produced 15 projection probabilities without imposing a mutually exclusive classification constraint. For initialization, the final linear transformations of the Fourier residual branch, shared spatial shift and low-rank interaction output were initialized to zero, as was the final layer of the gating network. Consequently, the initial conditioned queries satisfied $\mathbf{Q}_{ij} = \mathbf{T}_j$, with $g_i = 1$, before the conditioning components were learned. The default architecture contained 49,466 trainable parameters. Additional initialization and optimization details are provided in Supplementary Methods 4.

#### Supplementary Methods 4

### Training objectives and implementation details

CoProjNet was trained using an asymmetric focusing loss to address label imbalance in multi-target projection prediction (*30*). Given a batch of $B$ neurons and $T = 15$ projection targets, let $s_{ij} \in \mathbb{R}$ denote the predicted logit for neuron $i$ and target $j$, and $y_{ij} \in \{0,1\}$ the corresponding observed projection label. The asymmetric loss was defined as

$$\mathcal{L}_{\text{ASL}} = \frac{1}{BT} \sum_{i=1}^{B} \sum_{j=1}^{T} \left[ y_{ij} \text{softplus}\,(-s_{ij}) + (1 - y_{ij}) \sigma(s_{ij})^{\gamma_{\text{neg}}} \text{softplus}\,(s_{ij}) \right],$$

where $\sigma(\cdot)$ denotes the sigmoid function and $\text{softplus}\,(u) = \log\,(1 + e^{u})$. We used $\gamma_{\text{neg}} = 2$ and $\gamma_{\text{pos}} = 0$, reducing the contribution of easily classified negative labels without applying positive-label focusing. No probability margin or clipping was applied, and gradients were propagated through the negative focusing weights. The loss was averaged over all neuron–target pairs in each batch.

To encourage correct relative ordering of projection targets within individual neurons, we introduced a cell-wise pairwise ranking loss (*31*). Let $\mathcal{P}_i = \{j: y_{ij} = 1\}$ and $\mathcal{N}_i = \{j: y_{ij} = 0\}$ denote the positive and negative target sets for neuron $i$, respectively. For neurons containing both positive and negative targets, the ranking loss was calculated as

$$\ell_i^{\text{rank}} = \frac{1}{|\mathcal{P}_i||\mathcal{N}_i|} \sum_{p \in \mathcal{P}_i} \sum_{n \in \mathcal{N}_i} \text{softplus}\,(s_{in} - s_{ip}).$$

This objective encouraged observed positive targets to receive higher logits than negative targets within the same neuron. For neurons without valid positive–negative pairs, including those with exclusively negative or exclusively positive labels, $\ell_i^{\text{rank}}$ was set to zero. The batch-level ranking loss was then defined as

$$\mathcal{L}_{\text{rank}} = \frac{1}{B} \sum_{i=1}^{B} \ell_i^{\text{rank}}.$$

Importantly, neurons without valid pairs remained in the batch averaging denominator and continued to contribute to the classification objective.

The complete training objective combined asymmetric classification and within-neuron ranking:

$$\mathcal{L} = \mathcal{L}_{\mathrm{ASL}} + \lambda_{\mathrm{rank}} \mathcal{L}_{\mathrm{rank}},$$

with $\lambda_{\mathrm{rank}} = 0.05$. Both losses were computed directly from the same prediction logits, without applying a separate sigmoid transformation before loss evaluation. The classification term provided target-wise supervision, whereas the ranking term introduced an additional constraint on relative target scores within individual neurons.

For the primary measured-target benchmark, models were optimized using Adam with a learning rate of $5 \times 10^{-4}$, a batch size of 256 and a maximum of 200 epochs (*32*). The optimizer used the default momentum coefficients $(\beta_1, \beta_2) = (0.9, 0.999)$, $\varepsilon = 10^{-8}$ and zero weight decay, without learning-rate scheduling. At each epoch, prediction probabilities were evaluated on the validation partition, and macro-average precision (macro-AP) was used for checkpoint selection. A checkpoint was updated only when validation macro-AP exceeded the previously retained value by more than $10^{-4}$. Training was stopped after 20 consecutive epochs without such improvement. Binary cross-entropy with logits was also recorded on validation data for monitoring but was not used for checkpoint selection or early stopping. The selected checkpoint was subsequently used for evaluation on the held-out test sections.

Model initialization and training were controlled by predefined random seeds. Gene and coordinate tokenization parameters were initialized from normal distributions with a standard deviation of 0.02, while graph convolutional weights were initialized from uniform distributions bounded by the inverse square root of their output dimensions. The final linear layers of the Fourier residual branch, shared spatial conditioning, low-rank interaction output and expression-guided gating network were initialized to zero. Consequently, initial cell-conditioned queries reduced to the graph-derived target embeddings, with the gating scalar initialized to one. Component-specific deterministic initialization was used to maintain reproducibility across runs. Experiments were repeated using seeds 42, 43 and 44 with identical cross-validation partitions. Python, NumPy and PyTorch random generators were seeded, deterministic PyTorch algorithms were enabled, and cuDNN benchmarking was disabled (*43*, *44*).

#### Supplementary Methods 5

### Cross-validation, baseline models and evaluation metrics

We evaluated CoProjNet using five-fold anteroposterior (AP)-stratified, section-held-out internal cross-validation on 36 prefrontal cortex sections from a single mouse brain. Sections were first ordered by their anatomical positions along the AP axis. Within each consecutive block of five sections, one section was randomly assigned to each of the five fold groups. The remaining section was assigned to the group with the smallest cumulative number of cells. For each outer iteration, one fold group was reserved for evaluation, the next group was used for validation, and the remaining three groups were used for training. Thus, training, validation and evaluation sets contained mutually exclusive sections, and each section was evaluated exactly once across the five outer folds. The same partitions were used for both methods and all three training seeds (42, 43 and 44). Feature normalization and co-projection graph construction used only the training partition of the corresponding fold. Because all sections originated from a single mouse brain, this protocol assessed prediction on held-out sections within the same specimen rather than generalization to independent animals.

We compared CoProjNet with the SPIDER-Seq baseline, implemented as 15 independently trained XGBoost binary classifiers, one per projection target (*11*, *36*). Both methods were fitted from scratch using the same 32 gene expression features, three anatomical coordinates, training-derived normalization parameters and section partitions. CoProjNet checkpoints were selected according to validation macro-average precision (macro-AP), as described in Supplementary Methods 4. For XGBoost, the number of boosting rounds was selected independently for each target by maximizing its validation AP. All model selection procedures were restricted to the corresponding validation partitions, and held-out evaluation labels were not used for training or hyperparameter selection.

The primary evaluation metric was macro-area under the precision–recall curve (macro-AUPRC), implemented as the arithmetic mean of target-wise average precision (AP). For $T = 15$ projection targets, it was defined as

$$\text{Macro-AP} = \frac{1}{|\mathcal{V}|} \sum_{j \in \mathcal{V}} \text{AP}\,(Y_{\cdot j}, \hat{Y}_{\cdot j}),$$

where $\mathcal{V}$ denotes the set of targets containing both positive and negative labels in the evaluated partition. Micro-AUPRC was computed using the same average-precision definition after flattening the cell–target label and prediction matrices. Macro-AUROC was obtained by averaging target-wise AUROC values over valid targets, whereas micro-AUROC was calculated from flattened cell–target pairs. AP and AUROC were calculated from continuous prediction probabilities without applying classification thresholds (*37*, *45*). Additional classification metrics included micro-precision, micro-recall, micro-F1, sample-wise Jaccard similarity and Hamming loss. Sample-wise Jaccard similarity was averaged across all evaluated cells, with empty ground-truth and predicted target sets assigned a value of zero. We additionally evaluated label ranking loss, coverage and one-error using continuous prediction scores. Label ranking loss measured the proportion of incorrectly ordered positive–negative target pairs, distinct from the differentiable training objective in Supplementary Methods 4, and was computed only for cells containing both positive and negative labels. Coverage and one-error were calculated only for cells with at least one positive target. Coverage used one-based ranking depth, including all targets tied at the lowest-scoring positive target, whereas one-error assigned fractional error for ties at the highest prediction score.

For threshold-dependent evaluation, the primary analysis applied a fixed probability threshold of 0.5 to all projection targets. A supplementary analysis independently optimized a single target-shared threshold for each method, outer fold and training seed using the corresponding validation predictions.

Candidate thresholds ranged from 0.01 to 0.99 in increments of 0.01, and the threshold maximizing validation micro-F1 was selected. When multiple thresholds achieved the same micro-F1, the largest threshold was retained. The selected threshold was then applied unchanged to the corresponding held-out evaluation predictions. Threshold optimization was performed separately from model checkpoint or boosting-round selection and did not use held-out labels. The same continuous predictions were used for both threshold policies; consequently, threshold selection affected classification metrics but not AP, AUROC or ranking-based metrics.

Performance was summarized at three complementary levels. For overall evaluation, each metric was first averaged across the three training seeds within each outer fold, followed by equal averaging across the five folds. Standard deviations were calculated from the five seed-averaged fold scores using the sample standard deviation. For target-wise evaluation, held-out predictions from all five folds were pooled within each seed, and metrics were recalculated separately for each projection target before averaging across seeds. For section-wise evaluation, metrics were calculated independently for each held-out section, with macro-averaged scores computed across valid targets and subsequently averaged across seeds. Thus, pooled out-of-fold metrics and fold-averaged metrics were treated as distinct summaries rather than interchangeable estimates. Precision–recall curves displayed in Fig. 2e and Supplementary Fig. 1 were generated from the pooled out-of-fold predictions of seed 42.

All model comparisons were performed on matched held-out cells and projection labels. Paired differences were calculated as CoProjNet minus the SPIDER-Seq-based XGBoost baseline within corresponding fold–seed combinations. Overall paired differences were summarized after averaging across seeds within each fold, with between-fold standard deviations reported descriptively. For the additional section-level uncertainty analysis, paired macro-AP differences were first averaged across seeds for each of the 36 sections. The mean section-level difference was then estimated by weighting all sections equally, and a moving-block bootstrap was applied to the AP-ordered sequence of paired section differences using 2,000 resamples and a block length of three sections. A 95% percentile interval was calculated from the bootstrap distribution, with block lengths of two and four additionally examined as sensitivity analyses. Each XGBoost classifier used the binary logistic objective, histogram tree construction (256 bins), learning rate 0.1, maximum depth 6, minimum child weight 1, full row and column sampling (1.0), L1 penalty 0, L2 penalty 1 and up to 500 boosting rounds with early stopping after 20 rounds without validation AP improvement exceeding $10^{-4}$; because row and feature subsampling were set to 1.0, baseline fits were deterministic across seeds within each fold.

#### Supplementary Methods 6

### Ablation experiments and architectural controls

We conducted ablation experiments to assess the contributions of molecular and anatomical inputs, co-projection graph structure and cell-conditioned target queries. Input ablations compared gene expression alone, spatial coordinates alone and their combination. Graph controls included the empirical co-projection graph, an identity graph without inter-target connections and a target-identity-permuted graph that preserved the original topology and edge weights while disrupting their correspondence with target identities. Projection labels and target identity features were kept unchanged. Three target-identity permutations used graph seeds 3101, 3102 and 3103 with fold-specific deterministic draws. Adjacency rows and columns were permuted together while target labels and one-hot identity order remained unchanged.

To examine the relationship between graph-based target encoding and query conditioning, we employed a $2 \times 2$ factorial design combining real or identity graphs with static or cell-conditioned target queries. Static queries used graph-derived target embeddings without cell-specific conditioning, while retaining molecular and spatial tokens as cross-attention keys and values. For each matched evaluation fold and seed, the interaction was quantified using a difference-in-differences contrast:

$$\Delta_{\mathrm{interaction}} = (M_{\mathrm{RC}} - M_{\mathrm{IC}}) - (M_{\mathrm{RS}} - M_{\mathrm{IS}}),$$

where $M$ denotes macro-AUPRC, R and I indicate real and identity graphs, and C and S indicate conditioned and static queries, respectively.

Additional ablations examined the shared spatial shift, low-rank target–spatial interactions and expression-guided gating. To distinguish architectural effects from model capacity, we included two parameter-matched controls alongside full CoProjNet (49,466 parameters): a widened static-query model expanding the post-attention feed-forward hidden width from 128 to 177 (49,408 parameters) and a pooled multilayer perceptron retaining cell-conditioned queries while replacing cross-attention with learned token- and channel-weighted pooling and a 64->79->64 context MLP (49,481 parameters). Comparisons used matched data partitions, training procedures and evaluation metrics as described in Supplementary Methods 5.

**Supplementary Methods 7**

### Projection cardinality and additional analyses

Observed projection cardinality was $c_i = \sum_{j=1}^{15} Y_{ij}$. The primary strata were one detected target and at least two detected targets; a detailed analysis used cardinalities 1, 2, 3 and at least 4. Zero-positive cells were counted separately in the cohort inventory. Cardinality was used for post hoc evaluation.

The empirical-graph and identity-graph predictions were matched by held-out cell, fold and seed. For each stratification design, macro metrics used a fixed common target set requiring at least 20 positive and 20 negative cells in every fold and every included stratum. Per-target class counts, prevalence and eligibility were retained. The primary contrast was empirical minus identity graph macro-AP. AUROC and AP skill were accompanying measures, with

$$\text{APskill} = \frac{\text{AP} - \pi}{1 - \pi},$$

where $\pi$ was target prevalence in that fold and stratum. The multi-target versus single-target contrast was calculated within each fold–seed pair as $\Delta M_{c \geq 2} - \Delta M_{c=1}$, followed by seed averaging within folds and equal averaging across folds with sample standard deviations. Analyses used the frozen prediction files and retained all stratum-support tables.

#### Supplementary Methods 8

### Spatial mapping and local evaluation

Held-out predictions were joined to cell identities and coordinates. Maps used three-seed mean scores. The representative target maximized equal-section mean AP; its section was nearest the median section AP, with ties resolved by target order and lower AP rank, respectively. This selected CP-I in IT_slice_11.

Within section–hemisphere groups of $n$ eligible cells, DV was converted to fractional average ranks, $(r-1)/(n-1)$, increasing dorsally. CP-I minus ACB-I mean-rank differences were calculated for measured-positive cells and top $\lceil 0.10n \rceil$ score-ranked candidates. Groups required at least 10 detections per target, 10 candidates and two distinct DV positions. Score ties followed ascending cell ID. Hemisphere contrasts were averaged equally within sections.

Full CoProjNet, SPIDER-Seq, gene-only and spatial-only models were compared within section × PFC subregion × hemisphere strata containing at least 10 detected and 10 non-detected cells per target. Eligibility was shared across models. AUROC and AP were averaged across seeds within strata, equally across eligible strata within sections, and equally across sections within targets. Cross-target summaries equally weighted targets evaluable for all models. Whole-section screening selected the 100 highest-scoring cells per section and target using three-seed mean scores, with ties resolved by ascending cell ID. Detected hits were counted as cell – target pairs.

Coarse regional organization was assessed by Spearman correlation between observed section prevalence and mean predicted score, separately from within-stratum discrimination. Anatomically local hidden-target analyses reused these strata and eligibility rules (Supplementary Methods 12).

##### Supplementary Methods 9

#### Contiguous section holdout and adjacency buffering

Three seven-section test blocks occupied zero-based AP ranks 0–6, 14–20 and 29–35. Near and buffered conditions shared seven test and seven validation sections and each used 20 training sections; two sections were reserved or buffered. Roles were assigned from AP order without projection labels.

Near training included immediately adjacent sections. Buffered training excluded adjacent ranks from both training and validation, replacing removed training sections with reserved distant sections. The nearest training rank was one step from the test block in the near condition and at least two steps after buffering. Central-block support was bilateral along the AP series; end-block support was one-sided.

Full and spatial-only models used seeds 42–44 and the training, preprocessing and graph procedures in Supplementary Methods 1–4. Evaluation used matched cells and eligibility rules from Supplementary Methods 8. Metrics were averaged across seeds within strata, then equally across strata within sections and sections within blocks. Buffered-minus-near contrasts were paired within blocks. AP-stratified cross-validation predictions provided a separate reference with distinct training partitions on matched cells. Representative CP-I maps used the eligible section nearest the block center, resolving ties by lower AP rank.

#### Supplementary Methods 10

### Cross-platform MERFISH application

To evaluate cross-platform spatial projection inference, we applied SPIDER-Seq-trained models to the mouse PFC MERFISH dataset of Bhattacherjee et al. (*14*, *46*). The analysis compared MERFISH section 44 with SPIDER-Seq section IT_slice_18 across five shared PFC subregions (MOs, ACAd, PL, ILA and DP). Seventeen shared genes were represented as binary detection features, together with two anatomical coordinates (ML and DV). Dedicated full, gene-only and coordinates-only models were trained on SPIDER-Seq using 22 training, seven validation and seven test sections. Binary detection features and coordinates were standardized using reference-training statistics. For each model and target, validation scores were averaged across three seeds before selecting the F1-maximizing threshold on a 0.01–0.99 grid. The largest threshold within a 10−15 F1 tolerance was retained, and the same threshold was applied to seed-averaged MERFISH scores.

MERFISH coordinates were aligned to the SPIDER-Seq anatomical frame through an exploratory two-dimensional similarity transformation based on WholeBrain atlas geometry and shared regional boundaries (*47*). The alignment used the MOs–ACAd, ACAd–PL, PL–ILA and ILA–DP interfaces and was fixed before prediction. A boundary sensitivity analysis excluded 135 cells near the identified alignment discrepancy.

To compare regional projection patterns, predicted-positive cells were aggregated within the five common subregions. For each target, the contribution of a subregion was defined as its proportion of all predicted-positive cells across these regions. Corresponding proportions were calculated from measured SPIDER-Seq projections. Pearson correlation and target-wise mean absolute error quantified regional agreement across 15 targets, with the coordinates-only model providing a spatial baseline.

#### Supplementary Methods 11

### Multi-target projection and model interpretation analyses

All analyses used out-of-fold predictions from the five-fold section-held-out PFC benchmark, averaged across three random seeds. For each of the 105 target pairs, dual-projecting neurons were defined by positive labels for both targets and ranked by the product of their predicted probabilities. Pairwise co-projection was characterized using Jaccard overlap and observed-to-expected enrichment. Multi-target projectors were defined as neurons positive for at least $k$ targets ($k$ = 1–6), with prediction scores obtained by summing target probabilities. Within-subregion analyses distinguished dual-projecting neurons from anchor-only neurons using the predicted probability of the additional target. Eligible sections contained at least ten neurons in each group, and performance differences were assessed using paired Wilcoxon tests across sections. Cross-attention and spatial gate weights were extracted from held-out neurons across all 15 fold–seed checkpoints and summarized by projection target, molecular feature, anatomical coordinate and cortical layer.

#### Supplementary Methods 12

### Reference transfer and auxiliary training

To extend prediction beyond the spatially measured targets, we integrated projection-labeled dissociated neurons with spatially resolved projection measurements. The analysis used 15,791 reference excitatory neurons from three mice and spatial cells represented by 32 shared genes. Gene expression was converted to binary detection features across both datasets, while unassayed projection targets were distinguished from measured negative labels.

We evaluated target expansion by separately withholding BLA-I and ACB-I projection labels from spatial training. A reference-only neural model learned an RNA-based target predictor from dissociated neurons, comprising a molecular tokenizer, learned target query, cross-attention and prediction head. The Joint CoProjNet model additionally incorporated supervision from the remaining 14 spatially measured targets through a shared molecular encoder and attention block (*48*). Its spatial auxiliary branch used anatomical coordinates and training-derived co-projection relationships, while the target-prediction path depended on RNA alone. Reference supervision employed asymmetric loss, whereas spatial auxiliary supervision combined asymmetric loss with a cell-wise ranking objective. Both objectives contributed equally to the joint training loss.

Reference-only neural and Joint CoProjNet used matched initialization and training settings, with Adam optimization for 50 source epochs and three random seeds. Joint models were trained separately for each spatial fold, excluding the withheld target from auxiliary supervision and graph construction. Predictions were evaluated against the hidden spatial labels using AUROC, average precision and candidate recovery. At an identical screening budget of 100 candidates per section, three-seed ensemble predictions were compared with the reference-only neural model. Additional analyses examined candidate selection within anatomically matched local regions and sensitivity to screening budgets.

Reference-only XGBoost used the same 32 binary RNA features and the SPIDER-Seq benchmark parameters. For each target, reference setting and seed (42 – 44), boosting rounds were selected by AP on an animal-by-label-stratified 20% reference validation split, followed by refitting on all available reference cells. Frozen spatial predictions were averaged across seeds before Top-100 screening.

### Supplementary Methods 13

#### ENTl-I consensus and regional allocation

We applied the reference-guided framework to the ipsilateral lateral entorhinal area (ENTl-I), which was measured in dissociated reference neurons but absent from the spatial projection panel. Joint CoProjNet, reference-only neural and reference-only XGBoost were fitted using pooled Adult2 + Adult3, Adult2-only and Adult3-only references, with all 15 measured spatial targets supplying auxiliary supervision for Joint CoProjNet. For each reference setting, three-seed ensemble predictions were used to select the 100 highest-scoring candidate neurons per section.

Candidate robustness was assessed through agreement across reference sources and training seeds. Strict-consensus candidates were required to appear in the ensemble Top-100 lists of all three reference settings, receive support from at least two pooled-reference seeds and both single-reference models for at least two matching seeds, and have informative score rankings. Prediction concordance was further examined using rank correlations and candidate-set overlap.

To identify priority anatomical sources, candidates were assigned to PFC subregions and compared with the underlying regional cell distribution. Relative candidate concentration was defined as the regional fraction of selected candidates divided by the regional fraction of eligible cells. Priority regions required consistent enrichment across reference settings and seeds, together with strict-consensus candidates spanning at least three sections. A complementary section-adjusted expectation accounted for differences in regional cell abundance and candidate budgets across sections. These analyses quantified the spatial localization and reproducibility of ENTl-I candidate populations.

#### Supplementary Methods 14

### Independent anatomical assessment

Independent anatomical resources were used to assess connectivity between prioritized PFC source regions and ENTl. Single-neuron reconstruction evidence was obtained from the ION mouse PFC projectome of Gao et al. and the corresponding compiled axonal projection matrix of Liu et al. (*3*, *17*). Neurons were matched to verified soma identities, anatomical regions and hemispheres. Regional projection evidence was assessed from reconstructed axonal arborization, while individual trajectories were examined using registered SWC morphologies. Reconstruction quality control verified structural integrity, soma localization and correspondence with the Allen CCF2017 atlas (*16*). Axonal endpoints were assigned to anatomical regions according to their registered positions and laterality, with at least two ipsilateral ENTl endpoints defining the primary endpoint criterion. Atlas-boundary sensitivity was assessed separately.

Regional connectivity was additionally examined using the Allen Mouse Brain Connectivity Atlas (*2*, *18*). Experiments were classified by injection-site specificity and hemisphere, with ILA-restricted injections requiring at least 80% of injection signal within ILA, an ILA injection center and unambiguous unilateral localization. Projection density and volume were evaluated from non-injection regional measurements, with ipsilateral ENTl assigned relative to the verified injection hemisphere. Experiment 294399325 provided the representative ILA-to-ENTl tracing example.

Finally, published anterograde and retrograde tracing data from Zingg et al. were examined for directional connectivity between ILA and ENTl (*19*). Evidence from reconstructed neurons, Allen tracing and published connectivity measurements was integrated at the anatomical source-region level to assess the plausibility of the prioritized projection sources.

#### Supplementary Methods 15

### Cross-animal evaluation on central amygdala EASI-FISH data

We analyzed 29,509 neurons from two mice in the central amygdala (CeA) EASI-FISH dataset of Wang et al. (*25*), comprising 29 genes, three-dimensional coordinates and retrograde projection labels for five targets. Coordinates were standardized within each animal and tissue block, with block identity retained as a categorical feature. CoProjNet, its gene-only variant, a parameter-matched MLP and the SPIDER-Seq baseline were evaluated using bidirectional animal holdout with three random seeds per direction. Performance was assessed using AUROC, AUPRC and agreement between observed and predicted projection prevalence across 22 molecular clusters.

**Supplementary Notes 1 – 4**
**Supplementary Note 1**

#### Regional mapping and local discrimination

Regional mapping and local discrimination describe complementary aspects of projection prediction. Regional prevalence is the fraction of evaluable cells with a detected projection, whereas source share describes the distribution of positive cells across regions. A large region can therefore contribute substantially to a target's source population without having the highest within-region prevalence.

Local discrimination concerns ranking individual neurons within comparable anatomical contexts. In the CP-C analysis, the coordinates-only model more closely reproduced section ordering by observed prevalence. CoProjNet better distinguished detected and non-detected cells within matched section – subregion – hemisphere strata. These results link broad population organization with local candidate selection.

The MERFISH comparison assesses correspondence between predicted external source shares and measured SPIDER-Seq shares in a matched section pair. Together with within-stratum evaluation, it supports interpreting regional allocation and cellular ranking as complementary readouts. Input adaptation, exploratory coordinate mapping and evaluation definitions are provided in Supplementary Methods 8-10.

#### Supplementary Note 2

### Interpretation and reproducibility of cross-attention and spatial gating

We examined cross-attention and expression-guided spatial gate weights to characterize how CoProjNet uses molecular and anatomical information for target-specific predictions. All weights were extracted from held-out PFC sections using the corresponding training-fold checkpoints, covering 124,829 neurons and 15 independently trained models (five folds × three seeds).

Target-selective attention profiles were summarized across 32 gene tokens and three coordinate tokens. Correlations between the resulting 15-target × 35-token profiles showed moderate reproducibility across seeds within the same fold (mean Pearson $r = 0.591$) and across different folds ($r = 0.524$; Supplementary Fig. 19a). Complete attention profiles are provided in Supplementary Fig. 18c and Supplementary Table 20.

We further compared molecular expression differences and attention shifts between BLA-I+ACB-I dual projectors and ACB-I-only neurons in ILA. Across all 35 tokens, 24 showed concordant directions, with a positive association between biological effect sizes and attention shifts (Spearman $\rho = 0.41$, $P = 0.015$). Other features, including Cdh13, showed divergent patterns, consistent with attention reflecting information distributed across correlated molecular and spatial inputs (Supplementary Fig. 19b).

Spatial gate weights varied across cortical layers and projection-target counts, consistent with the anatomical organization observed in the PFC (Fig. 5e; Supplementary Fig. 18d). These analyses characterize reproducible, target-associated patterns of feature weighting. Attention and gating are interpreted as model-level associations rather than direct evidence of causal molecular regulation (*49*, *50*).

#### Supplementary Note 3

### Candidate consensus and anatomical support

Candidate screening, cross-reference consensus and anatomical assessment address distinct questions in projection-target expansion. Withheld BLA-I and ACB-I experiments evaluate detected-hit recovery under a fixed screening budget. ENTl-I consensus describes support across reference configurations and training seeds for a target unassayed in spatial tissue.

The pooled and single-reference configurations reuse Adult2 and Adult3, assessing the sensitivity of candidate selection to reference supervision. Reference-only neural retained a larger strict-consensus fraction than Joint CoProjNet for ENTl-I. This finding and Joint's screening gains concern different targets and evaluation criteria. Regional allocation identifies sources with recurrent candidate support relative to the underlying cell distribution, including ILA (Supplementary Methods 12 and 13).

Independent reconstructions and tracing assess the connection suggested by regional prioritization. Arbor measurements document reconstructed axonal presence in ENTl, audited morphologies locate axonal endpoints, and tracer studies provide directional evidence. These measurements converge on ILA-to-ENTl connectivity across distinct datasets, providing source-region anatomical support for follow-up tracing of spatially nominated candidates (Supplementary Methods 14).

**Supplementary Note 4**

### Cross-animal evaluation on three-dimensional CeA EASI-FISH data

To evaluate CoProjNet beyond the primary PFC dataset, we used the three-dimensional EASI-FISH resource of Wang et al. (*25*), which combines molecular profiling with retrograde labeling of five projection targets in the central amygdala. Our analysis included 29,509 neurons from two mice, with 29 measured genes and three anterior–posterior tissue blocks per animal. The blocks were not registered to a common anatomical atlas.

We compared CoProjNet with gene-only, matched MLP and SPIDER-Seq models under bidirectional animal-held-out evaluation. CoProjNet achieved a pooled macro-AUROC of 72.68%, compared with 66.83% for SPIDER-Seq, with improvements across all five targets. Predicted projection prevalence also agreed with measured prevalence across 22 molecular clusters, including vlPAG ($r = 0.81$) and PBN ($r = 0.75$; Supplementary Fig. 30; Supplementary Table 29 and Supplementary Table 30).

The relative advantage differed across targets and metrics. Spatial conditioning improved BNST prediction in all three held-out tissue blocks, whereas the matched MLP and gene-only models achieved higher pooled macro-AUPRC (5.83% and 5.60%, respectively) than the full CoProjNet model (4.83%). Projection co-labeling was also substantially less frequent in the CeA measurements than in the PFC dataset (0.9% versus 43.1% of neurons with at least two detected targets). Because the two datasets differ in brain region, target panel and experimental measurement, this contrast should not be interpreted solely as a biological difference in collateralization. Together, these results demonstrate cross-animal predictive utility while illustrating how the contribution of spatial and shared target information varies across measurement settings.
